# Non-muscle Myosin IIC and α-Actinin 4 Orchestrate Mechano-Adaptability in Pancreatic Cancer

**DOI:** 10.64898/2026.12.11.773348

**Authors:** Eleana Parajón, Nhi Le, SeoHee Mun, Barbara Talavera-Figueroa, David Dolgitzer, Tracy Anh-Thu Nguyen, Angel Santillan, Aiden Houser, Pablo A. Iglesias, Douglas N. Robinson

## Abstract

Pancreatic ductal adenocarcinoma is an aggressive cancer characterized by poor patient outcome. Cancer cells are highly adaptive, adjusting to their ever-changing environment, including nutrient and oxygen availability, local matrix stiffness, and neighboring cell interactions. We previously identified a program of mechanoresponsive proteins, which compose a mechano-adaptability program that allows cells to adapt to many of these parameters. This mechanoresponsive machinery encompasses specific paralogs of nonmuscle myosin II and alpha-actinin. However, it remains unclear how the mechanoresponsive machinery drives PDAC progression. Here, we utilized single cell and reconstituted tissue models and found that altered expression of non-muscle myosin IIC (NMIIC) and alpha-actinin 4 (ACTN4) led to significant changes in cell mechanics, morphology, behavior, and partial EMT pathways of healthy pancreatic epithelia-derived and cancer-derived cells. NMIIC and ACTN4 serve as antagonistic regulators of the mechano-adaptability program, where each protein tunes cytoskeletal organization to bias cells toward structural stabilization or migratory plasticity.

## Introduction

Pancreatic ductal adenocarcinoma (PDAC) is an aggressive lethal cancer where it is clinically evident post metastatic spread. PDAC comprises more than 90% of cancers that develop in the exocrine tissue of the pancreas (*1*). Despite scientific progress in PDAC tumor biology and the development of novel therapeutic strategies, it has an average 5-year survival rate still of just 13.7% (*2*). Cancer cells are highly adaptive and must continuously adjust to their changing environment, making cancer ultimately a disease of altered mechanics. Every step — from proliferation and growth of the original tumor to dissemination and intravasation for new metastatic niches — depends on evolving internal mechanical machinery to adapt to mechanically distinct microenvironments. This adaptation requires the mechanobiome, which includes the collection of proteins that are uniquely poised to respond to mechanical stresses as well as other proteins that help set the mechanical and force-producing activities of the cell. The mechanoresponsive proteins, defined as those that accumulate in response to applied mechanical stresses, include the force-generating motor protein nonmuscle myosin II (NMII) and specific paralogs of the actin-crosslinking proteins alpha-actinin (ACTN) and filamin (*3, 4*). Collectively, the mechanobiome offers enormous opportunity for cancer intervention. Strategically targeting this machinery may allow for the inhibition of a wider range of cancer types at their most lethal impact point — formation of metastases — while minimizing toxicity effects for patients.

NMII is a member of the myosin superfamily and a major active force generator on the actin cytoskeleton. Myosin II’s functional unit is the bipolar thick filament. Myosin II head domains use ATP hydrolysis to induce conformational changes that are propagated through the lever arm, allowing the motor to pull on and generate force on the actin filament (*5–7*). Mammals have three nonmuscle myosin II variants: NMIIA, NMIIB, and NMIIC, with unique mechanochemistry and cellular distributions (*8, 9*). Each isoform has distinct roles in motility, adhesion, and other mechanically driven processes. In cancer, NMIIs play essential roles in tumor initiation, tumor formation and growth, and metastasis (*10*). The list of cancers with altered myosin II expression and/or regulation is extensive and includes breast, lung, prostate, bladder, pancreatic, melanoma, colorectal, ovarian, and squamous cell carcinomas (*11*). NMII proteins are part of the core mechanical machinery that control cell shape and motility through properties such as cell contractility, mechanoresponsiveness (*4, 12*), adhesion, viscoelasticity, cortical tension, and membrane-cortex anchoring. Structural changes due to NMII in the cell cytoskeleton, membrane, and cytoplasm alter cell deformability, which in turn alters cell function and capabilities (*e.g.,* proliferation, gene expression, motility, and adhesion) (*13–16*). These mechanical alterations are vital to cancer transformation and progression (*10, 17*).

Alpha-actinins are a family of cross-linking proteins that include four variants, and the nonmuscle isoforms are encoded by ACTN1 and 4. The nonmuscle isoforms help organize actin filaments into the networks that contribute to nonmuscle cell structure, migration, and adhesion. ACTN4 has been linked to metastasis in cancer through alterations in cellular features and cellular behavior (*11*).

We found that upregulation of mechanoresponsive proteins is associated with pancreatic cancer progression and metastasis. Specifically, the highly mechanoresponsive paralogs of myosin IIs (NMIIA and IIC), alpha-actinins (ACTN4), and filamins (FLNB) are frequently upregulated in cancer (*11, 12*). Collectively, these observations suggest that a program of mechanoresponsive proteins correlates with, and might drive, tumor progression (*12*). These cell mechanical proteins also play important roles in tumor formation and progression with changes in expression levels or mutational state correlating with disease prognosis (*e.g*., (*11, 18–20*)). In this study, we set out to determine how NMIIC and ACTN4 impact cell mechanics, behavior, and programming across a panel of immortalized cells derived from healthy pancreatic ductal epithelial cells, primary tumor, and metastatic cancer.

## Results

### NMIIC and ACTN4 differentially regulate growth and mechanical properties in pancreatic epithelial-derived cells

To investigate how mechanoresponsive cytoskeletal proteins influence pancreatic epithelial-derived cells, we utilized Human Pancreatic Ductal Epithelial cells (HPDE). ACTN4 or NMIIC (NMIIC heavy chain is encoded by *MYH14* and ACTN4 is encoded by *ACTN4*) was overexpressed in HPDE cells to determine whether altering individual components of the mechanobiome is sufficient to reprogram cell behavior (**Fig. 1A-C**). NMII paralogs and Filamins were not altered when ACTN4 or NMIIC was overexpressed **(Fig. S1A-E)**. Morphological analysis revealed that NMIIC-overexpressing cells adopted a more elongated and less rounded shape (**Fig. 1D, E**), suggesting that the cells might have reduced plasticity. Overexpression of NMIIC in HPDE cells reduced HPDE proliferation compared to GFP controls (**Fig. S1F**), suggesting that elevated actomyosin contractility may constrain cell growth.

**Figure 1.**
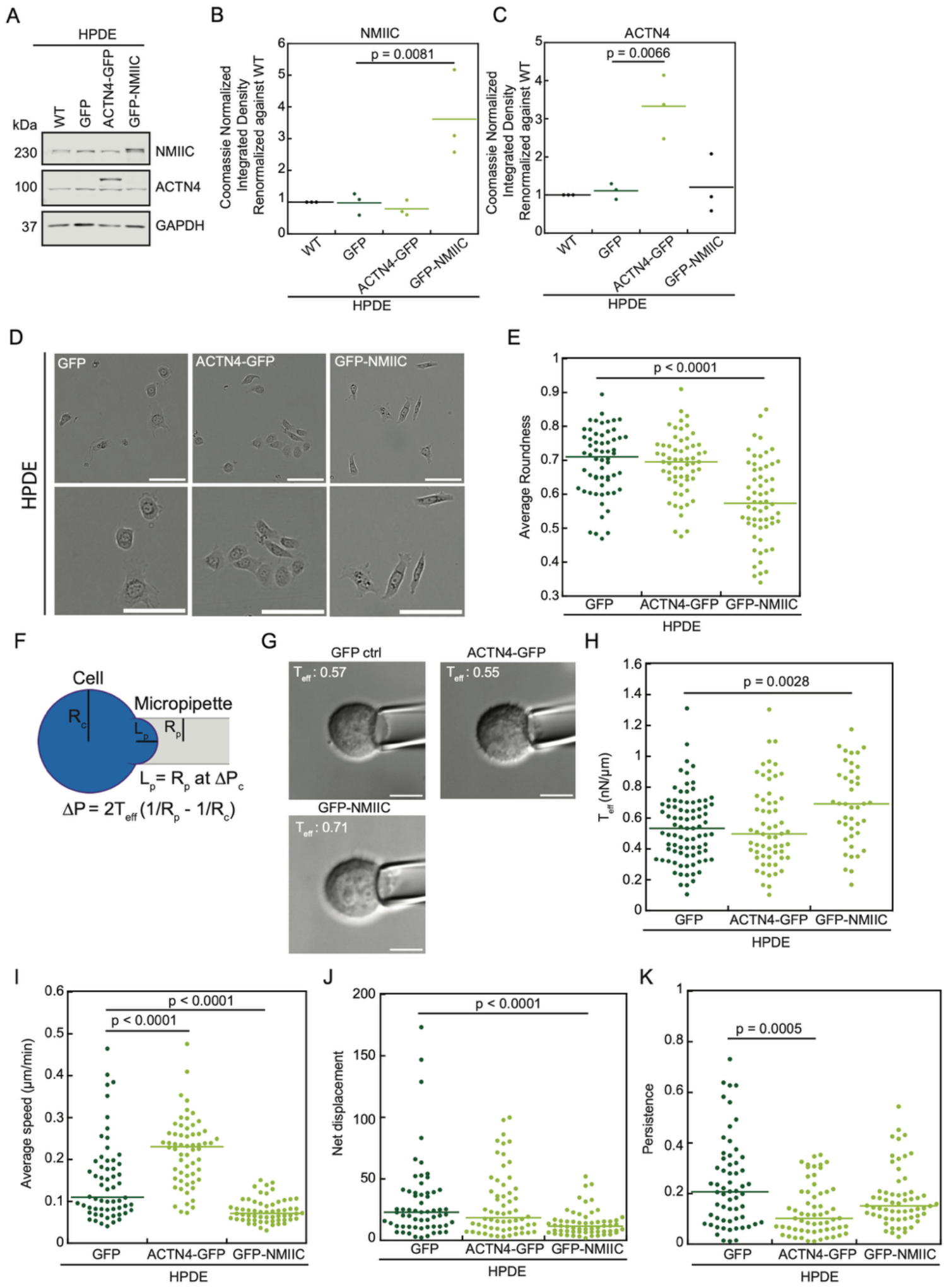
Engineered human pancreatic epithelial cells have effects on morphology, cortical tension, and cell behavior. **(A-C)** ACTN4 and NMIIC overexpression generated in HPDE cells and verified by western blot probing for ACTN4, NMIIC, and GAPDH as a loading control. **(D)** Representative images of HPDE morphology show that cells with NMIIC overexpression are less round. Scale bar, 100 µm. **(E)** Quantification of average roundness of HPDE cells. **(F)** The schematic shows the manipulation of cells by MPA for cortical tension. For cortical tension measurements, the pressure is increased until the length (L_p_) of the region of the cell pulled into the micropipette equals the radius of the pipette (R_p_). At this equilibrium pressure (ΔP_c_), the radius of the cell is quantified, and the effective cortical tension T_eff_ is calculated from the equation shown in the panel. **(G)** Representative images of HPDE cells and their effective cortical tension. Scale bar, 10 µm. **(H)** Quantification of HPDE cells. NMIIC overexpression increased cortical tension in HPDE cells as compared to GFP control. **(I)** Quantification of average speed in HPDE cells. ACTN4 overexpression increased the average speed. **(J)** Quantification of net displacement in HPDE cells. NMIIC overexpression reduced net displacement. **(K)** Quantification of persistence in HPDE cells. ACTN4 overexpression decreased persistence. (**B,C**) n=3; p-values were calculated using ANOVA Fishers LSD. (**E, H-K**) Each dot represents one cell; p-values were calculated using the Kruskal–Wallis test followed by a Mann–Whitney–Wilcoxon test.

To determine whether these phenotypic changes were accompanied by altered cell mechanics, we measured cortical tension using micropipette aspiration (MPA), a technique that applies a defined aspiration pressure to cells to quantify cellular deformability (**Fig. 1F**). NMIIC-overexpressing cells exhibited increased effective cortical tension relative to GFP control in HPDE cells (**Fig. 1G-H**), indicating enhanced cortical tension, suggesting that NMIIC behaves as expected where with more myosin II, cells acquire higher contractility and a stiffer cortex, reinforcing a mechanically constrained state. Overexpression of ACTN4, however, did not alter the cortical tension of the cells.

### ACTN4 promotes migration while NMIIC suppresses motility

Because metastatic dissemination requires dynamic regulation of adhesion and contractility, we next evaluated single cell migration. ACTN4 overexpression in HPDE cells significantly increased both speed (**Fig. 1I**) and migration distance (**Fig. S1G**), indicating that increased ACTN4 activity promotes a more dynamic and motile phenotype. This result is consistent with ACTN4 facilitating rapid cytoskeletal remodeling and the formation of transient adhesions that enable efficient forward movement. However, the observed reduction in migratory persistence (**Fig. 1K**) indicates that although ACTN4-driven cells move faster, their trajectories are less directionally stable, a feature often associated with exploratory or invasive migration modes. In contrast, NMIIC overexpression in HPDE cells reduced speed (**Fig. 1I**) and migration distance (**Fig. S1G**) compared to GFP-expressing cells, implying that elevated NMIIC activity imposes mechanical constraints that limit cellular translocation. The decrease in net displacement (**Fig. 1J**) further suggests that excessive acto-myosin tension may anchor cells more strongly to the substrate or bias them toward localized contraction rather than productive movement. Together, these results highlight that ACTN4 and NMIIC exert opposing effects on motility: ACTN4 promotes a rapid, less persistent migratory program, whereas NMIIC enhances contractile restraint, reducing effective displacement. This balance between protrusive actin dynamics and myosin-mediated tension likely represents a critical regulatory axis controlling epithelial cell plasticity during early metastatic dissemination.

Building on these observations of single-cell motility, we next sought to determine how ACTN4 and NMIIC influence collective cell migration through scratch wound assays, where cell-cell interactions and coordinated movement play a critical role. When ACTN4 is overexpressed in HPDE cells, percent of gap closure is increased, while NMIIC overexpression is comparable with GFP control (**Fig. 2A-B**). This suggests that ACTN4 enhances collective migration in HPDE cells.

**Figure 2.**
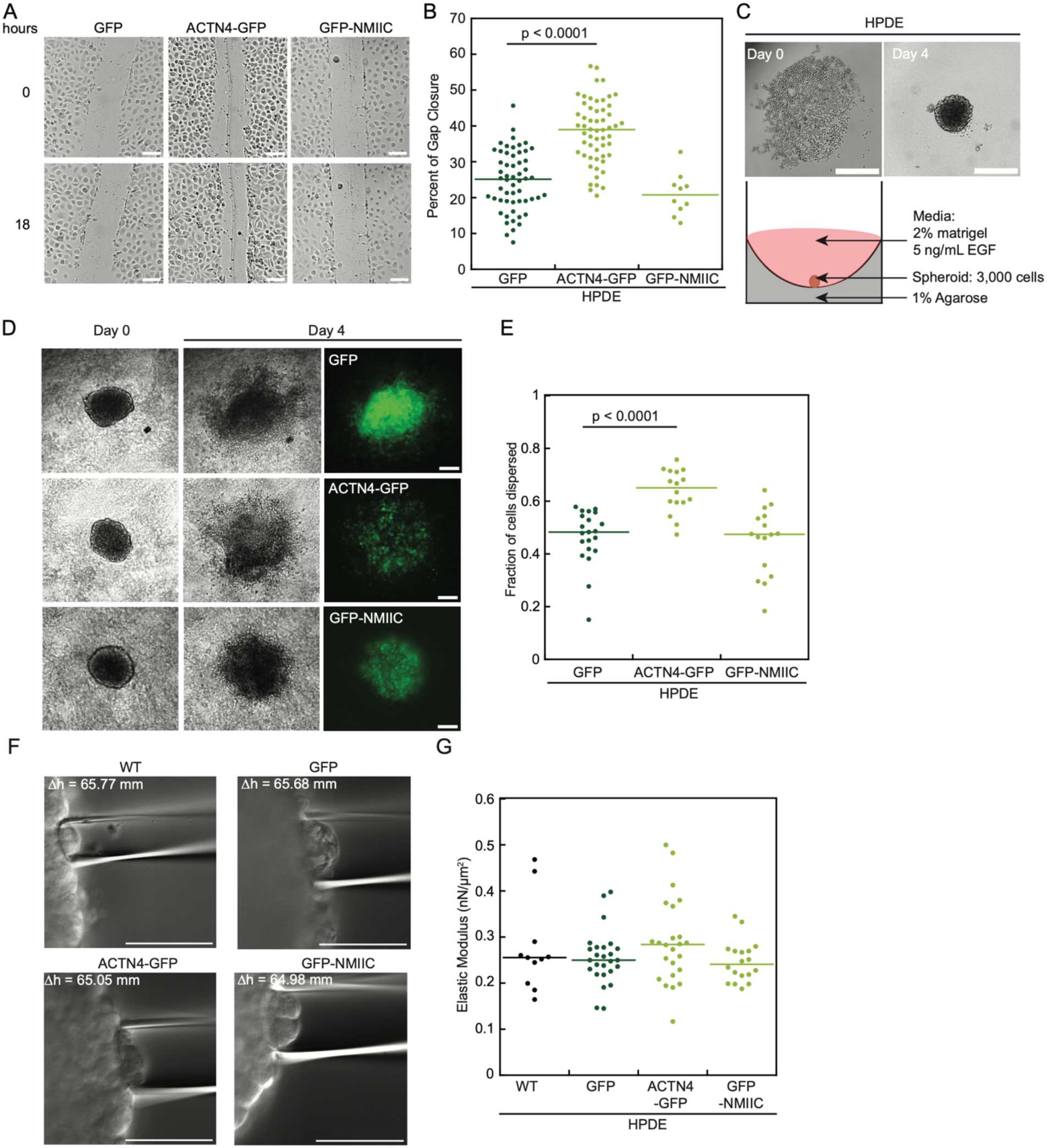
Characterization of HPDE collective migration, spheroid invasion, and mechanical properties. **(A, B)** Scratch wound assay to study collective migration in HPDE cells. The plates were scratched to induce a wound and wound closure was recorded over a period of 18 hours. **(A)** Representative images of ACTN4 and NMIIC overexpression in HPDE cells. Scale bar, 100 µm. **(B)** Quantification of percent gap closure. ACTN4 overexpression cells had increased gap closure compared to GFP control. Each dot represents one well. **(C)** For spheroid formation, 3,000 cells were seeded on Day 0 on a 1% agarose underlay to induce spheroid formation by Day 4. Schematic representation of 1% agarose underlays to induce spheroid formation in a well. Scale bar, 500 µm. **(D)** Representative images of the collagen invasion assay with ACTN4 and NMIIC overexpression in HPDE cells. Spheroids embedded in collagen at Day 0 and Day 4. Scale bar, 200 µm. **(E)** Quantification of the collagen invasion assay in HPDE cells. ACTN4 overexpression has an increase in fraction of cells dispersed. Each dot represents one spheroid. **(F)** Representative images of MPA to measure elastic modulus in ACTN4 and NMIIC overexpressing HPDE spheroids**. (G)** Quantification of elastic modulus in HPDE cells. Overall, no significant differences were observed in the elastic moduli of spheroids generated from ACTN4 and NMIIC overexpressing HPDE cells. Scale bar, 100 µm. Each spheroid was pulled on 3 times. P-values were calculated using the Kruskal–Wallis test followed by a Mann–Whitney–Wilcoxon test.

### ACTN4 enhances invasion in three-dimensional spheroid models without altering bulk tissue stiffness

To model tumor-like architecture, multicellular spheroids were generated by culturing cells on agarose underlays, forming compact aggregates by Day 4 (**Fig. 2C**). To evaluate invasive behavior in a physiologically relevant three-dimensional environment, we utilized collagen gel assays, which recapitulate key features of the extracellular matrix encountered during tumor dissemination (*12, 21*). Spheroids were embedded within a collagen matrix to allow cells to invade radially into the surrounding network. Under these conditions, ACTN4-overexpressing HPDE spheroids exhibits enhanced invasion, characterized by increased outward cell migration and matrix penetration compared to control spheroids (**Fig. 2D-E**). In contrast, NMIIC-overexpressing HPDE spheroids did not have altered outward cell migration and matrix penetration when compared to controls (**Fig. 2D-E**). These results suggest that ACTN4 is a key facilitator of cell invasion, whereas NMIIC acts as a fine tuner, whose effects on invasion can vary depending on cellular context and expression level.

We next examined whether cytoskeletal alterations influenced tissue-scale mechanics. Using MPA adapted for spheroids, we measured the elastic modulus of intact aggregates. Despite changes observed at the single-cell level, HPDE spheroids and their ACTN4 or NMIIC strains showed no significant differences in overall stiffness (**Fig. 2F-G**), indicating that multicellular mechanical properties are not solely determined by individual cell mechanics.

### ACTN4 and NMIIC overexpression partially alter EMT pathway

To initially characterize molecular changes associated with ACTN4 and NMIIC overexpression in HPDE cells, we examined the protein expression of several candidates involved in cellular mechanics, cytoskeletal organization, cell adhesion, and extracellular matrix remodeling. Western blot analysis revealed no detectable differences in the expression of MYPT1, Fibulin-2, FKBP10, β-catenin, Cytokeratin 8, pan-keratin or TMEM40 across the HPDE cell lines (**Fig. S1 H-O**). These findings indicate that ACTN4- and NMIIC-associated phenotypic differences observed in these cells are not accompanied by detectable changes in the abundance of these selected proteins.

Although the initial proteins characterized revealed no detectable changes in epithelial identity and cell adhesion, this did not exclude the possibility of broader changes in epithelial cell state. We therefore assessed whether these mechanical changes and cell behaviors correlate with pathways linked to epithelial-to-mesenchymal transition (EMT). immunoblotting was performed for key EMT markers in HPDE cells (**Fig. 3A-G**). NMIIC-overexpressing HPDE cells showed a trend of increased ZO-1 (**Fig. 3B**), increased Occludin (**Fig. 3D**), and a trend of decreased vimentin expression (**Fig. 3E**), consistent with a partial reduction of mesenchymal signaling and reinforcement of epithelial characteristics. On the other hand, ACTN4-overexpressing HPDE cells showed a trend of a decrease in KRT18 (**Fig. 3F**) and an increase in Slug (**Fig. 3G**). These findings suggest that cells may occupy an intermediate hybrid state along the epithelial-to-mesenchymal transition spectrum, retaining characteristics of both epithelial and mesenchymal phenotypes rather than undergoing a complete transition from one state to the other.

**Figure 3.**
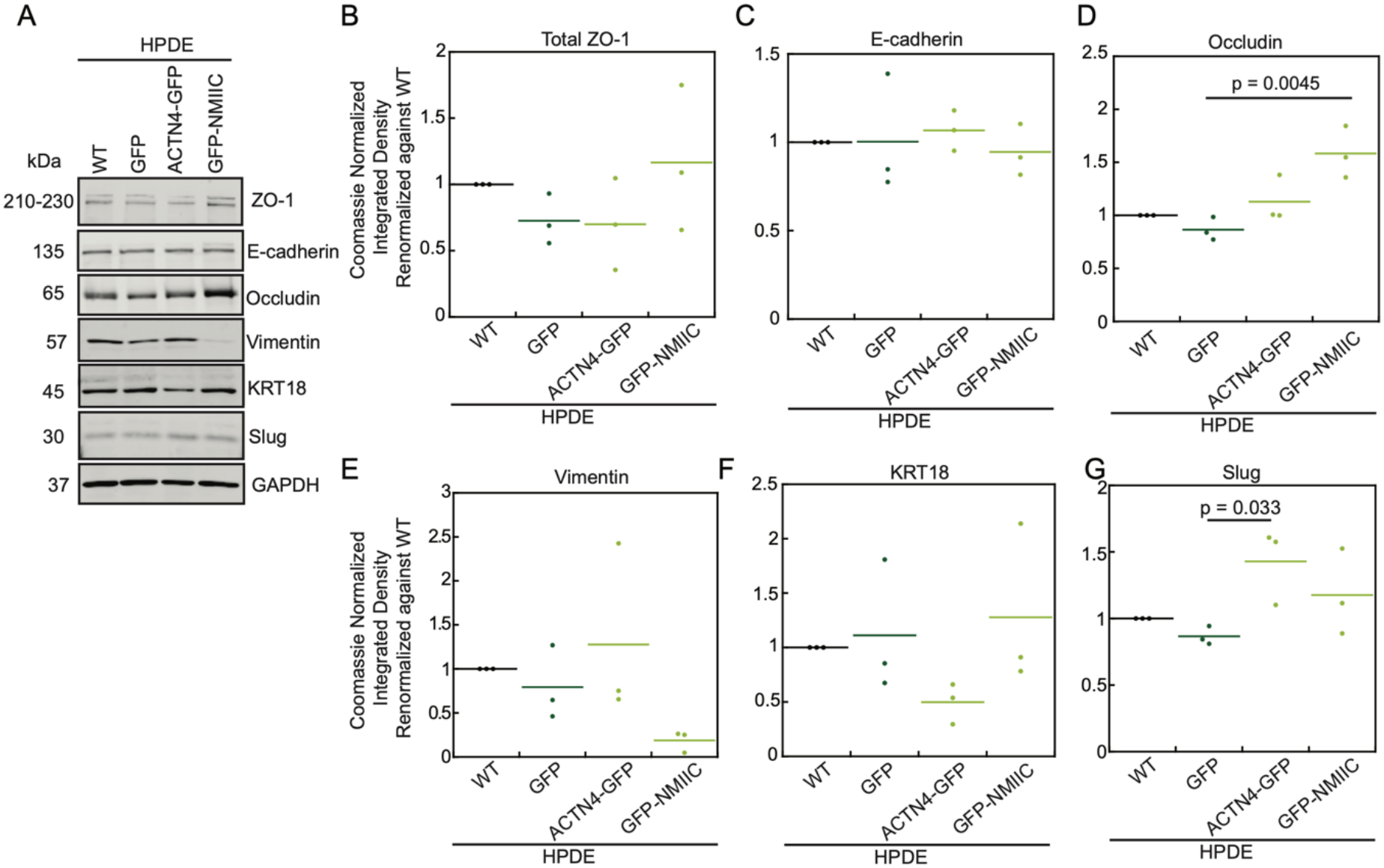
Characterization of partial EMT in ACTN4 and NMIIC overexpressing HPDE cells. **(A)** Representative western blot images showing the expression levels of ZO-1, E-cadherin, Occludin, Vimentin, KRT18, Slug, and GAPDH as loading control. (B) Total ZO-1 showed a trend toward increased expression in GFP-NMIIC overexpressing cells. (C) E-cadherin was not changed in the cells. (D) Occludin increased in GFP-NMIIC overexpressing cells. (E) Vimentin showed a trend toward decreased expression in GFP-NMIIC overexpressing cells. (F) KRT18 showed a trend toward decreased expression in ACTN4-GFP overexpressing cells. (G) Slug increased in ACTN4-GFP overexpressing cells. n=3; p-values were calculated using ANOVA Fishers LSD.

### From normal to malignant cell states

Having characterized these effects in normal human pancreatic epithelial-derived cells, we next investigated whether these findings extend to cancer cells, including human pancreatic primary tumor-derived cells (Panc10.05), and human pancreatic metastasis-derived cells (AsPC-1). Western blot analysis revealed that total Notch3 expression (**Fig. 4A-B**), FKPB10, and TMEM40 (**Fig. S2A-C**) progressively decrease across HPDE, Panc10.05, and AsPC-1 with the lowest expression observed in AsPC-1 cells (**Fig. 4A-B, Fig. S2A-C**), suggesting alterations in Notch signaling that may be associated with changes in cancer cell states and epithelial identity and invasive behavior. Further, Panc10.05 cells do not detectably express vimentin, while AsPC-1 cells highly express vimentin (**Fig. 4A, C**), suggesting a cell-state-specific regulation of vimentin. Coomassie staining revealed a thick band in Panc10.05 cells around 50-75 kDa (**Fig. S2A**), we sent this band for mass spectrometry and found that the most abundant band was keratin 1 (**Table. S6**).

**Figure 4.**
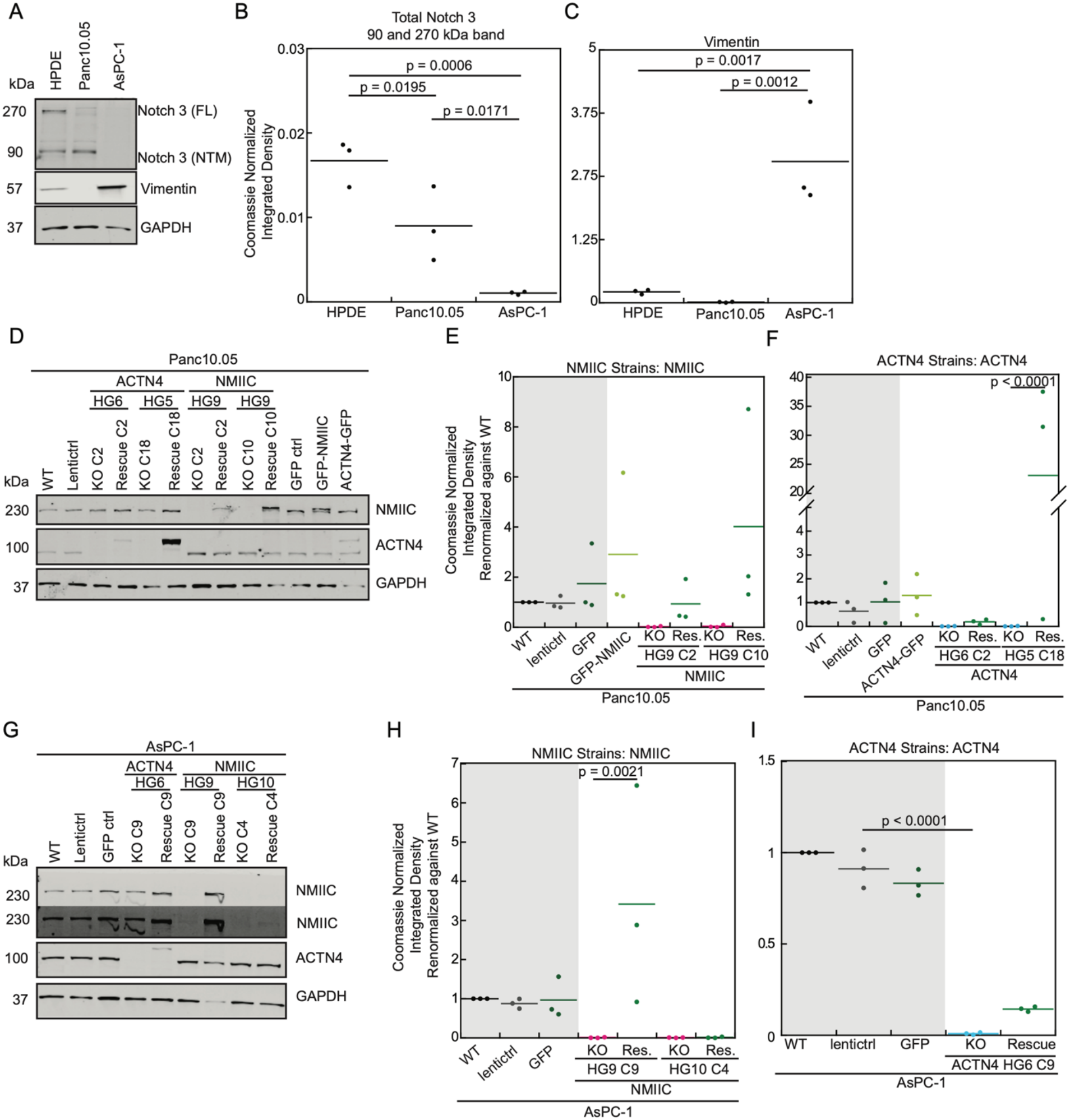
Characterization of primary tumor-derived and metastatic-derived pancreatic cancer cells. **(A)** Representative images of western blot probing for Notch 3, Vimentin, and GAPDH as a loading control in HPDE, Panc10.05, and AsPC-1 cells. **(B)** Total Notch 3 progressively decreases across HPDE, Panc10.05, and AsPC-1 with the lowest expression observed in AsPC-1 cells. **(C)** Vimentin increases in AsPC-1 cells, while Panc10.05 cells have minimal amounts. **(D-I)** NMIIC and ACTN4 knockout, overexpression, and rescue lines were generated in HPDE, Panc10.05, and AsPC-1 cells and verified by western blot probing for NMIIC, ACTN4, and GAPDH as a loading control. The gray area represents the same experimental controls. n=3, p-values were calculated using ANOVA Fishers LSD.

To determine whether the mechanoresponsive proteins remain functionally relevant in a cancer cell state, NMIIC or ACTN4 were knocked out in Panc10.05 (**Fig. 4D-F, Fig. S2D-E**) and AsPC-1 (**Fig. 4D-I, Fig. S2D-E)** cells using transient CRISPR-Cas9 or overexpressed using lentivirus (**Fig. 4G-I, Fig. S3A-B**). NMIIA (**Fig. S2F-H**) and Filamin A (**Fig. S2F, K, L**) were not significantly altered when ACTN4 or NMIIC was overexpressed in Panc10.05 cells. FLNB increased when ACTN4 was rescued in clone 2, but FLNB had no change in the NMIIC strains (**Fig. S2F, M, N**). NMIIB (**Fig. S2F, I**) and vimentin (**Fig. S2F, O**) increased in Panc10.05 ACTN4 KO clone 18, and its rescue further increased NMIIB or vimentin expression. However, NMIIB (**Fig. S2F, J**) and vimentin (**Fig. S2F, P**) were not altered in the NMIIC-altered Panc10.05 strains. In AsPC-1 cells, NMIIB is not expressed (**Fig. S3C**), and NMIIA, FLNA, FLNB, and vimentin were not altered when ACTN4 or NMIIC was knocked out or rescued (**Fig. S3C-K**). These observations suggest that metastatic cells may acquire different molecular characteristics as they adapt and have distinct cellular states.

To further characterize the effects of ACTN4 and NMIIC KO in Panc10.05 and AsPC-1 cells, we examined changes in cell morphology and growth. In the Panc10.05 cell lines, ACTN4 rescue increased average roundness, while NMIIC had no effects in the Panc10.05 cell lines (**Fig. S4A-C**). Although, general morphology of Panc10.05 control lines represent cells in islands, when NMIIC is knocked out in clone 2, the island morphology changes, and the cells appear to not form as tight connections to the neighboring cells. Clone 10 also forms smaller islands (**Fig. S4A**), suggesting that NMIIC is required for cohesive cell clustering and tissue-like organization. Also, ACTN4 supports cytoskeletal organization that favors a more rounded morphology, while NMIIC’s effect on morphology is context-dependent and may be masked in this cell line. In Panc10.05, ACTN4 rescue and NMIIC overexpression increased cell growth rate, indicating that both cytoskeletal regulators help support growth in this cell context (**Fig. S4D-E**).

In the AsPC-1 cell lines, both ACTN4 and NMIIC knockouts had a decrease in average roundness (**Fig. S4F-H**). These observations suggest that ACTN4 and NMIIC might have an effect in maintaining cell shape stability in AsPC-1 cells. The ACTN4 knockout did not affect proliferation as compared to lenticontrol while NMIIC knockout in AsPC-1 cells affected growth with clonal variation (**Fig. S4I, J**). Clone 9 had an increase in growth as compared to lenticontrol and its respective rescue. On the other hand, clone 10 had no effect on growth (**Fig. S4 J**). Overall, ACTN4 and NMIIC have minimal effects on growth rates in HPDE, Panc10.05, and AsPC-1 cells. This suggests that NMIIC loss does not produce a consistent proliferative phenotype, reinforcing that its role is not prominent for growth control. ACTN4’s contribution to proliferation is conditional, likely buffered by cytoskeletal redundancy and cell state.

### Mechanical properties are consistent in pancreatic cancer-derived cells

We next examined whether the observed differences between normal and cancer cells were reflected in their mechanical properties when ACTN4 or NMIIC were knocked out in Panc10.05 and AsPC-1 cells. Rescue of ACTN4 expression in Panc10.05 knockout cells increased cortical tension (**Fig. 5A-B**). This result suggests that ACTN4 also contributes to the cell’s mechanical state. NMIIC knockout similarly elevated cortical tension (**Fig. 5A, C**) and NMIIC rescue or overexpression decreased cortical tension. Consistent with a role in compensatory cytoskeletal remodeling. This observation may seem at odds with our prior observation where knockdown of NMIIC made the cells softer (*12*). However, in cancer cells, the cytoskeleton is adaptive, and complete loss of NMIIC likely triggers mechanical compensation that overshoots baseline cortical tension.

**Figure 5.**
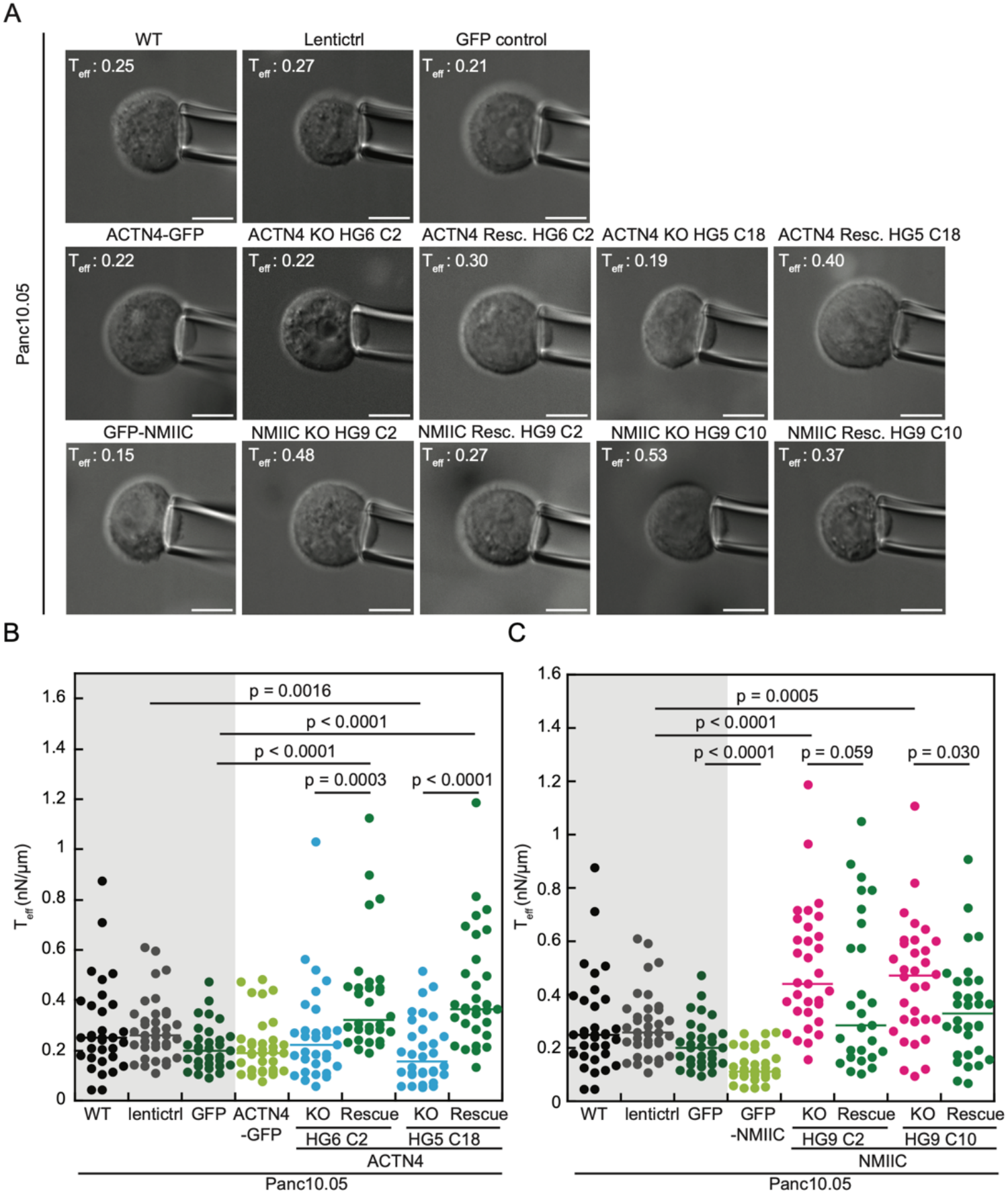
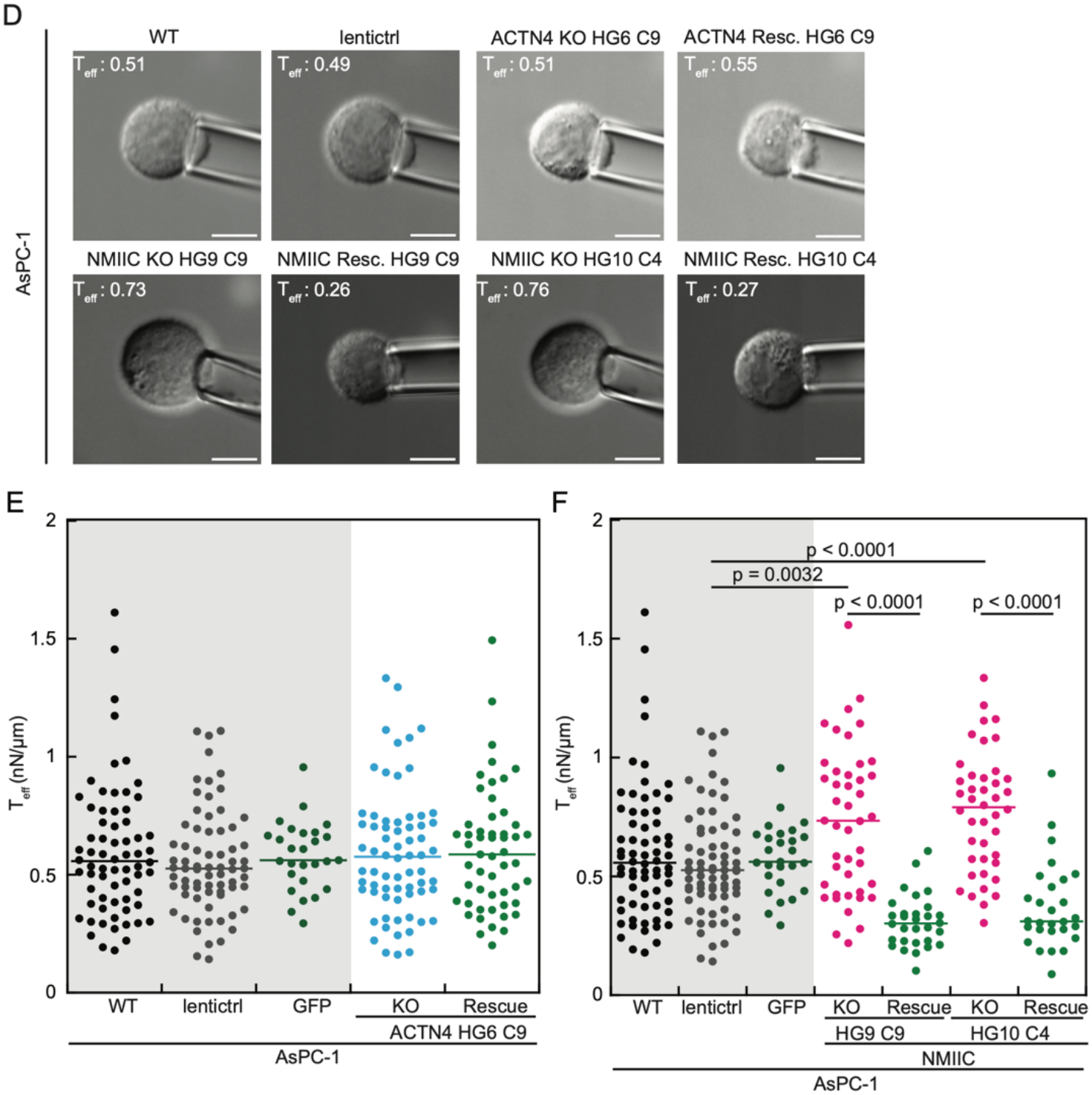
Mechanical properties are maintained across primary tumor and metastatic derived pancreatic cancer cells. Representative images of cortical tension measurements of ACTN4 and NMIIC strains in (**A**) Panc10.05 and (**D**) AsPC-1 cells. **(B)** Quantification of ACTN4 strains in Panc10.05 cells. ACTN4 rescue increases effective cortical tension in Panc10.05 cells. **(C)** Quantification of NMIIC strains in Panc10.05 cells. NMIIC knockout increases effective cortical tension, while rescue of NMIIC decreases effective cortical tension. **(E)** Quantification of ACTN4 strains in AsPC-1 cells. No drastic change in effective cortical tension in AsPC-1 cells. **(F)** Quantification of NMIIC strains in AsPC-1 cells. NMIIC knockout increases effective cortical tension, while NMIIC rescue decreases effective cortical tension. Each dot represents one cell. Scale bar, 10 µm. The gray area represents the same experimental controls. P-values were calculated using the Kruskal–Wallis test followed by a Mann–Whitney–Wilcoxon test.

In AsPC-1 metastatic cells, neither ACTN4 knockout nor rescue had any significant differences in effective cortical tension (**Fig. 5A, E**), suggesting that ACTN4 is not essential for cortical mechanics in these metastatic cells, likely due to redundancy with other actin crosslinkers and that ACTN4’s mechanical role is context-dependent in this setting. NMIIC knockout increased cortical tension as compared to lenticontrol, and NMIIC rescue in AsPC-1 cells made the cells even softer (**Fig. 5D, F**). This observation suggests that NMIIC provides a regulatory buffering role in this context, highlighting the idea that NMIIC can either promote or dampen cortical tension depending on network context.

### ACTN4 and NMIIC perturbations elicit context-dependent cellular responses in cancer-derived cells

Given the established relationship between cellular mechanical properties and migratory behavior, we next investigated whether alterations in cell mechanics were associated with changes in cancer-derived cell migration. Random migration was not assessed in Panc10.05 cells due to its clustered, island-like growth morphology (**Fig. S4A**). In contrast, in AsPC-1 cells, average speed (**Fig. S5A**) and total distance (**Fig. S5G**) of ACTN4 KO cells was increased compared to lenticontrol and its respective rescue without affecting net displacement (**Fig. S5C**), and ACTN4 KO cells had reduced persistence (**Fig. S5E**) compared to its respective rescue. Together, these findings suggest that ACTN4 normally contributes to the regulation of directional migration. Its loss may increase cell motility while impairing the ability of the AsPC-1 cells to maintain a consistent direction of movement. In other words, the cells are moving more but not necessarily moving more efficiently toward a destination. In NMIIC KO clone 9, average speed (**Fig. S5B**) and total distance (**Fig. S5 H**) was increased while in NMIIC KO clone 4, speed was not affected, but rescue of NMIIC KO clone 4 decreased total distance (**Fig. S5H**). Net displacement (**Fig. S5D**) was increased in both NMIIC KO clones and rescue of clone 4 decreased the net displacement. NMIIC KO clone 4 increased persistence (**Fig. S5F**) compared to lenticontrol. These results suggest that NMIIC KO affects migration differently depending on the individual clone, indicating clone-specific responses and functional heterogeneity. In AsPC-1 cells, the loss of NMIIC may reduce adhesion strength, and NMIIC may act as a brake on migration where its loss enhances motility. Overall, these findings support the concept that metastatic behavior depends on a finely tuned balance between cytoskeletal flexibility and contractile force generation.

Having characterized random single-cell migration in AsPC-1 cells, we next assessed collective migration in Panc10.05 cells using a scratch-wound assay. In Panc10.05 cells, when ACTN4 is overexpressed, the rate of closure increased, while in the ACTN4 knockout, the rate of closure decreased (**Fig. S6A-B**). This reinforces that ACTN4 positively regulates collective migration in Panc10.05 cells. When NMIIC is overexpressed, the rate of closure is decreased as compared to GFP control, and when NMIIC is knocked out, the rate of closure decreased further (**Fig. S6A, C**). Although these results are somewhat counterintuitive, the data suggests that NMIIC levels must be balanced, and both overexpression and loss impair migration, potentially due to effects on cell mechanics, force generation, and/or adhesion. ACTN4 knockout clone 2 and NMIIC knockout clone 10 only had 3 wells each that were quantifiable due to the monolayer detaching during the scratch process (**Fig. S6A-C**). This observation suggests that loss of ACTN4 or NMIIC compromise monolayer integrity, indicating these proteins also play roles in maintaining the structural cohesion of migrating cells. Despite variability across the different assays in the cancer scenario, mechanical properties exhibited consistent patterns across all conditions.

### Extending 3D spheroid characterization from normal to primary tumor-derived cells

To recapitulate tumor-like architecture *in vitro*, multicellular spheroids were generated by culturing Panc10.05 cells on agarose underlays, resulting in the formation of compact cellular aggregates by Day 4. ACTN4 and NMIIC strains impacted Panc10.05 spheroid morphology when compared to controls (**Fig. S7A**). Panc10.05 spheroid controls form smooth and compact structures. However, ACTN4 knockout and NMIIC knockout disrupted this organization, leading to a fragmented morphology with smaller satellite aggregates surrounding the center core (**Fig. S7A**). In ACTN4 and NMIIC strains, circularity (**Fig. S7B-C**) and solidity (**Fig. S7D-E**) are decreased. Both ACTN4 and NMIIC appear to be important for maintaining spheroid integrity and cohesion, suggesting they contribute to cell-cell adhesion and structural stability in 3D tumor-like contexts.

Having characterized Panc10.05 spheroid morphology and organization, we next investigated the invasive capacity of these 3D structures using a collagen-based invasion assay (**Fig. 8A**). ACTN4 and NMIIC overexpression also increased the percentage of invaded area in Panc10.05 cells (**Fig. S8A-C).** Suggesting that elevated expression of either protein may enhance invasive behavior. When comparing ACTN4 knockout clone 18 to its respective rescue, the knockout decreased in percentage of invaded area. ACTN4 knockout clone 2 did not follow the same trend; no differences were observed in this clone relative to its rescue (**Fig. S8A-B**). NMIIC KO in clone 2 and clone 10 increased percentage of invaded area compared to lenticontrol (**Fig. S8A, C**). NMIIC KO clone 10 followed the same trend of increased percentage of invaded area compared to lenticontrol, but its respective rescue had an increase in invaded area. Thus, these knockout and rescue experiments revealed variable responses across individual clones, with no consistent relationship between protein expression and invasion. These findings suggest that the effects of ACTN4 and NMIIC on Panc10.05 cell invasion are context-dependent and may be influenced by clonal variation. Also, while the invasion ability is being measured in this assay, it does not independently establish whether the changes result from increased cell motility, proliferation, survival, or differences in spheroid organization.

Given the potential relationship between tissue mechanics and tumor invasion, we next evaluated the elastic modulus of multicellular spheroids. ACTN4- and NMIIC-overexpressing Panc10.05 spheroids exhibited a significant increase in elastic modulus compared to WT and lenticontrol, but not to the GFP control level (**Fig. S8D-E**). These observations indicate that manipulation of these mechanoresponsive proteins is not fully sufficient to actively stiffen tumor-derived multicellular structures. This suggests that other factors such as extracellular matrix composition, cell-cell adhesion molecules, or additional cytoskeletal regulators are required to achieve substantial mechanical reinforcement in the tissue context. Notably, baseline Panc10.05 spheroids were mechanically softer than HPDE spheroids (**Fig. 2G** and **Fig. S8E**), implying that primary tumor cells undergo a mechanical softening during tumorigenesis. It is worth noting that ACTN4 KO clones and NMIIC KO clones, along with their respective rescue lines, could not be reliably evaluated using micropipette aspiration to measure elastic modulus. Their clustered morphology and structural organization resulted in the detachment of cell clusters from the spheroids during aspiration, preventing reliable mechanical measurements.

### Transcriptomic profiling reveals molecular changes associated with ACTN4 and NMIIC modulation

Having characterized the effects of ACTN4 and NMIIC modulation on cellular morphology, migration, invasion, and mechanical properties, we next sought to investigate the underlying molecular mechanisms that may contribute to these phenotypic changes. To identify potential pathways and molecular regulators associated with these responses, we performed RNA sequencing. Volcano plot analysis revealed distinct populations of significantly upregulated and downregulated genes following ACTN4 and NMIIC modulation in HPDE (**Fig. 6A, D)** and Panc10.05 cells **(Fig. S9A-L**). KEGG pathway enrichment analysis identified pathways that were significantly upregulated and downregulated in HPDE cells (**Fig. 6B, C, E, F**). Most notably, there are broad impacts on signaling pathways beyond cytoskeletal and adhesion genes; other pathways impacted include PI3K-Akt signaling, MAPK signaling, focal adhesions, p53 signaling, and the TCA cycle. Overall, these results indicate that ACTN4 and NMIIC influence not just motility, but also broader cellular behaviors linked to tumor biology. Additional upregulated and downregulated RNA-seq genes identified in NMIIC or ACTN4 overexpressing HPDE cells (**Table S7**), Panc10.05 ACTN4 or NMIIC knockout cells (**Table S8**), and Panc10.05 ACTN4 or NMIIC overexpression cells (**Table S9**) are provided in the supplementary tables. RNA-seq further revealed opposite expression patterns of genes involved in tight junctions, cell migration, invasion, and EMT when comparing NMIIC overexpression and ACTN4 overexpression in HPDE cells (**Table S10**). Some of these differentially expressed genes are involved in tight junctions, cytoskeletal organization, and invasion including OCLN, CORO2A, RAC2, ITGA6, and KRT8/18.

**Figure 6.**
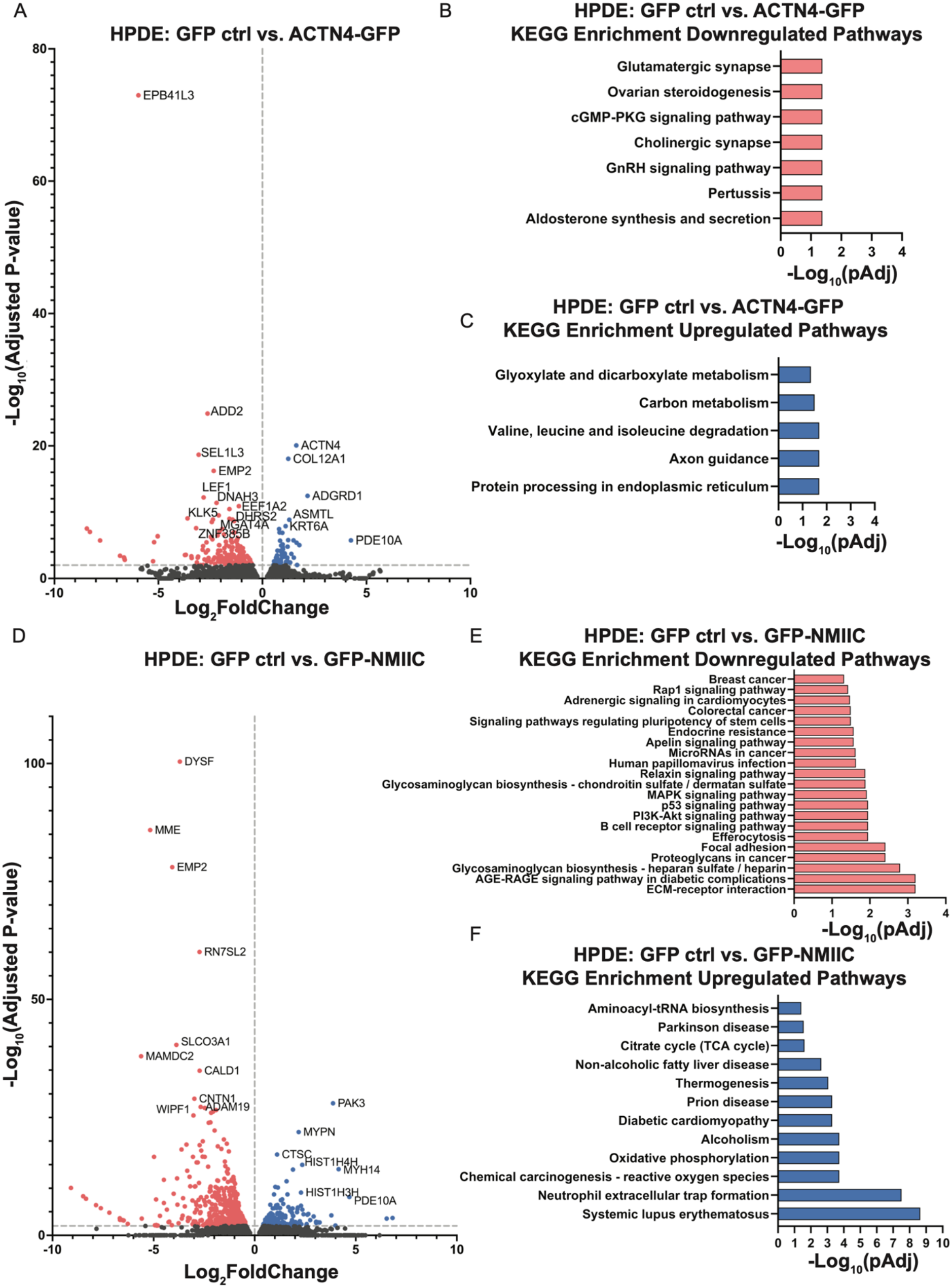
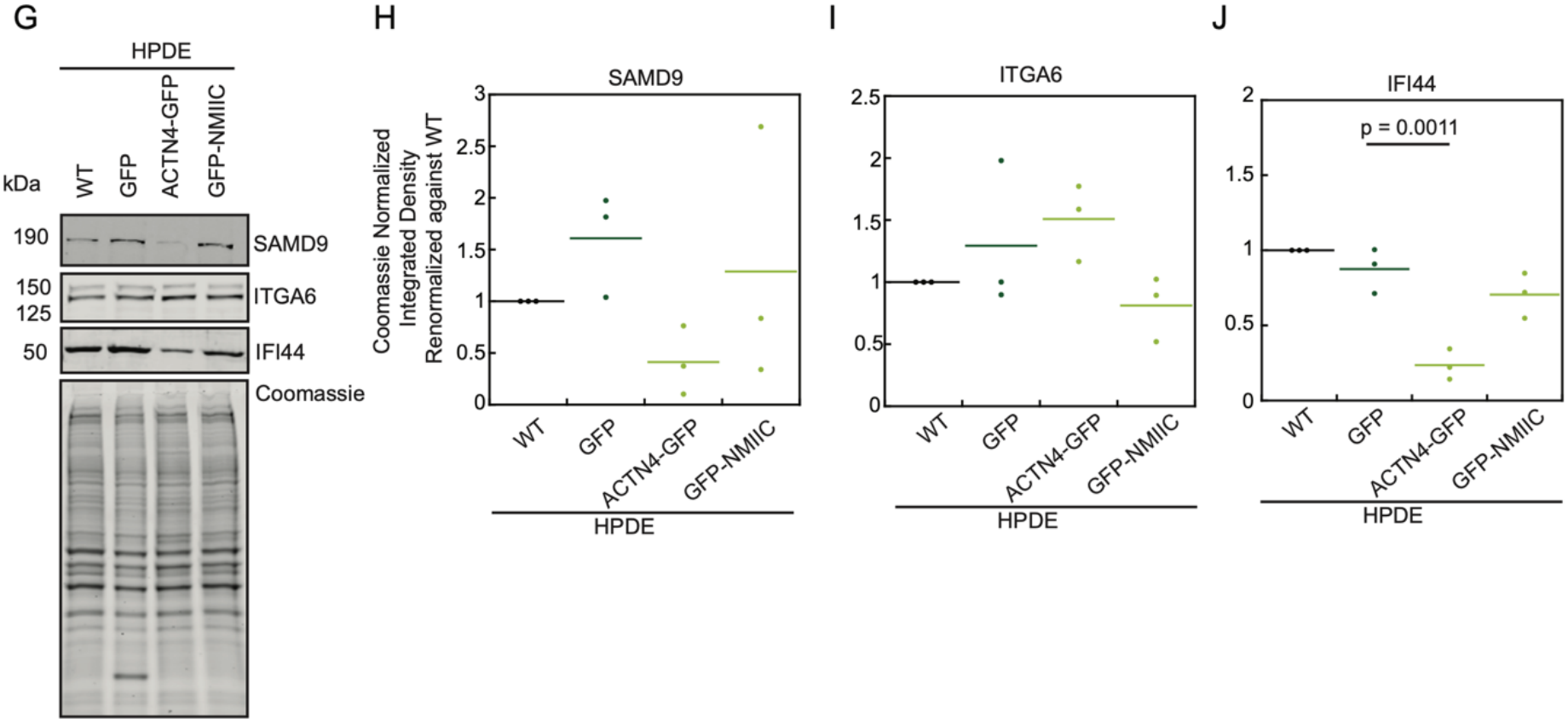
RNA-seq analysis and KEGG pathway enrichment reveal transcriptional changes in HPDE cells. Volcano plots comparing **(A)** ACTN4 and **(D)** NMIIC overexpression to GFP control in HPDE cells. Pink represents downregulated genes (left), and blue represents upregulated genes (right). The top hits are labeled with the gene name. **(B,C,E,F)** KEGG pathway enrichment analysis of differentially expressed genes highlights biological pathways associated with the transcriptional changes. Enriched pathways are shown for upregulated and downregulated genes. **(G)** Representative western blot images of SAMD9, ITGA6, IFI44, and Coomassie as a loading control. **(H)** SAMD9 showed a trend toward decreased expression in ACTN4-GFP overexpressing cells. **(I)** ITGA6 showed a trend toward decreased expression in GFP-NMIIC overexpressing cells. **(J)** IFI44 decreased in ACTN4-GFP overexpressing cells. n=3; p-values were calculated using ANOVA Fishers LSD.

To account for clonal variation in Panc10.05, we prioritized genes that exhibited consistent differential expression across independent clones in Panc10.05 cells, thereby identifying transcriptional changes that were not attributable to clone-specific effects (**Table S11**).

To validate the RNA-seq findings at the protein level, we performed western blot analysis to assess the expression of selected differentially expressed genes in HPDE cells (**Fig. 6G-J** and **Fig. S1H-O**). Specifically, expression of SAMD9 (**Fig. 6G-H**) and IFI44 (**Fig. 6G, J**) decreased in ACTN4-GFP cells, while ITGA6 (**Fig. 6G, I**) trended downwards for GFP-NMIIC cells. Reduced SAMD9 expression could suggest a loss of tumor-suppressive signaling, potentially favoring cancer cell survival or progression, while IFI44 is associated with interferon-associated signaling and cellular stress-response pathways, potentially contributing to its distinct cell state. In contrast, reduced ITGA6 expression suggests alterations in cell-matrix adhesion and epithelial-associated characteristics.

Although RNA-seq was not performed in AsPC-1 cells, selected differentially expressed genes identified in the other cell lines were further examined in AsPC-1 by western blot analysis to determine whether similar protein expression patterns were observed (**Fig. S11A-M**). Specifically, ITGA6 decreased in the NMIIC Clone 9 rescue (**Fig. S11E**), beta-catenin (**Fig. S11G**), occludin (**Fig. S11I**), and KRT18 (**Fig. S11M**) increased in the NMIIC KO Clone 9. While IFI44 decreased in the NMIIC KO Clone 4 (**Fig. S11K**). Expression of some of the proteins varied in different clones, but we observed substantial clonal variation in the expression patterns in the AsPC-1 cells.

Together, these data demonstrate that modulation of mechanoresponsive proteins is sufficient to alter multiple cellular properties associated with cancer progression, including proliferation, deformability, migration, invasion, and EMT-related signaling. ACTN4 primarily enhances migratory and invasive behaviors, whereas NMIIC increases mechanical stiffness and limits motility, indicating that distinct components of the mechanobiome differentially regulate physical states linked to metastatic potential.

## Discussion

Pancreatic ductal adenocarcinoma (PDAC) progression is increasingly recognized not only as a genetic and biochemical disease but also as a disorder of altered cellular mechanics (*22–26*). Because PDAC cells must successfully navigate dramatic physical changes, including dense stromal confinement, shear stresses during intravasation, and colonization of mechanically distinct metastatic niches. The ability to dynamically tune cytoskeletal structure is essential for disease progression. In this study, we examined how two key components of the mechanobiome, NMIIC and ACTN4, regulate the physical state of pancreatic epithelial cells and influence behaviors linked to invasion and metastasis.

Our findings demonstrate that altering the expression of individual mechanoresponsive proteins is sufficient to reprogram multiple cell properties simultaneously, including stiffness, morphology, migration, and EMT-associated signaling. Importantly, NMIIC and ACTN4 do not function redundantly; rather, they appear to regulate opposing mechanical phenotypes that together define a spectrum of metastatic competence.

### NMIIC Promotes a Mechanically Stabilized, Epithelial-Like State

Overexpression of NMIIC in HPDE cells reduced proliferation, increased cellular stiffness, and suppressed migration. These findings indicate that NMIIC exerts context-dependent and overall modest effects on cell proliferation across pancreatic epithelial and cancer cell models. In particular, NMIIC overexpression reduced proliferation relative to GFP controls, suggesting that elevated actomyosin function may impose a mechanical constraint on cell growth, potentially by increasing cortical tension and/or limiting cell cycle progression. In contrast, in Panc10.05 cells, both ACTN4 rescue and NMIIC overexpression enhanced proliferation, indicating that cytoskeletal remodeling and contractility can support growth depending on the cell context, possibly through activation of mechanosensitive signaling pathways. However, in AsPC-1 cells, ACTN4 knockout had a slight impact on proliferation, while NMIIC knockout produced variable, clone-dependent effects, with one clone showing increased growth and another exhibiting no change. This clonal variability likely reflects underlying heterogeneity and compensatory mechanisms within the cytoskeletal network. Taken together, these results suggest that ACTN4 and NMIIC are not primary regulators of proliferation but instead, play supportive, context-specific roles, with their contributions to growth being influenced by cellular state and genetic background.

Morphological analyses further highlight a context-dependent role for cytoskeletal regulators in shaping cell architecture and intercellular organization. In HPDE cells, NMIIC overexpression induced a more elongated and less round morphology, consistent with increased actomyosin contractility promoting a more polarized, higher cortical tension state. This shift may reflect reduced cellular plasticity, as heightened NMIIC function can stabilize cell shape and limit dynamic remodeling. In Panc10.05 cells, ACTN4 rescue increased cell roundness, suggesting a role in modulating cortical actin organization to favor a more rounded shape. In contrast, NMIIC manipulation had minimal effects on average roundness in this cell line; however, its loss altered higher-order organization, as evidenced by disrupted island morphology. Specifically, NMIIC knockout clones formed less cohesive and smaller cell clusters, indicating impaired cell-cell adhesion and/or mechanical coupling between neighboring cells. In AsPC-1 cells, ACTN4 and NMIIC knockout showed a decrease in roundness, suggesting a shift toward a more elongated phenotype. Collectively, these findings indicate that NMIIC plays a more prominent role in regulating both cellular morphology and multicellular organization, likely through its effects on contractility and tension transmission.

In HPDE cells, NMIIC overexpression increased effective cortical tension relative to controls, consistent with its role in generating actomyosin contractility and reinforcing a mechanically stiff cortex. This finding aligns with the elongated morphology observed in these cells, suggesting that increased contractility promotes a more tension-stabilized and less deformable state. In Panc10.05 cells, restoration of ACTN4 expression elevated cortical tension, indicating that actin crosslinking can enhance mechanical integrity, likely by facilitating force transmission across the cytoskeletal network. Unexpectedly, NMIIC knockout in Panc10.05 cells also increased cortical tension, suggesting the presence of compensatory cytoskeletal remodeling mechanisms that may involve reorganization of actin networks to maintain or even elevate contractile forces. A similar trend was observed in AsPC-1 cells, where NMIIC knockout increased cortical tension; however, re-expression of NMIIC reduced stiffness, indicating a role for NMIIC in maintaining mechanical homeostasis rather than solely driving contractility in this context. In contrast, manipulation of ACTN4 in AsPC-1 cells had no significant effect on cortical tension, further supporting a context-dependent and potentially redundant role for this protein in regulating cell mechanics. Collectively, these findings demonstrate that while NMIIC contributes to cortical tension in HPDE cells, cancer cells exhibit substantial mechanical plasticity, enabling compensation for its loss. This highlights that cortical mechanics are governed by the dynamic interplay of cytoskeletal components rather than individual regulators alone.

When examining the roles of NMIIC in regulating collective cell migration using scratch wound assays in HPDE and Panc10.05 cell lines, NMIIC exhibited a more complex influence on migration. Overexpression of NMIIC reduced the rate of closure relative to control cells, and NMIIC knockout further decreased migration. This biphasic effect suggests that NMIIC contributes to maintaining an optimal balance of contractile forces and cell mechanics necessary for effective collective migration. Too much or too little NMIIC may disrupt cytoskeletal tension or cell-cell adhesion, impairing coordinated movement. Notably, the detachment of monolayers in certain knockout clones underscores the importance of NMIIC and ACTN4 in preserving structural integrity during migration. This observation indicates that these proteins are not only modulators of motility but also key regulators of tissue cohesion.

In addition, these changes were accompanied by decreased vimentin expression, suggesting a possible attenuation of focal adhesion signaling and a shift away from EMT. Recently, NMIIC has been found to be enriched at apical junctions of ductal epithelial cells in the lacrimal gland (*27*). Also, NMIIC has been found to localize to the periderm, the outermost layer of the incisor epithelium (*28*). Non-muscle myosin II isoforms are central generators of actomyosin contractility, producing forces that regulate cell shape, adhesion, and viscoelastic properties (*29*). The broader literature shows that actomyosin networks are fundamental determinants of cancer cell migration, but their specific contributions vary depending on isoform composition and mechanical context (*10*).

While NMII proteins are commonly associated with force generation during migration, our data suggest that elevated NMIIC instead enforces cortical stability that limits cytoskeletal plasticity. Excessive contractile stabilization may reduce the ability of cells to dynamically remodel adhesions or generate protrusive structures required for efficient motility. This interpretation is consistent with emerging models in which optimal, rather than maximal, contractility is required for invasion and mechanical adaptability (*4, 30–34*). Cells that are overly stiff may resist deformation necessary for migration through confined extracellular matrices characteristic of PDAC tumors. Thus, NMIIC may function as a mechanical brake that constrains dissemination when highly expressed, highlighting the importance of balanced actomyosin activity during cancer progression.

Interestingly, CRISPR-mediated perturbations revealed that loss of NMIIC increased stiffness in metastatic AsPC-1 cells, suggesting that advanced cancer cells may rewire compensatory contractile systems. This aligns with emerging evidence that metastatic motility can recruit alternative force-generating mechanisms when canonical actomyosin pathways are altered, highlighting the redundancy of mechanical programs in cancer progression (*35*). In addition, recent work suggests that increasing cell tension might be a therapeutic strategy for inflammatory bowel disease (*36*).

### ACTN4 Enhances Cytoskeletal Plasticity and Invasive Behavior

In contrast, ACTN4 overexpression in HPDE cells increased migration speed and invasion from spheroids and elevated vimentin expression, supporting its association with a mesenchymal phenotype. Vimentin expression in EMT has a functional role in tumor invasion and protects cells from extreme mechanical deformations (*37*). On the other hand, in AsPC-1 cells, ACTN4 knockout increased migration speed. These findings suggest that the role of these proteins in regulating cell migration is context-dependent and may be altered during metastatic pancreatic cancer. Additionally, in AsPC-1 cells, NMIIC knockout increased migration speed and net displacement in one clone, suggesting that, in this context, NMIIC may act to restrain motility, by increasing cortical tension or stabilizing cell-substrate adhesions. The presence of clonal variation across this cell line further highlights the influence of cellular heterogeneity and compensatory cytoskeletal remodeling on migratory behavior. Collectively, these results suggest that while ACTN4 and NMIIC exhibits dual and context-specific functions, reflecting the dynamic balance between contractility, adhesion, and deformability that governs cell motility.

ACTN4’s affinity for actin filaments is tuned to be highly mechanoresponsive through catch-slip bond formation (*4*). As a result, ACTN4 readily organizes flexible actin networks that can promote dynamic cytoskeletal remodeling, including responding to mechanical stresses, adhesion turnover, and protrusive dynamics. These cytoskeletal features favor mechanical adaptability, enabling cells to rapidly reorganize in response to environmental cues. Building on prior observations of single-cell motility, our results demonstrate that ACTN4 acts as a positive regulator of collective migration. Overexpression of ACTN4 consistently increased the rate of gap closure, whereas ACTN4 knockout impaired closure, highlighting its essential role in coordinating group cell movement.

Collagen gel invasion assays further highlight the functional consequences of these proteins in a physiologically relevant, 3D extracellular matrix environment. ACTN4 overexpression enhanced invasion in both HPDE and Panc10.05 spheroids, while knockout generally decreased the invaded area, consistent with ACTN4 acting as a positive regulator of invasive behavior. NMIIC, however, exhibited context-dependent effects. Overexpression increased invasion in Panc10.05 cells, whereas knockout also increased invasion in certain clones. This biphasic behavior suggests that NMIIC balances cytoskeletal tension and cell adhesion to optimize invasion, and its dysregulation may trigger compensatory mechanisms that either enhance or impair ECM penetration.

These findings align with prior reports linking ACTN4 to metastatic potential (*38*) and suggest that it facilitates a mechanically permissive state that lowers resistance to deformation thereby enhancing invasive capacity (*39*). Rather than increasing contractile force directly, ACTN4 may enable cells to redistribute forces more dynamically, a property increasingly associated with successful metastasis in physically restrictive tumor microenvironments.

Mechanotransduction studies demonstrate that tumor cells convert mechanical cues into biochemical signaling that regulates migration, proliferation, and therapy resistance, emphasizing how cytoskeletal adaptors like ACTN4 can function as central signal integrators in metastatic progression (*40*). Also, the increased invasion observed in 3D matrices supports the idea that actin crosslinking proteins enhance the ability of tumor cells to mechanically couple to extracellular matrix (ECM) fibers. Importantly, metastatic dissemination is increasingly understood to rely on coordinated cytoskeletal force systems that guide persistent locomotion through confined microenvironments rather than simple increases in contractility (*35*). In addition, glucose deprivation can promote ACTN4 expression to shift to nonproteolytic-mediated migration (*41*). Thus, ACTN4 upregulation may enable PDAC cells to efficiently transmit internally generated forces to the ECM, promoting dissemination through dense stromal barriers characteristic of pancreatic tumors.

### Mechanical Phenotypes Differ Between Single Cells and Multicellular Structures

An important observation from our spheroid studies was that changes in single-cell mechanics did not translate into significant differences in bulk spheroid stiffness. This indicates that multicellular mechanical behavior emerges from collective interactions: cell-cell adhesion, force transmission across the tissue, and matrix coupling, rather than reflecting the properties of individual cells alone. Such buffering may allow tumors to maintain global mechanical integrity while permitting local heterogeneity in cytoskeletal organization. This mechanical diversity could enable subsets of cells to adopt invasive phenotypes without compromising tumor cohesion, providing a potential explanation for how metastatic subpopulations arise within otherwise structurally stable tumors.

The disruption of spheroid cohesion upon ACTN4 or NMIIC knockout suggests that these cytoskeletal components are key regulators of tissue-like structural integrity in 3D cancer models. In Panc10.05 spheroids, control spheroids formed smooth, compact, and circular aggregates, reflecting strong intercellular cohesion. In contrast, loss of ACTN4 or NMIIC in spheroids reduced compactness and displayed reduced circularity and solidity. Also, the strains led to fragmented morphologies with smaller satellite aggregates, indicating compromised cell-cell adhesion and mechanical coordination. The consistency between 2D and 3D results suggests that ACTN4 and NMIIC regulate motility but also reinforce the structural cohesion required for coordinated collective behaviors in tumor-like contexts.

Mechanistically, ACTN4 supports focal adhesions and facilitates dynamic cell-matrix interactions. ACTN4’s expression has been found to be associated with increased migration, invasion, and metastatic behaviors across multiple cancer types, including lung and ovarian carcinoma, through modulation of cytoskeletal architecture and adhesion dynamics (*42*). NMII family members, including NMIIC, generate contractile forces on the actin cytoskeleton, which is critical for adhesion maturation, polarity, and collective cell movement. Disruptions to NMII function manifest as failures in force transmission and adhesion reinforcement that can alter tissue structure and mechano-transduction (*14*).

In the context of pancreatic cancer, this structural disruption may have important biological consequences: spheroid integrity in 3D models often correlates with collective invasion potential, resistance to mechanical stress, and drug response. Cells lacking coordinated actin-myosin networks could exhibit altered migration modes, reduced cohesion during invasion, and differential mechanosensing, all of which are implicated in metastatic progression and tumor adaption to the dense stromal microenvironment that characterizes PDAC. These findings support a model in which ACTN4 and NMIIC contribute to individual cell migration and multicellular mechanical behaviors that govern tumor architecture and aggressiveness. Recently, it was found that mechanical stresses of the vasculature trigger reprogramming of tumor-repopulating cells by Piezo (*43*), emphasizing the important role of the mechanoadaptive machinery in cancer cells.

Panc10.05 spheroids were mechanically softer than HPDE spheroids. Such softening may reflect reduced cytoskeletal organization, altered cell-cell adhesion, and/or changes in actomyosin tension that enable cells to better deform within the dense pancreatic stroma. Increased deformability is thought to facilitate early invasion by allowing tumor cells to navigate confined extracellular spaces and adapt to heterogeneous mechanical microenvironments.

The increase in stiffness upon ACTN4 or NMIIC overexpression in Panc10.05 spheroids indicate that tumor cells retain the capacity to re-establish higher contractile or crosslinked states when specific mechanobiome components are upregulated. This reversibility highlights that mechanical deregulation in cancer is not a fixed property but rather a tunable phenotype governed by cytoskeletal networks.

AsPC-1 metastatic cells do not readily form compact spheroids with agarose underlays like HPDE and Panc10.05 cells do, likely due to their inherently low cell-cell adhesion and high migratory behavior that limits stable three-dimensional aggregation. Hence, collagen invasion and mechanical studies were unable to be performed in these cells after multiple attempts (data not shown). In mono-culture conditions, AsPC-1 cells exhibit weak aggregation and form loose, poorly aggregated clusters compared with other pancreatic cancer lines, such as PANC-1, which readily form compact spheroids under the same conditions, indicating reduced intercellular cohesion in AsPC-1 cells (*44*). Additionally, the aggressive and mesenchymal-like characteristics typical of metastatic cell lines may favor individual cell spreading and migration over the establishment of compact spheroid architecture, consistent with general observations that cells with more migratory phenotypes display lower adhesion and clustering in three-dimensional cultures (*45*).

Overall, PDAC progression may involve an initial softening that enhances adaptability, followed by context-dependent re-stiffening driven by mechanoresponsive proteins to support force transmission, collective invasion, or survival in mechanically challenging metastatic niches.

### Cytoskeletal Tuning Persists Throughout Disease Progression

Unlike the migratory phenotype observed in HPDE cells, rescue of ACTN4 in Panc10.05 cells may stabilize actin organization in a manner that enhances cell spreading, adhesion signaling, and downstream pro-proliferative pathways. This observation suggests that, in already cancerous cells, ACTN4 contributes not only to motility-associated structures but also to mechanotransduction cues that favor cell cycle progression. Similarly, increased NMIIC expression may elevate acto-myosin activity to levels that reinforce focal adhesion maturation and active signaling networks such as those linked to integrin engagement and cytoskeletal tension sensing, both of which are known to promote proliferation. Together, these findings point to a context-dependent role for ACTN4 and NMIIC, where their modulation shifts from regulating migration in healthy-derived epithelial cells to supporting growth and tumor cell fitness in a cancer background, underscoring the adaptability of cytoskeletal machinery during pancreatic cancer progression.

CRISPR-mediated perturbation in primary tumor-derived Panc10.05 and metastatic-derived AsPC-1 cells revealed that cancer cells remain dependent on cytoskeletal regulation even after transformation. Panc10.05 spheroids were softer than HPDE spheroids, consistent with mechanical deregulation early in tumorigenesis. Manipulating ACTN4 or NMIIC levels altered cortical tension in these cancer-derived cells, suggesting that tumor cells continuously recalibrate their mechanical machinery rather than acquiring a permanently fixed phenotype. This adaptive capacity underscores the concept of cancer as a mechanically evolving system. Instead of a binary epithelial-to-mesenchymal transition, PDAC cells may occupy intermediate mechanical states that allow them to switch between stability and plasticity as required for survival and dissemination.

RNA-seq analysis provides a mechanistic explanation for these phenotypes. This analysis revealed that ACTN4 and NMIIC drive opposing transcriptional programs that mechanistically underpin their divergent roles in migration, cohesion, and invasion. Key genes involved in tight junction stability (Occludin), cytoskeletal regulation (Coronin 2A, RAC2, CDC42EP1), and extracellular matrix interaction and invasion (Fibulin 2, ITGA6, TLL1, FKBP10) exhibited inverse expression patterns between ACTN4 and NMIIC perturbations. Additionally, regulators of epithelial-mesenchymal transition and metastatic potential, including Keratin 8, Keratin 18, and IFIT3, were differentially modulated in opposite directions, suggesting that ACTN4 promotes a pro-EMT, pro-invasive transcriptional state, whereas NMIIC restrains or fine-tunes this transition. The presence of both oncogenic (TMEM40, FKBP10) and tumor-suppressive (HERC5, IFI44) factors among these oppositely regulated genes further indicates that ACTN4 and NMIIC influence a broader balance between tumor-promoting and tumor-restraining pathways. Beyond cytoskeletal and adhesion genes, pathways involved in cell cycle regulation, MAPK, Wnt, p53, and Ras signaling were differentially impacted. These transcriptional differences are consistent with the observed phenotypic outcomes observed in migration, spheroid invasion and mechanical properties, where ACTN4 enhances motility and invasion, while NMIIC modulates cytoskeletal tension and maintains multicellular integrity. These results suggest that ACTN4 drives a pro-migratory, pro-invasive transcriptional program, whereas NMIIC restrains or fine-tunes these processes. highlighting the importance of balance between ACTN4 and NMIIC for proper cellular coordination and tissue integrity.

### A Mechanical-State Model of PDAC Progression

Together, our data support a model in which ACTN4 and NMIIC define opposing ends of a mechanical and partial EMT spectrum (**Fig. 7**):

- **ACTN4-dominant state:** Cytoskeletal remodeling, soft and dynamic, increased migration and invasion.
- **NMIIC-dominant state:** Contractile stabilization, increased stiffness, reduced migration, epithelial-like behavior.

**Figure 7.**
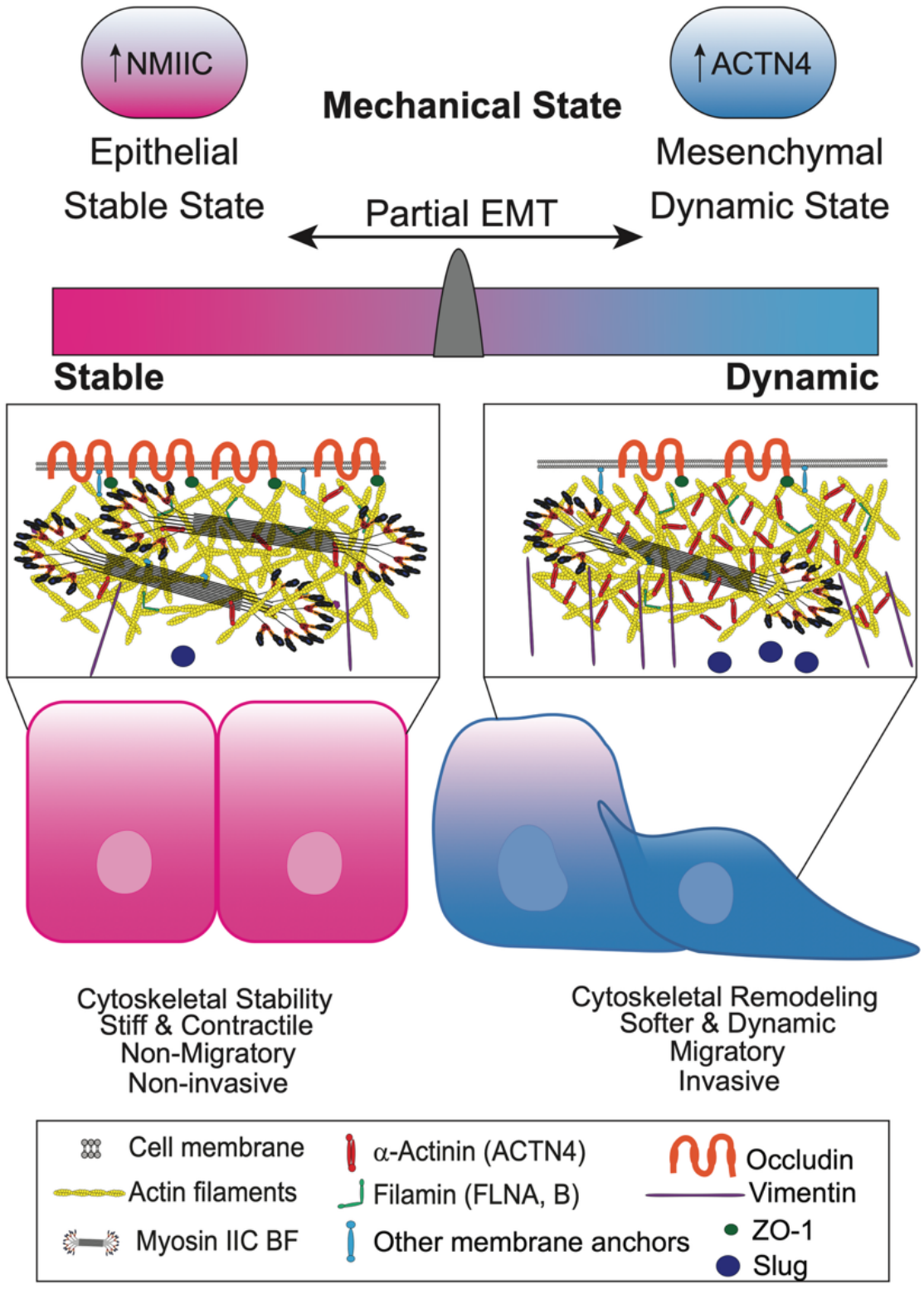
ACTN4 and NMIIC define opposing mechanical states associated with partial EMT, influencing pancreatic cancer cell dissemination. Schematic illustrating the proposed working model in which mechanoresponsive cytoskeletal proteins control the transition between epithelial stability and invasive plasticity during pancreatic ductal adenocarcinoma (PDAC) progression. In primary epithelial-like cells, elevated NMIIC promotes actomyosin-driven cortical contractility, increased cellular stiffness, stabilized cell-cell adhesion, collectively suppressing migration and maintaining an epithelial phenotype. In contrast, increased ACTN4 enhances actin network remodeling and adhesion turnover, generating a more dynamic and deformable cytoskeleton that supports mesenchymal behaviors, including increased motility and invasion in three-dimensional environments. These opposing mechanical programs establish a continuum of cellular states rather than a binary switch, enabling cancer cells to dynamically tune their physical properties in response to microenvironment constraints. During PDAC progression, cells may shift along this mechanical and partial EMT spectrum to balance structural integrity with adaptability required for dissemination and metastatic colonization. Targeting this mechanobiome-regulated plasticity may represent a strategy to limit metastasis by restricting the ability of tumor cells to reconfigure their mechanical state.

Metastatic success may depend on the ability of cancer cells to dynamically balance these states rather than permanently adopting one. Such mechanical plasticity would enable tumor cells to detach, migrate through confined environments, and subsequently re-establish stable adhesions at metastatic sites. This division of labor reflects a broader paradigm in cancer mechanobiology in which tumor progression depends not simply on increased force generation, but on the ability to dynamically recalibrate mechanical outputs in response to environmental constraints (*40*).

### Therapeutic Implications: Targeting the Mechanobiome

Recent work emphasizes that mechanical signaling networks regulate not only migration but also cell fate decisions, metabolism, and resistance mechanisms, suggesting that interventions aimed at mechano-transduction may produce broader anti-cancer effects than pathway-specific inhibitors (*40*).

The mechanobiome represents an underexplored therapeutic axis in PDAC (*11*). While most current treatments target proliferative signaling pathways, our findings suggest that disrupting cytoskeletal mechanoresponsiveness could limit metastatic spread — the primary cause of PDAC mortality— without necessarily inducing strong cytotoxic effects. Our findings therefore position ACTN4 and NMIIC as mechanistically distinct but functionally linked regulators of PDAC progression, whose coordinated modulation enables tumor cells to toggle between invasive and structurally stabilized states. Strategies that constrain mechanical adaptability may effectively “lock” tumor cells into less invasive states, potentially reducing resistance mechanisms driven by genetic heterogeneity. Small molecules like 4-HAP can activate NMIIC function, making cells more rigid and less able to invade surrounding tissues (*12, 46*). Importantly, the therapeutic relevance of modulating cytoskeletal contractility warrants further investigation. Pharmacological studies using small molecule such as 4-HAP, which promotes myosin IIC assembly and enhances cortical tension, could be used to test whether restoring or augmenting NMIIC function alters migration, invasion, and spheroid mechanics. Treatment of both wild-type and ACTN4/NMIIC perturbed cells with 4-HAP in 2D and 3D assays, including scratch wound assays, collagen invasion assays, and spheroid stiffness measurements, would provide insight into whether pharmacological modulation can rescue or exacerbate the observed phenotypes. Combining 4-HAP treatment with live-cell imaging and traction force microscopy could further elucidate how changes in contractility influence collective behavior and force transmission.

In addition to 4-HAP, complementary use of inhibitors targeting actomyosin dynamics would provide critical mechanistic insight. For example, blebbistatin, a non-selective non-muscle myosin II ATPase inhibitor, has been widely used to reduce cellular contractility and disrupt actomyosin force generation. Similarly, inhibition of upstream regulators using the ROCK inhibitor Y-27632 decreases myosin light chain phosphorylation and cytoskeletal tension and has been shown to significantly reduce collective cell migration and traction force-dependent signaling in epithelial systems (*47*). The ROCK inhibitor Fasudil reduces proliferation and dissemination of fibrosarcoma, melanoma, breast, and bladder cancer cells (*48–51*). This compound also reduces extravasation of PDAC cells and their attachment to secondary sites (*52*). Together, these agents provide a framework to test whether ACTN4-driven phenotypes depend on contractility or actin organization.

This study demonstrates that mechanoresponsive cytoskeletal proteins are active regulators of pancreatic cancer behavior, not merely structural components. By controlling how cells generate, sense, and respond to force, proteins such as ACTN4 and NMIIC influence whether cells remain confined to the primary tumor or acquire the plasticity required for metastasis. Notably, actin disruption has been shown to induce significant changes in cell morphology and nuclear structure, highlighting its importance in mechanotransduction and invasive behavior (*53*).

### Limitations and Future Studies

Despite these findings, several limitations of this study should be considered. First, the use of established pancreatic cancer cell lines provide a controlled system to investigate the contributions of ACTN4 and NMIIC to cellular mechanics and dissemination; however, these models may not fully recapitulate the molecular and mechanical heterogeneity of pancreatic tumors *in vivo*. Additionally, although genetic manipulation of ACTN4 and NMIIC revealed changes in cellular morphology, mechanical properties, and migratory and invasive behaviors, the underlying molecular mechanisms remain to be fully elucidated. The context-dependent effects observed across different cellular backgrounds, together with variability between individual knockout clones, further highlight the complexity of these pathways. Future studies incorporating patient-derived models, organoid systems, and *in vivo* approaches will be important to validate these findings and determine how ACTN4 and NMIIC contribute to pancreatic cancer progression within the tumor microenvironment. Further investigation into the molecular pathways connecting these proteins to partial EMT and cellular mechanics may also provide additional insight into how distinct mechanical states influence cancer cell dissemination and metastasis.

Future work should examine how these proteins integrate with mechano-transduction pathways, such as focal adhesion kinase signaling and matrix stiffness sensing, and how their regulation changes in the dense desmoplastic microenvironment unique to PDAC. Given the RNA sequencing results implicating integrin signaling and extracellular matrix interactions, additional experiments using integrin-targeting agents (alpha 6 or beta 1 integrin inhibitors) like aminoflavone (*54*) could determine whether ACTN4-driven invasion is dependent on ECM engagement. Furthermore, targeting downstream signaling pathways identified in this study including MAPK signaling using MEK inhibitors, such as PD98059 or trametinib, would help establish whether transcriptional changes induced by ACTN4 are functionally required for invasion and EMT-related phenotypes (*55, 56*). Additionally, hemisplenectomy models could be used to evaluate metastatic colonization and dissemination capacity using the ACTN4 and NMIIC strains in AsPC-1 cell lines generated in this study. Treatment of tumor-bearing mice with 4-HAP would further determine whether modulation of myosin IIC activity can reduce tumor invasion or metastasis *in vivo*. Analysis of excised tumors using histology, immunohistochemistry, and RNA sequencing would enable correlation of *in vivo* phenotypes with changes in cytoskeletal organization, tissue architecture, and gene expression programs. Collectively, these studies will help define the mechanistic and therapeutic significance of the ACTN4-NMIIC axis, with the potential to identify novel strategies for targeting cytoskeletal regulation in pancreatic cancer.

Ultimately, these findings underscore the complexity of pancreatic cancer progression and highlight the need to understand cancer dissemination not because of a single molecular or mechanical alteration, but rather as the result of dynamic interactions between cell state, molecular regulation, and mechanical properties.

## Materials and Methods

### Plasmid generation

pLV-eGFP (Addgene # 36083) was used to generate a GFP-tagged NMIIC (N-terminal label on gene *MYH14*) and an ACTN4-GFP tagged (C-terminal label on gene *ACTN4*). Human NMIIC coding sequence (Variant 3) was used from pFN21AA2034 (Kazusa DNA #FHC00313). All plasmids were verified by Sanger sequencing. Primers can be found in **Table S3**. Human *ACTN4* coding sequence (Variant 1) was used from eGFP-ACTN4-N1 (gift from Allan Wells).

### Cell lines and culture

Human Pancreatic Ductal Epithelial (HPDE) cells were obtained from Dr. Ming-Sound Tsao (University of Toronto, Ontario, Canada). Human primary tumor-derived Panc10.05 cells and human metastatic site-derived AsPC-1 cells were purchased from ATCC. HPDE cells were grown in Keratinocyte media (Gibco #10724011) supplemented with human recombinant epidermal growth factor, bovine pituitary extract, and 1% penicillin and streptomycin (Sigma-Aldrich #P0781). Panc10.05 and AsPC-1 cells were grown in Panc Media (RPMI 1640, l-glutamine media (Gibco #11875093) supplemented with 1% penicillin and streptomycin [Sigma-Aldrich #P0781], sodium pyruvate (Gibco #11360070), nonessential amino acids (Gibco #11140050), 10% fetal bovine serum (ATLAS Biologicals #F0500D), and 0.2% insulin (Gibco #12585014) using standard culture methods. HEK293-T cells were grown in DMEM (+) 4.5 g/L D-Glucose, l-glutamine media (Gibco # 1995065) supplemented with 10% FBS (Atlas Biologicals #F0500D) and 1% penicillin and streptomycin (Sigma-Aldrich #P0781).

In accordance with NIH guidelines, all cell lines were authenticated using the short tandem repeat profiling service in the genetic resources core facility at Johns Hopkins University. Routine Mycoplasma testing was performed using the MycoAlert Mycoplasma Detection Kit (# <u>LT07-318</u>) every 3-6 months. All adherent cell lines were cultured in tissue-culture-treated flasks (Corning #353136). Cells were detached with 0.05% trypsin/EDTA (Gibco #25300054), and trypsin was neutralized with fully supplemented RPMI 1640 media (Panc10.05 and AsPC-1 cells), while defined trypsin inhibitor (Gibco # R007100) was used 1:1 for HPDE cells. Cultures were maintained at 37°C and 5% CO_2_ in a humidified incubator. Cell lines were grown for no more than 10 passages in all experiments. Additionally, Panc10.05 cell lines were always given at least 48 hours to adhere to substrate before experiments were conducted.

### Engineered cell lines

GFP-tagged NMIIC and ACTN4 overexpression lines were generated in HPDE, Panc10.05, and AsPC-1 backgrounds. GFP-NMIIC and ACTN4-GFP were individually co-transfected into HEK293-T cells with pVSV-G envelope plasmid (Addgene plasmid #138479) and second generation pCMV-dR8.2 packaging plasmid (Addgene plasmid #8455) via Lipofectamine® 3000 (Invitrogen #L3000). Virus was collected for a total of 92 hours.

The lentiviral media was collected, filtered through a 0.45-µm PVDF membrane (Thomas Scientific #1159T80), and stored at −80°C. Lentiviral media was added to HPDE, Panc10.05, and AsPC-1 cultures for transduction in 8 µg/mL Polybrene (Millipore Sigma #TR1003G). HPDE and Panc10.05 cells were transduced and treated with 2 µg/mL puromycin (Gibco #A11138-03) for 48-72 hours post-transduction. While AsPC-1 was transduced and treated with 4 µg/mL puromycin. Monoclonal lines were generated via serial dilution, flow sorted for GFP, and screened for NMIIC and ACTN4 expression via immunoblotting.

NMIIC and ACTN4 knockout lines and lenticrispr control were generated in Panc10.05, and AsPC-1 backgrounds using the CRISPR/Cas9 construct lentiCRISPRv2 from Zhang Lab Genome-scale CRISPR Knock-out (GeCKO). Three separate gRNA sequences against the *MYH14* and *ACTN4* gene were designed using the program https://crispor.gi.ucsc.edu/ (**Table S1, S2**) (*57*). The gRNA sequences were cloned into the lentiCRISPRv2 construct and transiently transfected into the cells.

All knockout, GFP control, GFP-NMIIC, and ACTN4-GFP exogenous expression cell lines were validated by assessing NMIIC and ACTN4 expression via immunoblotting and insertion/deletion mutations in the guide-RNA targeting region of genomic DNA via Sanger sequencing. To sequence the guide RNA target region of the genomic DNA, genomic DNA was first extracted from cells using the Monarch Genomic DNA Purification Kit (New England Biolabs #T3010S). A PCR product of about 200 base pairs before and after the gRNA target sequence was generated using the genomic DNA as a template and adding restriction enzyme sites to insert into a pBS plasmid maintained in Dr. Douglas Robinson’s (Johns Hopkins School of Medicine, Baltimore, U.S.) lab. The PCR product containing genomic DNA sequences of the gRNA target region was inserted into a pBS plasmid with ampicillin resistance and transformed into STBL2 competent bacteria (ThermoFisher Scientific). Mini-cultures were created from the transformants followed by plasmid extraction, and the extracts were sent out for DNA sequencing (Azenta). BLAST software (https://blast.ncbi.nlm.nih.gov/Blast.cgi) was then used to align the plasmid sequences to the human genome. CRISPR/Cas9 mutations of the generated cell lines can be found in **Table S4**.

### Protein extraction, SDS-PAGE, and immunoblotting analysis

Cell lysates were prepared using 1X sample buffer (0.5M Tris pH 6.8, glycerol, 10% SDS, 0.1% Bromophenol Blue, and 5% β-mercapto-ethanol) and with PMSF (0.1 mM), Protease Inhibitor Cocktail (5 µg/mL Leupeptin, 1 µg/mL Benzamidine, 2 µg/mL Pepstatin A, 100 µg/mL TAME, 80 µg/mL TPCK in ethanol), TLCK (0.15 mM), and aprotinin (1 µg/mL). Protein concentrations were determined via Bradford Assay (Bio-Rad #5000006). Loading samples were prepared at a protein concentration of 1 µg/µL. Lysates were heated at 95°C for 5 min before being run through a QIAshredder (Qiagen #79656) to remove RNA. 10 µg of protein was run on in-house 10% SDS-PAGE gels and transferred to 0.45 µm nitrocellulose membranes (Bio Rad # 1620115) at 90V for 90 min at 4°C. Blots were blocked for 1 hr at room temperature in either 5% BSA (Cell Signaling #9998) in TBS with 0.1% Tween (Bio Rad) or 5% milk in PBS with 0.1% Tween. Primary antibodies (**Table S5**) were diluted in 5% milk/PBS-T (Tween 20 Bio-Rad #1706531) or 5% BSA/TBS-T and incubated with membranes overnight at 4°C. LiCor fluorescent secondary antibodies (goat-anti-mouse #926-68020; goat anti-rabbit, #926-32211) were diluted in 1:10,000 in 1% milk/PBS-T or 1% BSA/TBS-T and incubated for 30 min at room temperature before imaging on a LiCor Odyssey CLx System.

### Micropipette aspiration (MPA), effective cortical tension and elastic modulus quantification

MPA is performed with an instrumental setup as previously described (*58*). In short, micropipettes of ∼7.5 μm radius were forged using the MDI Programmable Multipipette Puller (SKU BZ10133958). The exact radius of each pipette was measured for each experiment. Cells were washed once with 1X PBS, trypsinized (0.05**%** Trypsin-EDTA) for 5 min, and seeded in respective cell culture media on imaging chambers at approximately 5-10% confluency. Small aspiration pressure was generated to form attachment between the cell and the pipette tip. Time-lapse images capturing cell deformation were acquired on an Olympus IX81 microscope equipped with MetaMorph software while lowering the water tank and recording the tank displacement for each frame of the time-lapse.

The aspiration pressure was then increased to the equilibrium pressure (ΔP) at which the length of the cell inside the pipette (L_p_) is equal to the radius of the pipette (R_p_). At this point, the equilibrium pressure (ΔP) was extracted, and the radius of the cell at that point was quantified. The effective cortical tension (T_eff_) is calculated using the Young-Laplace equation:

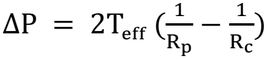

where ΔP = aspiration pressure that produces cell deformation

T_eff_ = effective cortical tension

R_p_ = pipette radius

R_c_ = cell radius

For measuring elastic modulus of spheroids, micropipettes of 40-55 µm radius were forged. Spheroids were resuspended gently using a wide tip pipette and seeded in respective cell culture media on imaging chambers. Small aspiration pressure was generated to form attachment between the spheroid and the pipette tip. The aspiration pressure was increased in increments up to the maximum the system can handle. Using ImageJ, the length of the deformation was captured for every pressure jump. Then, the length of deformation of the spheroid in the pipette was divided by the pipette radius (L_p_/R_p_), which is then plotted on the x-axis while the ΔP is plotted on the y-axis. A slope was extracted and used to calculate elastic modulus, using the following equation (*59*):

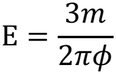

where E = elastic modulus

m = slope

*φ* = 2.1

### Cell growth assay

A colony formation assay was used to assess cell growth. 4,000 cells were seeded in a well of 24-well plates. The cells were cultured for 6 days and fixed in 4% paraformaldehyde (200 µL) on the respective day. Each well was stained with 0.05% Crystal Violet (Fisher Scientific) for 10 min. Crystal violet was washed with water 3 times per well and plates were allowed to air dry for 24 hrs. Then, 10% acetic acid was added to the stained well for 10 min at room temperature. Absorbance was measured at 590 nm using a FLUOstar Omega plate reader (BMG Labtech).

### Cell migration assays

Scratch-wound assays were performed to assess cell migration via wound closure. HPDE and Panc10.05 cell lines were seeded at confluency in 96-well plates (35,000 cells per well). The cells were incubated for 24 hrs (HPDE) and 48 hrs (Panc10.05), and scratches were inflicted in each well using a 200 µL pipette tip. Wells were washed with 1X PBS. Immediately, each well was imaged every 30 min for 16-18 hrs at 37°C in 5% CO_2_, using a Molecular Devices ImageXpress Micro XLS Widefield High-Content Analysis System. Timelapse files were created for each well using the MetaXpress high-content analysis software. Percent gap closure values were calculated using the timepoint 0 and timepoint 16 hours by tracing the scratches and measuring respective area and perimeter via ImageJ software.

For Panc10.05 cells, the area and perimeter were measured at time points 0, 4.5, 9, 13.5, and 18 hours. We calculated percent closed area (Area of each timepoint – Area at timepoint 0). Then, we plotted the time (hrs) on X-axis and percentage closed area on the Y-axis to extract a slope. The slope represents the rate of closure. The slope value was used to generate the dot-plot.

For random migration assay, cells were seeded in a 96-well plate (1,000 cells per well). The cells were incubated for 24 hrs (HPDE/AsPC-1) and 48 hrs (Panc10.05). Each well was imaged every 30 min for 16-18 hrs at 37°C in 5% CO_2_, using a Molecular Devices ImageXpress Micro XLS Widefield High-Content Analysis System. Time-lapse files were created for each well using the MetaXpress high-content analysis software. The centroid of 40-60 cells per cell line was recorded via ImageJ software.

### Spheroid formation

Agarose underlay method was adapted from a review describing concave non-adherent surfaces (*60*). In short, 1% agarose-1X PBS was autoclaved and then left on a 65 °C heat block to cool down and maintain warmth for 10 min. 50 µL of the warm agarose was pipetted into 96 well plates (Falcon # 353072) to create an agarose underlay quickly so as to prevent premature polymerization. After polymerization of the agarose (30 min at room temperature), 3,000 cells were seeded on Day 0 with respective culturing media containing final 2% Corning® Matrigel® (Corning #354230) and 5 ng/mL EGF (Thermo Fisher #PHG0311L). Plates were centrifuged at 300xg for 1 min to concentrate the cells to the middle of the agarose underlay. On Day 4, spheroids were collected with a wide-tip pipette and used for downstream assays.

### Collagen Invasion assay

Spheroids were seeded with collagen following previous published protocol from the Ewald Lab (*61*). In short, collagen I (Gibco #A10483-1) was prepared on ice by neutralizing rat tail collagen I and allowing the collagen to polymerize on ice until it turns translucent. Neutralized collagen I was used to make underlays on 96 well plates. The spheroids were collected and resuspended in polymerized collagen I and plated at 37 °C. Spheroids were imaged every 24 hrs for up to 4 days using Molecular Devices ImageXpress Micro XLS Widefield High-Content Analysis System.

### RNA Sequencing

HPDE and Panc10.05 stable lines were prepped at low passage number in 10 cm culture treated dishes (*i.e*., three biological replicates per cell line) used to collect RNA

using the PureLink RNA Mini kit (Invitrogen #12183018A) with DNase digestion following the manufacturer’s protocol. After isolation of RNA, samples were sent to Novogene (https://en.novogene.com/) for quality control, library preparation, sequencing, and preliminary analysis. Genes with padj <0.05 were assigned as differentially expressed.

To account for clonal variation in the two knock out clones, Panc10.05 ACTN4 KO clone 2 and ACTN4 KO clone 18, we obtained the list of significantly altered genes from Novogene’s experimental dataset (p<0.05). Genes that were altered in both clones were extracted into an excel sheet by using the following steps:

In Sheet 1, which contains ACTN4 KO clone 2 genes

=ISNUMBER(MATCH(A1,Sheet2!A:A,0))

In Sheet 2, which contains ACTN4 KO clone 18 genes

=ISNUMBER(MATCH(A1,Sheet1!A:A,0))

These formulas were then applied to all genes in their respective excel sheet to yield True/False output. Where a “True” output indicates that the gene is a common gene in both clones, and a “False” output indicates that the gene is only differentially expressed in one clone.

Genes with “False” output were filtered out by sorting the True/False category from smallest to largest, where “False” is considered as smaller and is sorted to the top. These genes where then filtered out, leaving only commonly altered genes between Panc10.05 ACTN4 KO clone 2 and ACTN4 KO clone 18 behind.

Genes that are commonly altered, but with different expression direction (*i.e*. downregulated in one clone but upregulated in the others) were then excluded. The same steps were repeated for Panc10.05 NMIIC KO clone 2 and Panc10.05 NMIIC KO clone 10.

For Panc10.05 ACTN4 OE and Panc10.05 NMIIC OE, significantly altered genes with a p-value<0.05 were selected. This was repeated for HPDE ACTN4 OE and HPDE NMIIC OE.

### Statistical analysis

Statistical analysis was performed using KaleidaGraph (Synergy Software). Nonparametric data sets were analyzed by a Kruskal–Wallis test followed by a Mann–Whitney–Wilcoxon test. Parametric data sets were analyzed by an ANOVA Fishers LSD test. Calculated p-values that are lower than or equal to 0.05 were statistically significant.

## Data and resource availability

RNA-seq data has been deposited in Gene Expression Omnibus under accession GSE358467. All other relevant data and details of resources can be found within the article and its supplementary information.

## Author contributions

E. Parajón contributed to the conceptualization of the project, led data acquisition and analysis, methodology development, and writing and editing. N. Le, S. Mun, and A. Houser assisted with data acquisition and analysis. B. Talavera Figueroa, D. Dolgitzer, T. Nguyen, A. Santillan, and P.A. Iglesias contributed to data analysis. D.N. Robinson contributed to the conceptualization, funding acquisition, data analysis, supervision, and writing and editing of the manuscript.

## Supporting information

Supplemental Table S7. HPDE Overexpression Hits from RNASeq analysis

Supplemental Table S9. Panc Overexpression Hits from RNASeq analysis

## Supplemental Materials

Supplemental Materials includes Supplemental Figures S1-S11 and Supplemental Tables S1-S12. Supplemental Tables S7, S8, and S9 include the hits from the RNAseq analysis and are uploaded as separate files.

**Figure S1.**
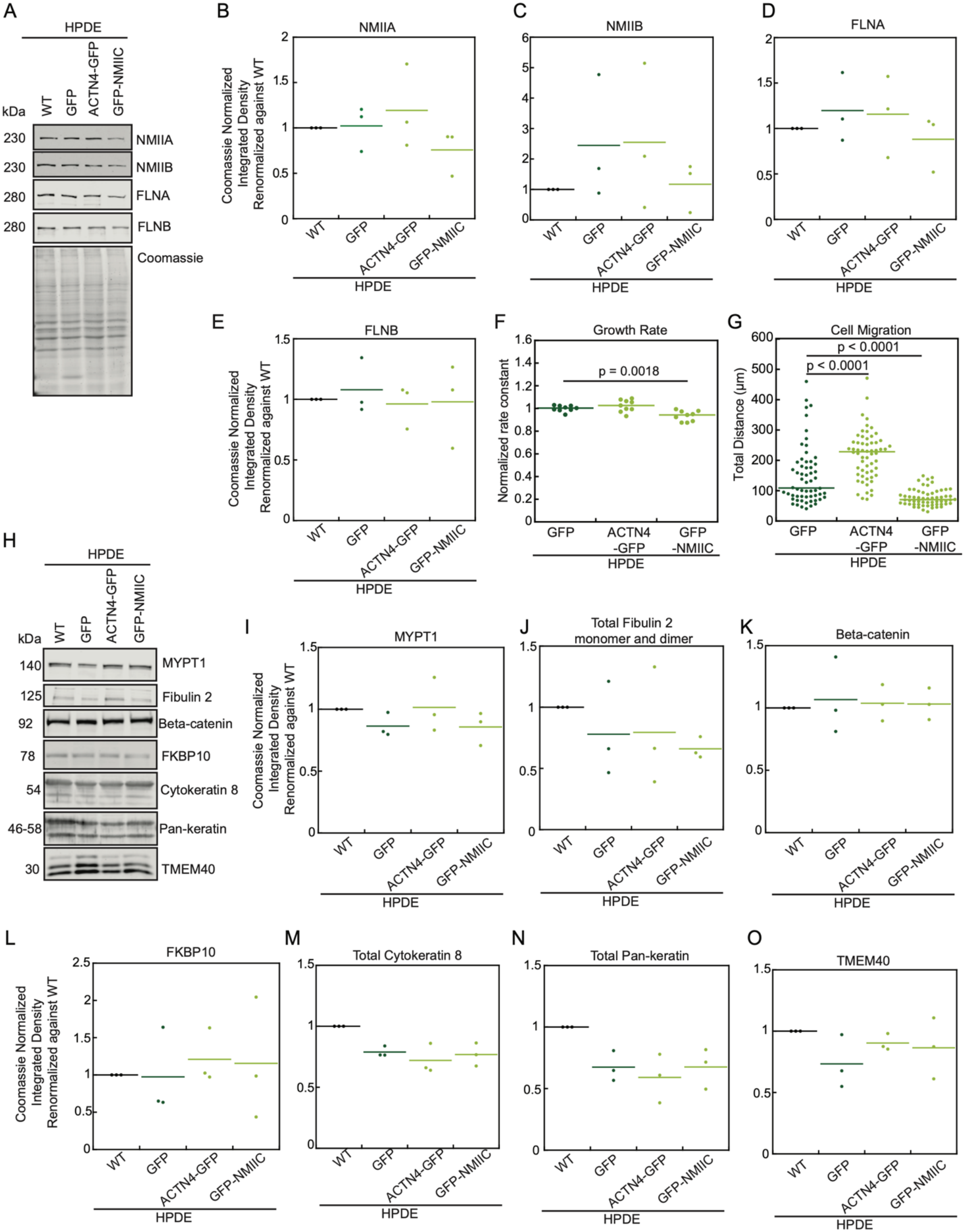
Characterization of paralog proteins and additional candidate proteins. **(A)** Representative western blot images of paralogs **(B)** NMIIA, **(C)** NMIIB, **(D)** FLNA, **(E)** FLNB, and Coomassie as a loading control in HPDE cells. No changes in the paralogs. **(F)** Normalized rate constant of HPDE cells, GFP-NMIIC overexpressing cells have a slight decrease in growth rate. Three rounds of growth rates were obtained in triplicate and normalized to respective GFP control. Each dot represents one well. **(G)** Total distance traveled in HPDE cells. ACTN4 overexpression has an increase in total distance. Each dot represents one cell. **(H)** Representative images of additional candidate proteins **(I)** MYPT1, **(J)** Total Fibulin 2, **(K)** beta-catenin, **(L)** FKBP10, **(M)** total cytokeratin 8, **(N)** total pan-keratin, **(O)** TMEM40. No changes were detected in these proteins. For western blots: n=3, p-values were calculated using ANOVA Fishers LSD. For growth rate and total distance, p-values were calculated using the Kruskal–Wallis test followed by a Mann–Whitney–Wilcoxon test.

**Figure S2.**
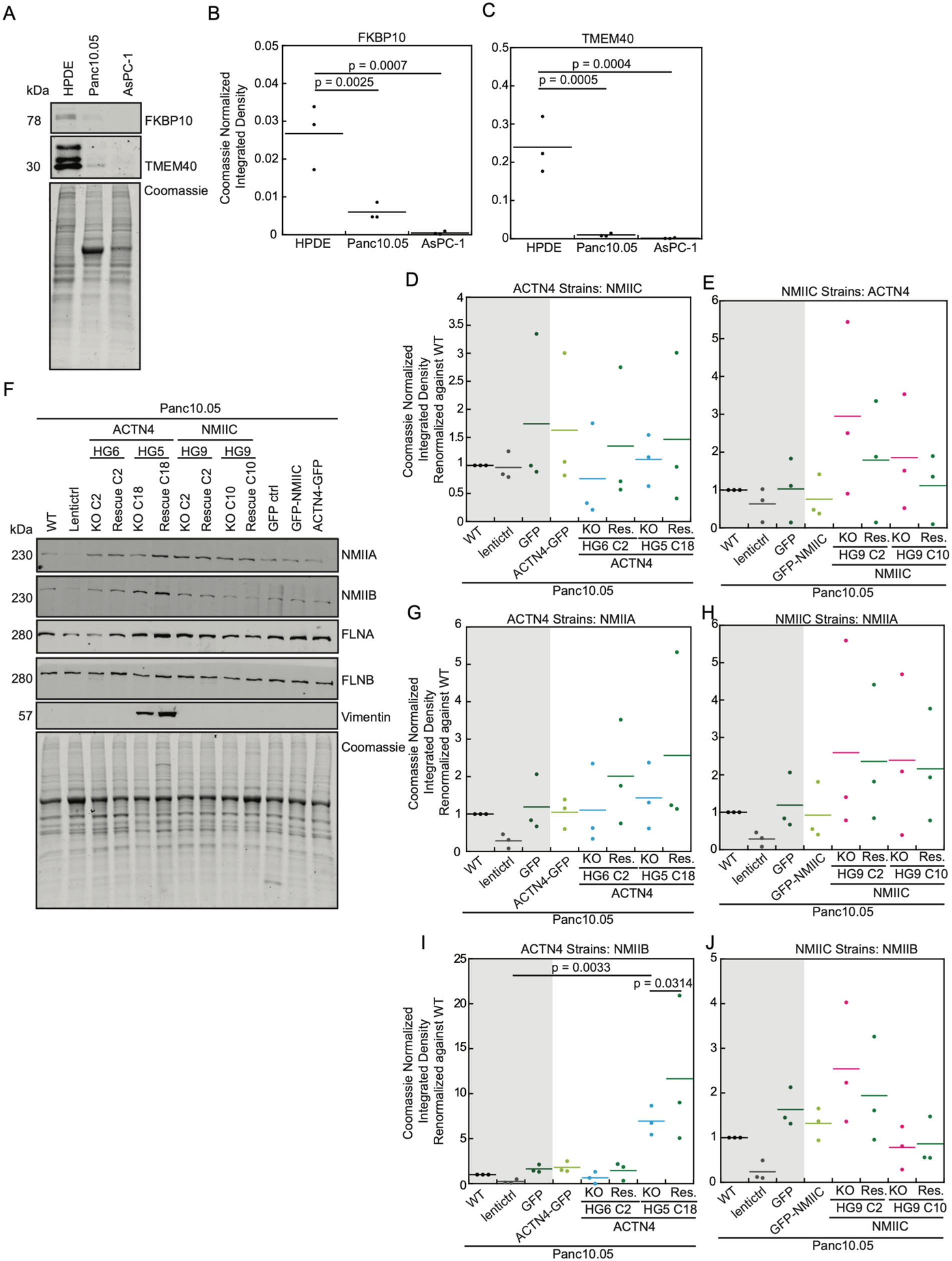
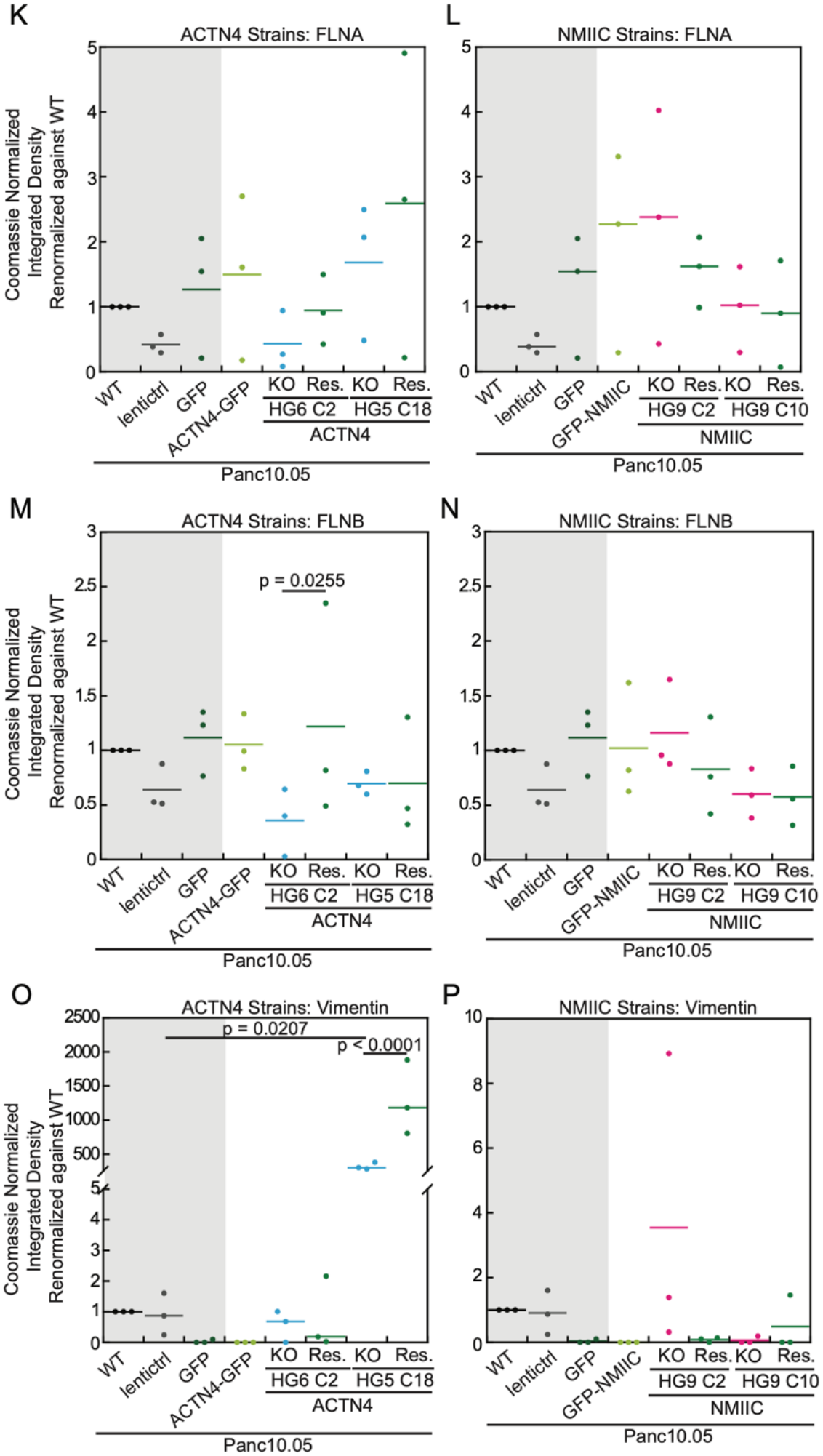
Characterization of the normal epithelial-derived cells to primary pancreatic cancer-derived cells. **(A)** Representative images of western blots probing for Notch 3, TMEM40, and Coomassie staining in HPDE, Panc10.05, and AsPC-1 WT cells. **(B)** FKBP10 and **(C)** TMEM40 expression levels progressively decrease across cell lines HPDE, Panc10.05, and AsPC-1, with AsPC-1 cell line exhibiting the lowest expression. **(D)** NMIIC is not altered in the ACTN4 strains, and **(E)** ACTN4 expression is not altered in the NMIIC strains. **(F)** Representative western blot images of protein paralogs NMIIA, NMIIB, FLNA, FLNB, Vimentin, and Coomassie staining in Panc10.05 cells. **(G, H)** NMIIA is not altered in the Panc10.05 cell lines. **(I)** NMIIB is increased in ACTN4 KO, and rescue further increases NMIIB expression with clonal variation. **(J)** NMIIB is not altered in the Panc10.05 NMIIC cell lines. **(K, L)** FLNA is not altered in the Panc10.05 cell lines. **(M)** FLNB increases in the ACTN4 clone 2 rescue, but not in clone 18 rescue, indicating clonal variation. **(N)** FLNB is not altered in the NMIIC clones. **(O)** ACTN4 strains have clonal variation in vimentin expression, while the other **(P)** NMIIC cell lines have limited to no detectable vimentin in Panc10.05 cells. The gray area represents the same experimental controls. For western blots: n=3, p-values were calculated using ANOVA Fishers LSD.

**Figure S3.**
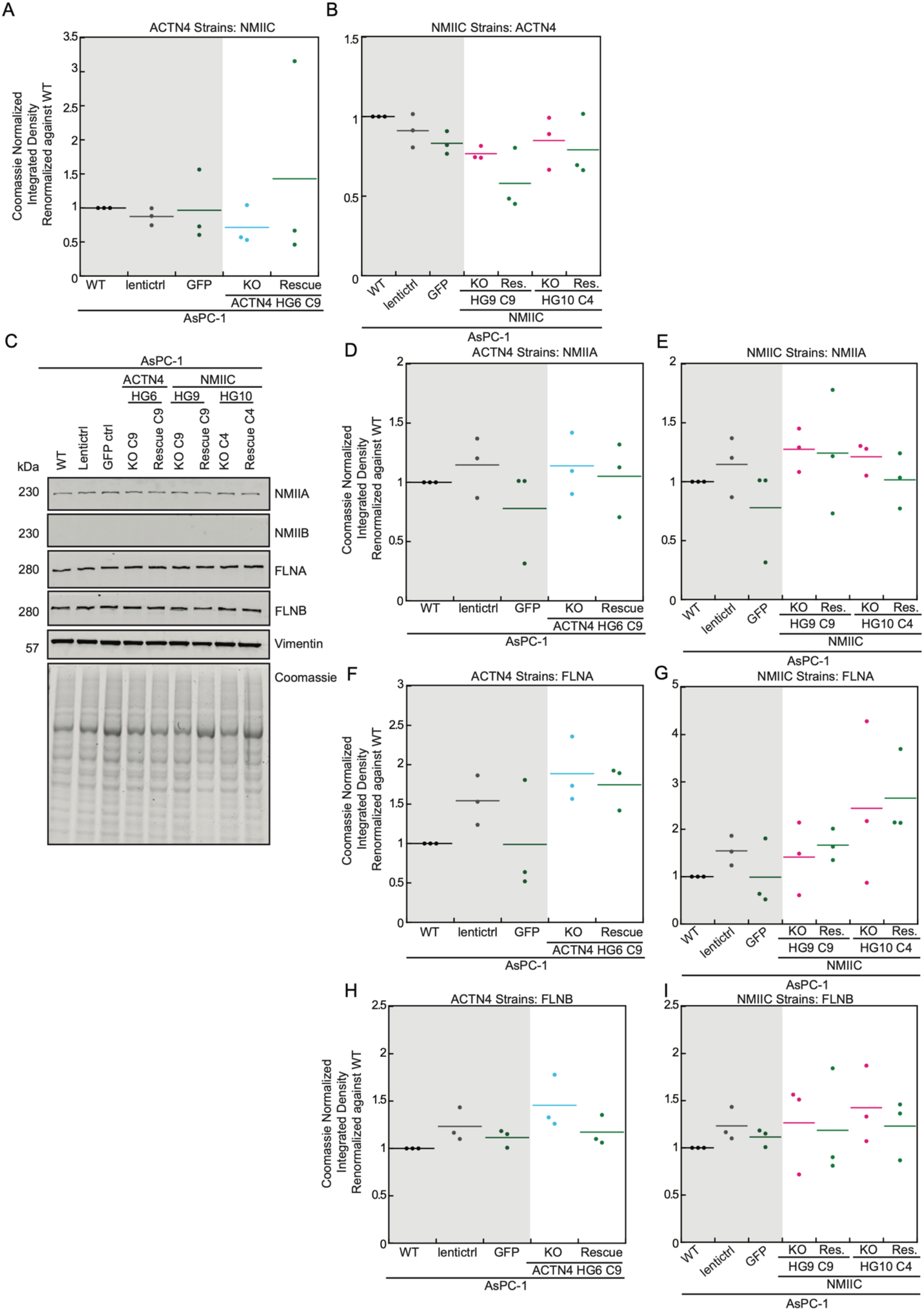
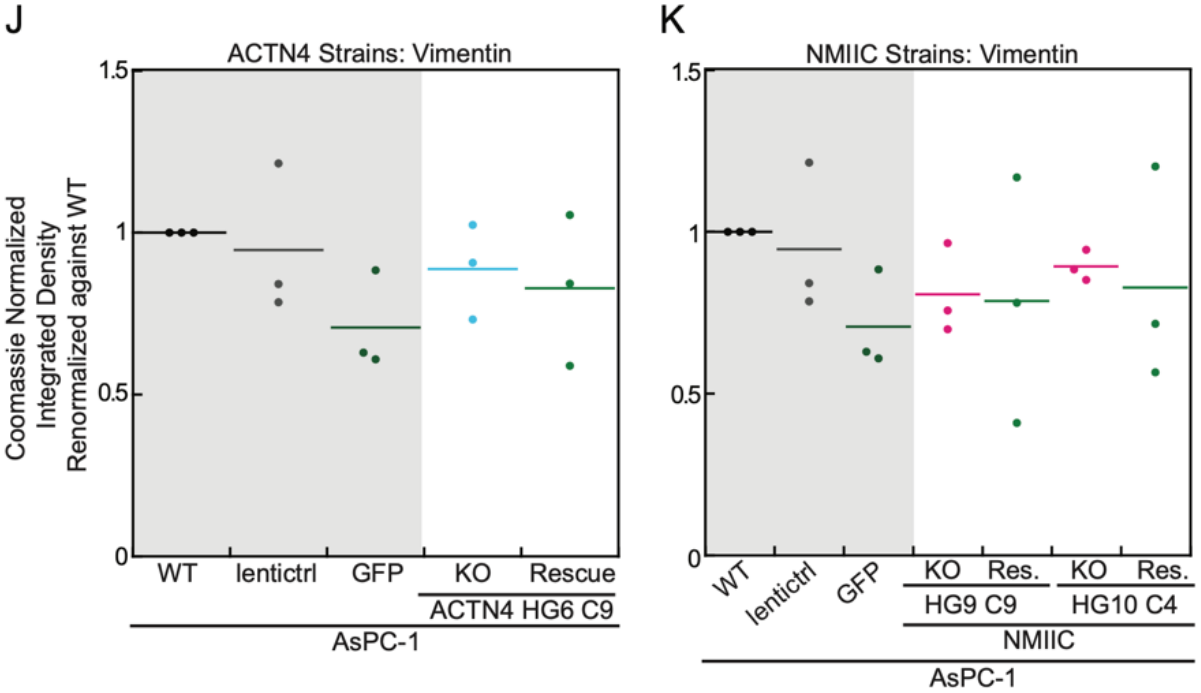
Characterizing ACTN4 and NMIIC knockouts in the metastatic AsPC-1 cell line. **(A)** NMIIC expression was not altered in the ACTN4 strains. **(B)** ACTN4 expression was not altered in the NMIIC strains. **(C)** Representative western blot images of ACTN4 and NMIIC strains probing for NMIIA, NMIIB, FLNA, FLNB, Vimentin, and Coomassie staining. **(D-K)** Quantification of western blot shows no alterations in the proteins probed for in the ACTN4 and NMIIC strains. The gray area represents the same experimental controls. For western blots: n=3, statistics used was ANOVA Fishers LSD.

**Figure S4.**
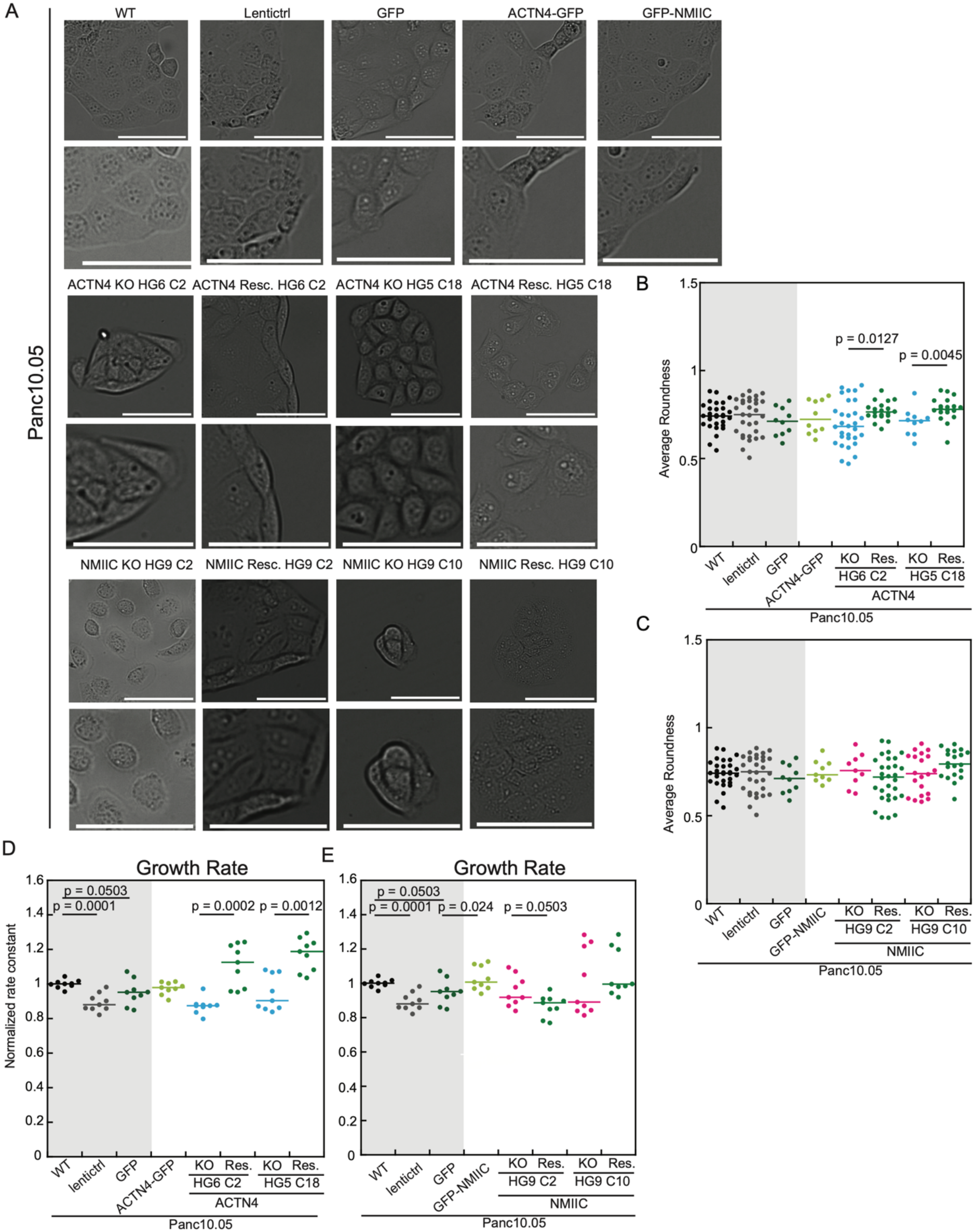
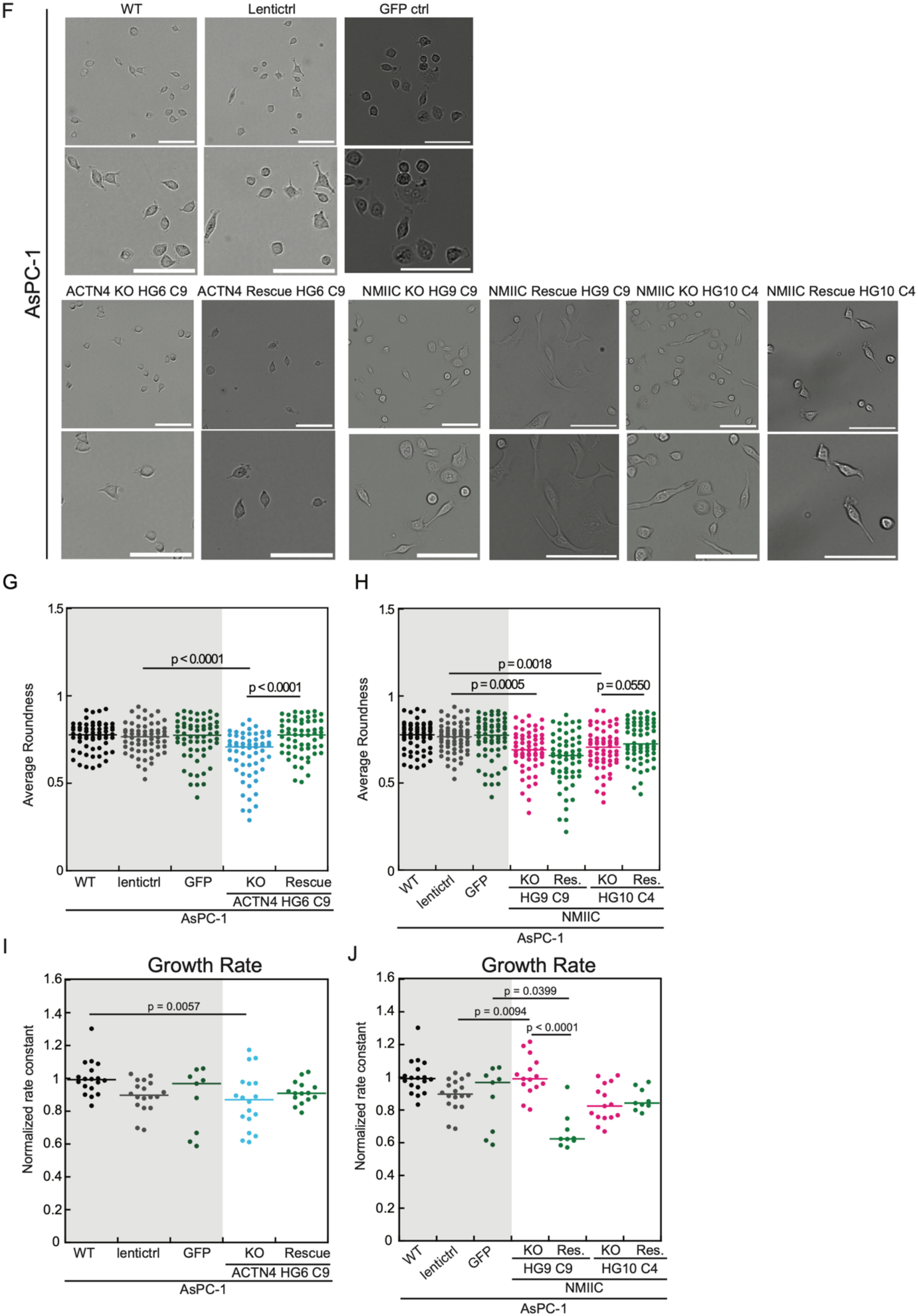
Morphology and growth rates of ACTN4 and NMIIC strains in Panc10.05 and AsPC-1 cells. **(A)** Representative images of the ACTN4 and NMIIC strains in Panc10.05 cells. **(B, C)** Quantification of average roundness in Panc10.05 cells. Each dot represents one cell. **(D, E)** Quantification of normalized growth rate in Panc10.05 cells. **(F)** Representative images of the ACTN4 and NMIIC strains in AsPC-1 cells. **(G-H)** Quantification of average roundness in AsPC-1 cells. Each dot represents one cell. **(I, J)** Quantification of normalized rate constants in AsPC-1 cells. Three rounds of growth rates were obtained in triplicate and normalized to respective WT. Each dot represents one well. The gray area represents the same experimental controls. P-values were calculated using the Kruskal–Wallis test followed by a Mann–Whitney–Wilcoxon test. Scale bar, 100 µm.

**Figure S5.**
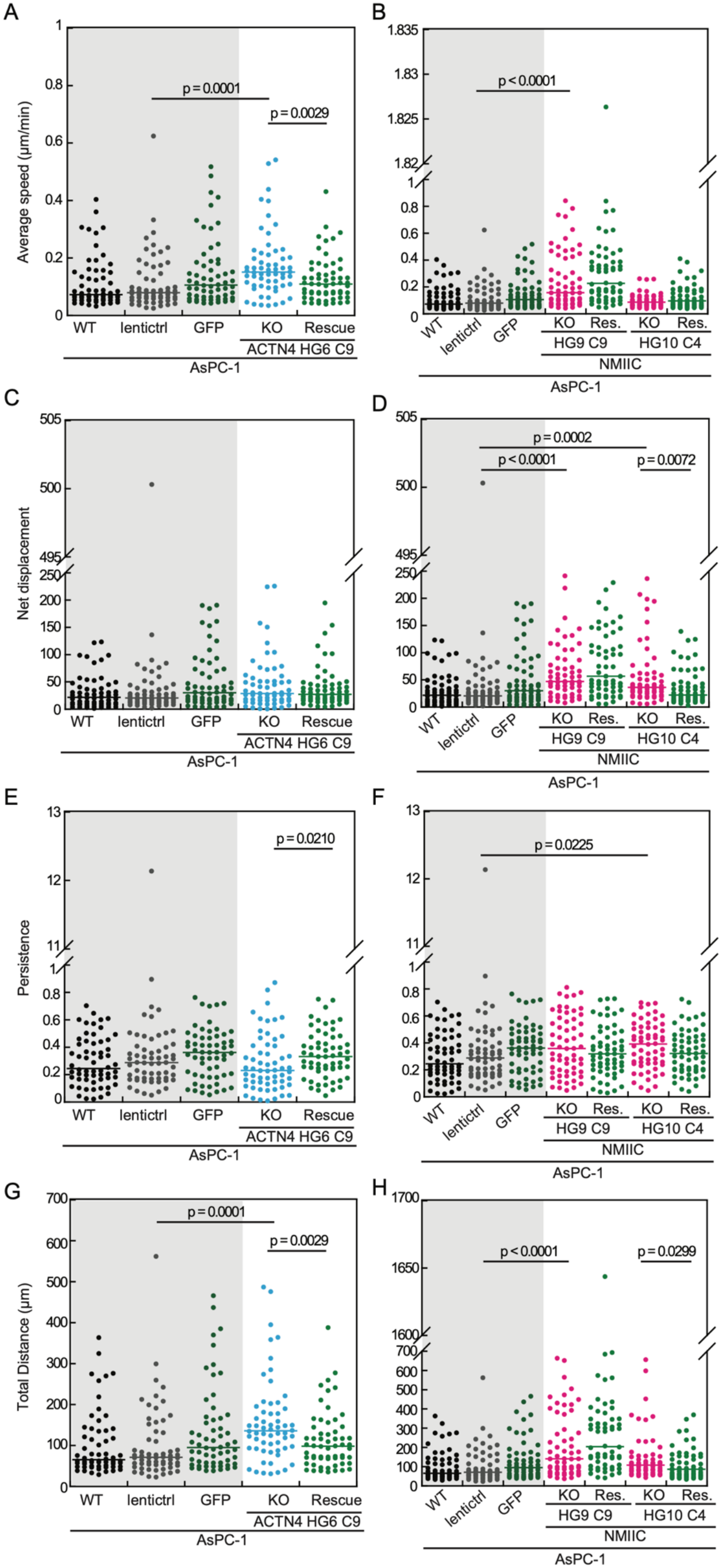
Random Cell migration alterations in ACTN4 and NMIIC strains in AsPC-1 cells. Manual quantification of **(A, B)** average speed, **(C, D)** net displacement, **(E, F)** persistence, and **(G, H)** total distance in AsPC-1 cells. Each dot represents one cell. The gray area represents the same experimental controls. P-values were calculated using the Kruskal–Wallis test followed by a Mann–Whitney–Wilcoxon test.

**Figure S6.**
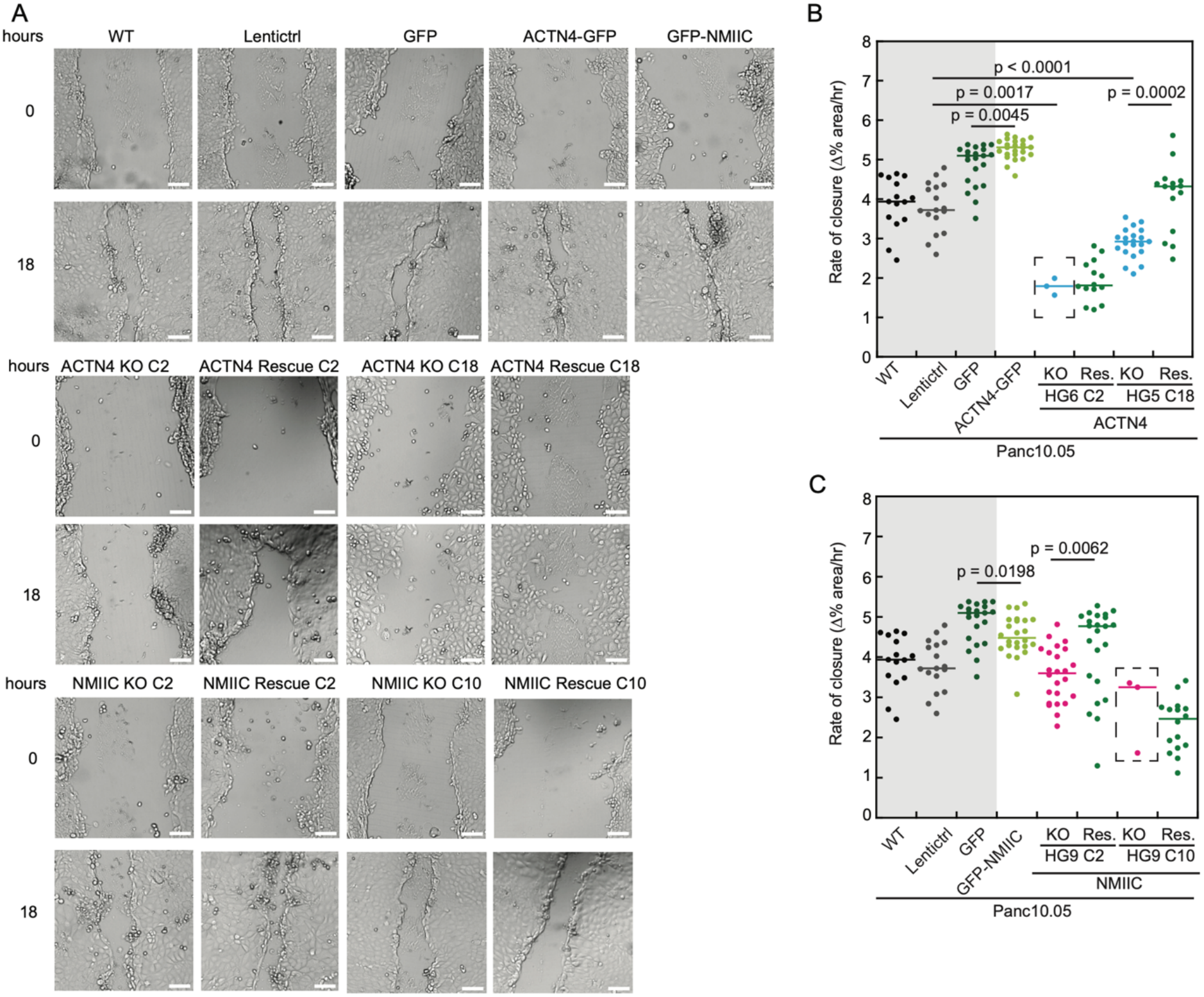
Collective cell migration in ACTN4 and NMIIC strains in Panc10.05 cells. **(A)** Representative images ACTN4 and NMIIC mutants in Panc10.05 cells**. (B, C)** Quantification of rate of closure in ACTN4 and NMIIC strains in the Panc10.05 background. Each dot represents one well. Dotted boxes depict the 3 wells that were quantifiable as the monolayers in these mutants frequently detached and were unquantifiable. The gray area represents the same experimental controls. P-values were calculated using the Kruskal–Wallis test followed by a Mann–Whitney–Wilcoxon test. Scale bar, 100 µm.

**Figure S7.**
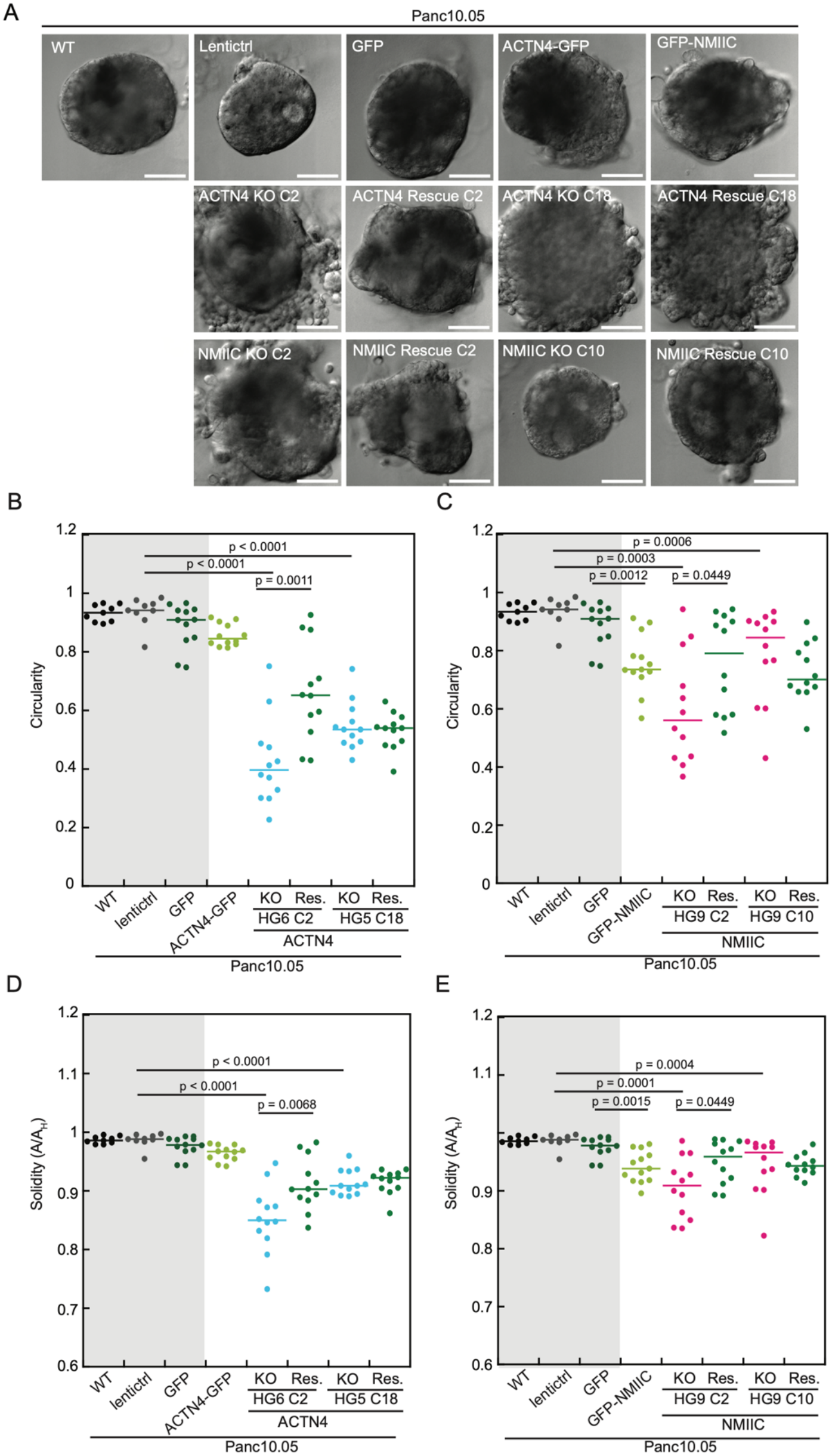
Morphological changes in ACTN4 and NMIIC strains in 3D Panc10.05 spheroids. **(A)** Representative images of ACTN4 and NMIIC mutants in Panc10.05 spheroids. ACTN4 and NMIIC mutants alter spheroid morphology as compared to controls. ImageJ was used to quantify the spheroids morphology. For each spheroid, the perimeter was initially traced using a freehand selection tool and subsequently refined using spline interpolation. The corresponding convex hulls were computed using the Convex Hull function. **(B, C)** Circularity (4*pi*A/P^2^) was computed using the spheroids actual area (A) and perimeter (P). **(D, E)** Solidity was computed as the ratio of the spheroid area and its convex hull area. Each dot represents one spheroid. Scale bar, 100 µm. The gray area represents the same experimental controls.

**Figure S8.**
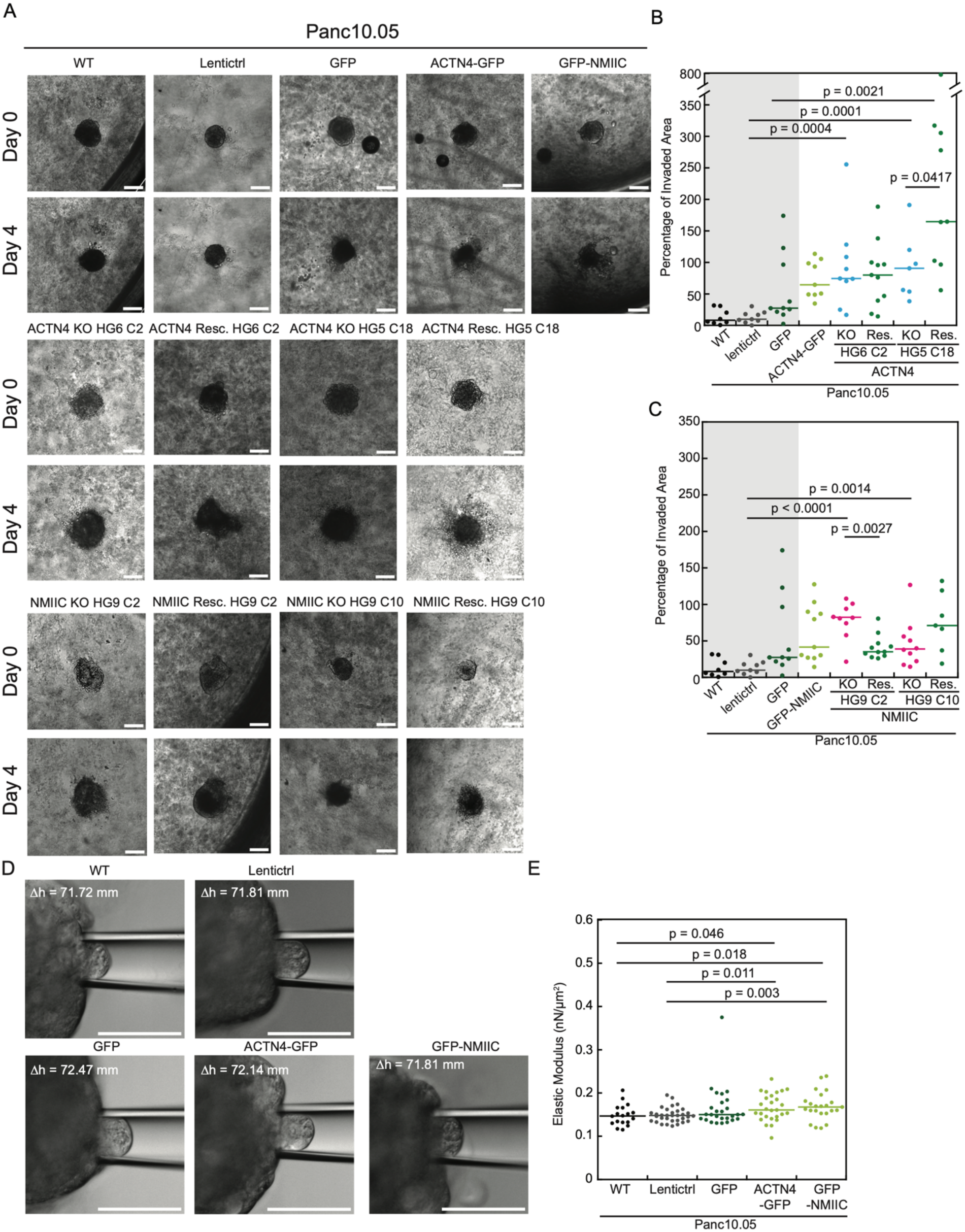
Collagen invasion and elastic modulus using ACTN4 and NMIIC strains in Panc10.05 spheroids. **(A)** Representative images of the collagen invasion assay using ACTN4 and NMIIC mutants in Panc10.05 cells. Scale bar, 200 µm. **(B, C)** Quantification of the collagen invasion assay in ACTN4 and NMIIC strains in Panc10.05 cells. Each dot represents one spheroid. The gray area represents the same experimental controls. **(D)** Representative images of MPA to measure elastic modulus in ACTN4 and NMIIC overexpression cells in Panc10.05. ACTN4 and NMIIC knockout and respective rescues were unable to be measured by MPA due to spheroid morphology. Scale bar, 100 µm. **(E)** Quantification of ACTN4 and NMIIC overexpression in Panc10.05 spheroids. Each spheroid was pulled on 3 times. P-values were calculated using the Kruskal–Wallis test followed by a Mann–Whitney–Wilcoxon test.

**Figure S9.**
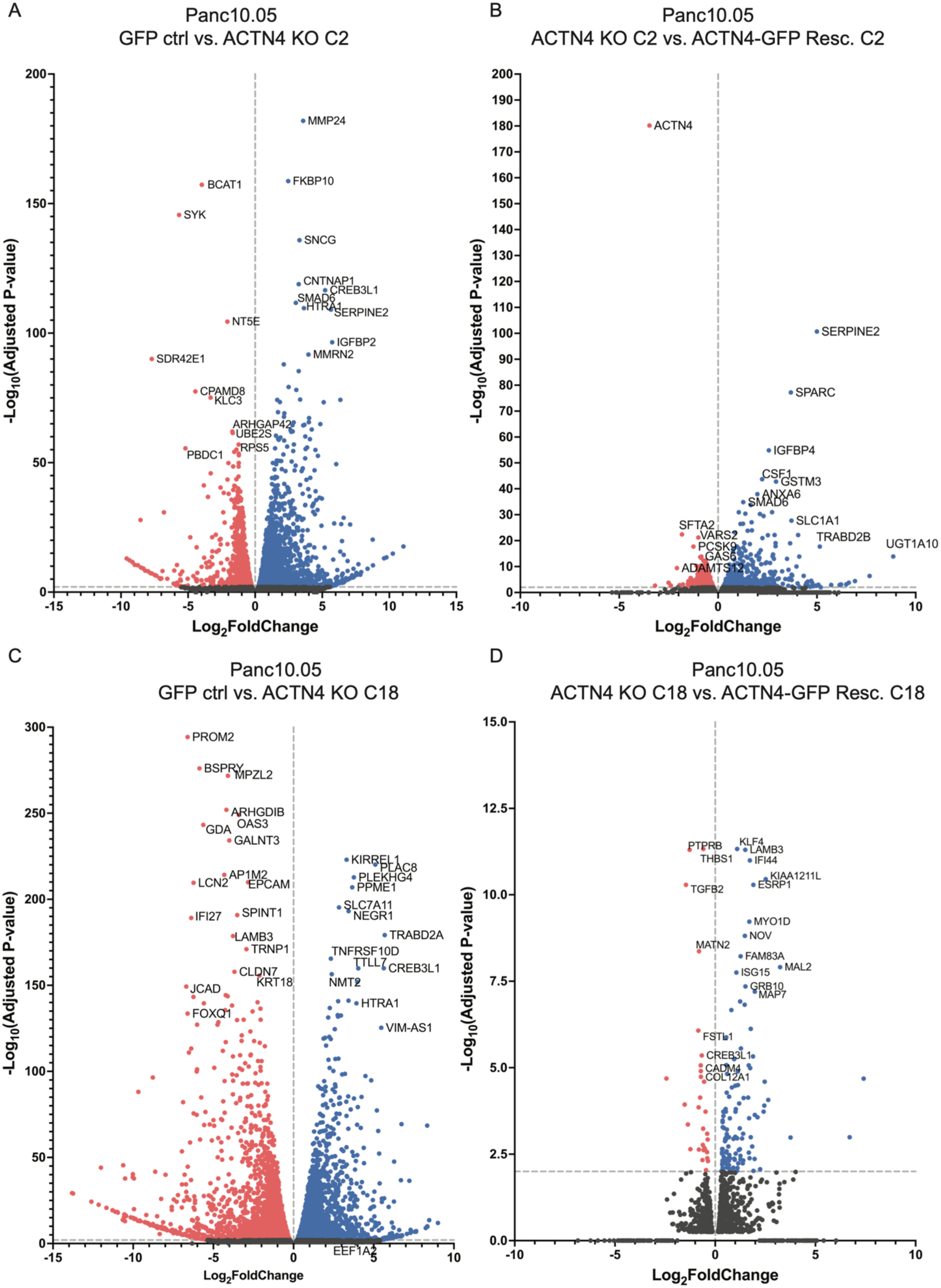
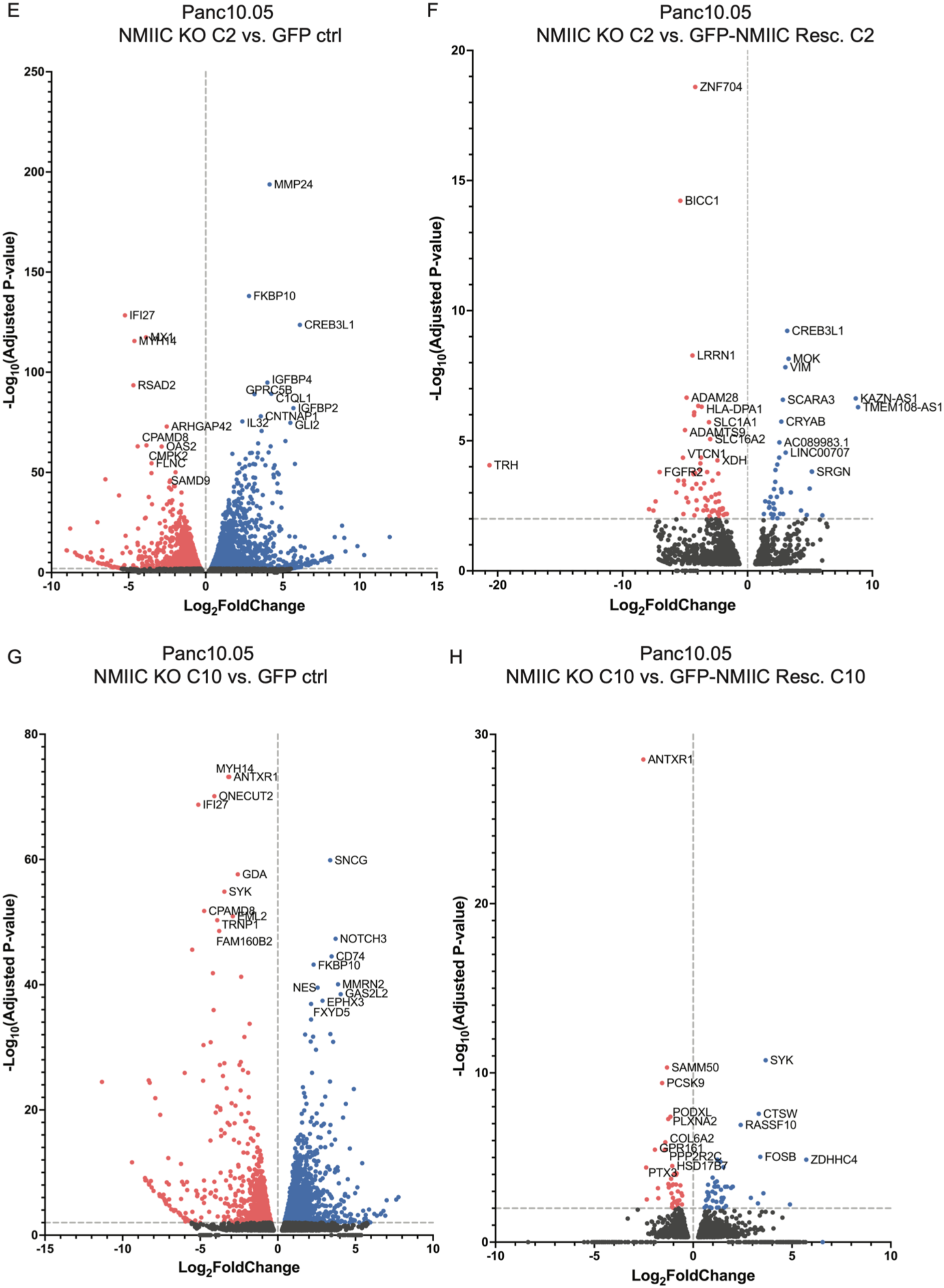
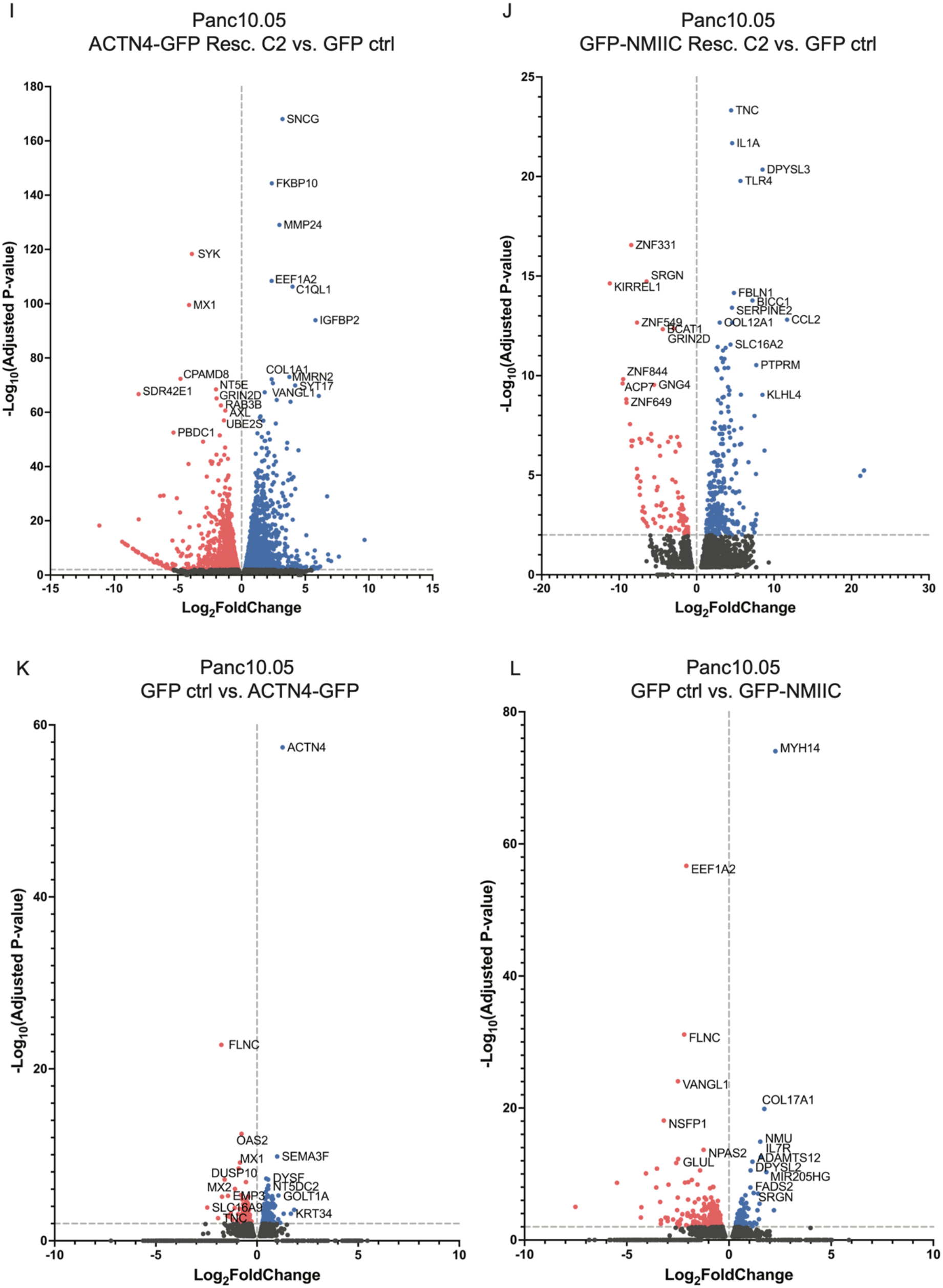
Volcano plots representing the downregulated genes and upregulated genes in the ACTN4 and NMIIC strains in Panc10.05 cells. Volcano plots comparing ACTN4 KO clone 2 with **(A)** GFP control and **(B)** ACTN4 Rescue Clone 2. Volcano plots comparing ACTN4 KO clone 18 with **(C)** GFP control and **(D)** ACTN4 Rescue Clone 18. Volcano plots comparing NMIIC KO clone 2 with **(E)** GFP control and **(F)** NMIIC Rescue Clone 2. Volcano plots comparing NMIIC KO clone 10 with **(G)** GFP control and **(H)** NMIIC Rescue Clone 10. Volcano plot comparing **(I)** ACTN4 Rescue clone 2 with GFP control. Volcano plot comparing **(J)** NMIIC Rescue clone 2 with GFP control. Volcano plots comparing **(K)** ACTN4-GFP and **(L)** GFP-NMIIC with GFP control. Pink represents downregulated genes (left), and blue represents upregulated genes (right). The top hits are labeled with the gene name.

**Figure S10.**
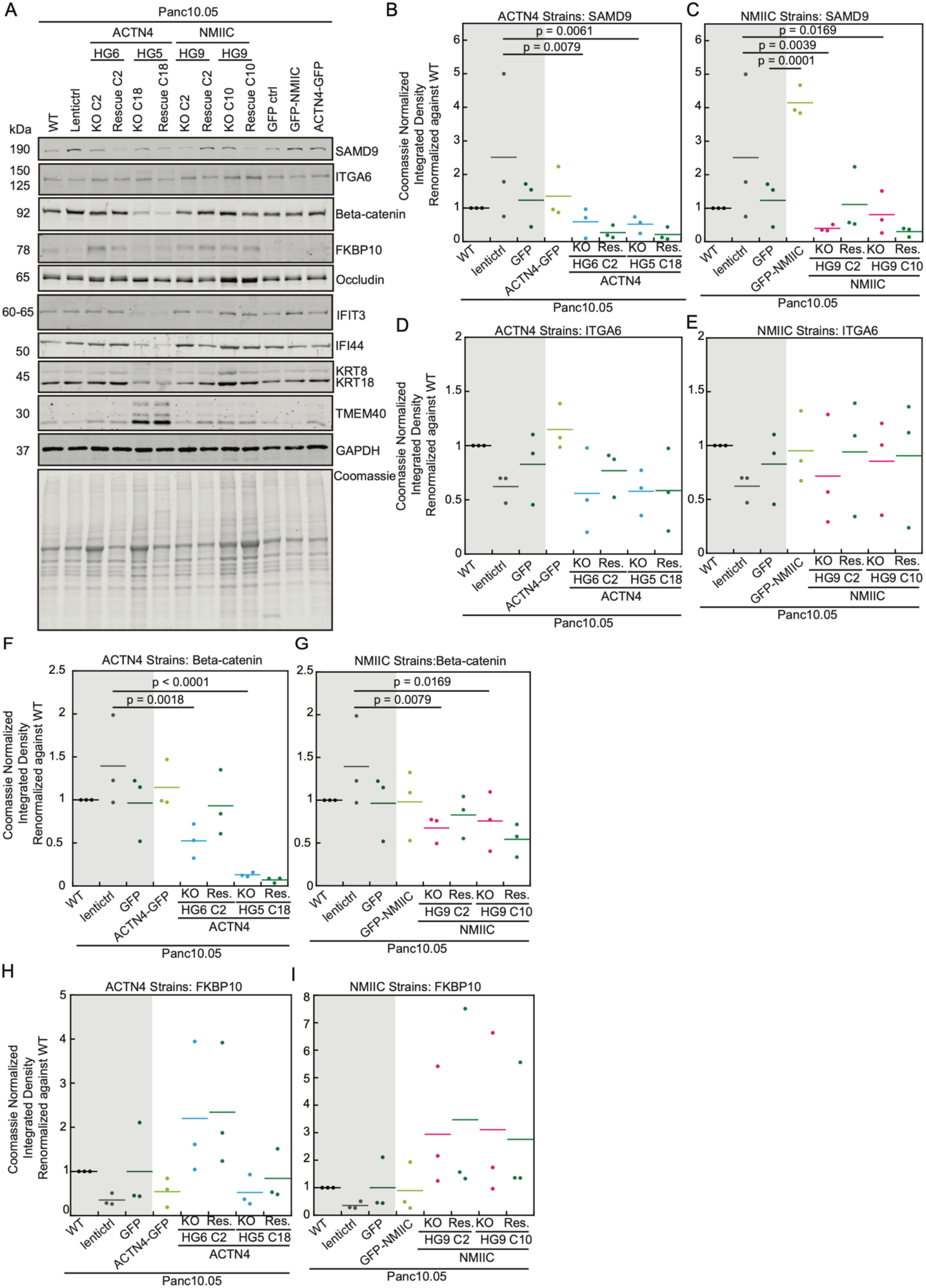
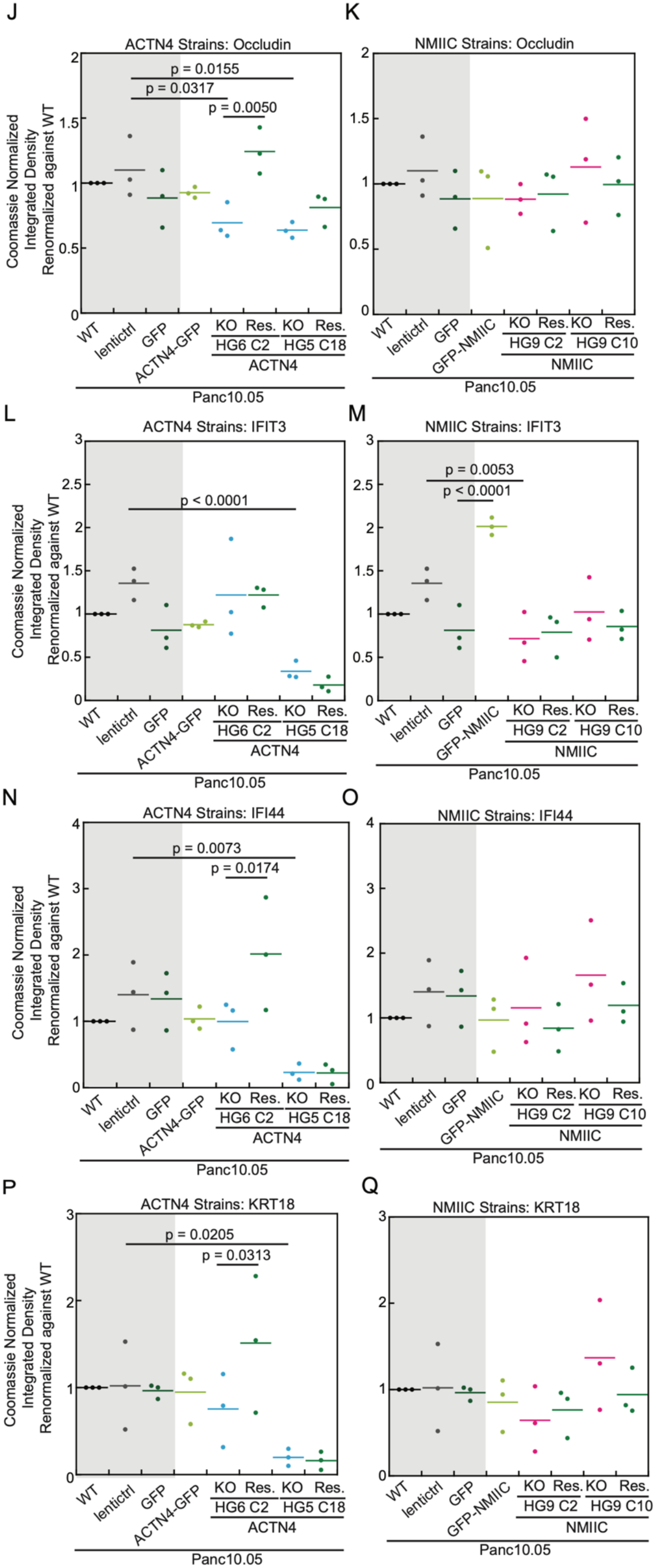
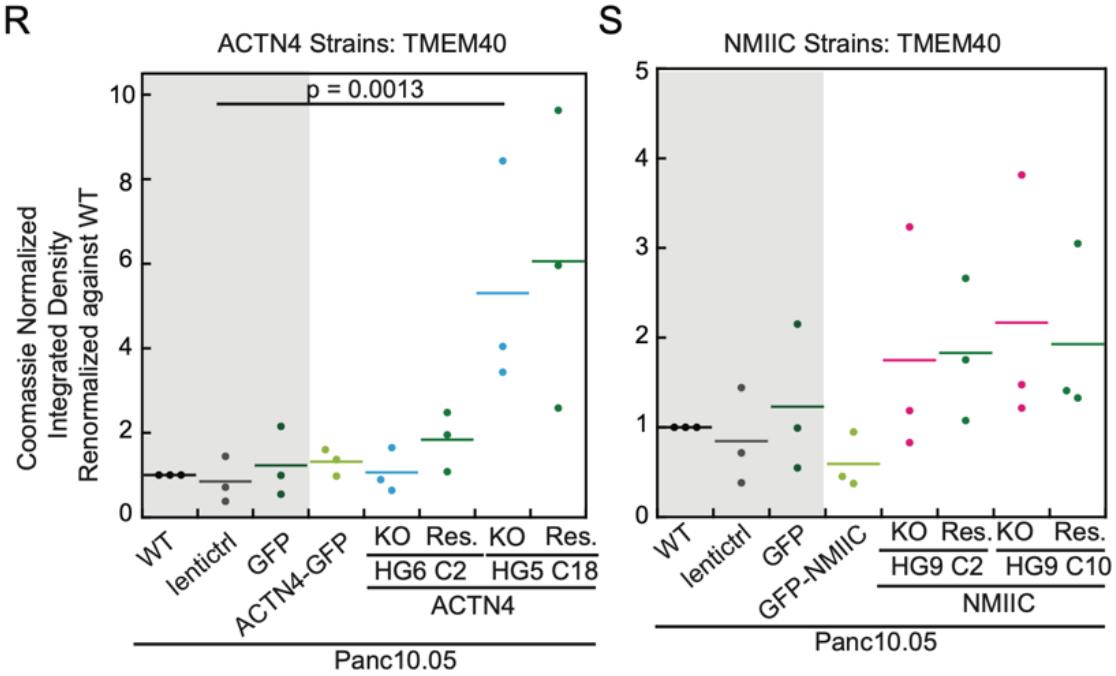
Western blot validation of RNA-seq identified candidate proteins in Panc10.05 cells. **(A)** Representative western blot images of ACTN4 and NMIIC strains in Panc10.05 probing for SAMD9, ITGA6, beta-catenin, FKBP10, Occludin, IFIT3, IFI44, KRT18, TMEM40, GAPDH and Coomassie as a loading control. **(B-S)** Quantification of candidate proteins from the RNA-seq hits. The gray area represents the same experimental controls. For western blots, n=3; statistical analysis used was ANOVA Fishers LSD.

**Figure S11.**
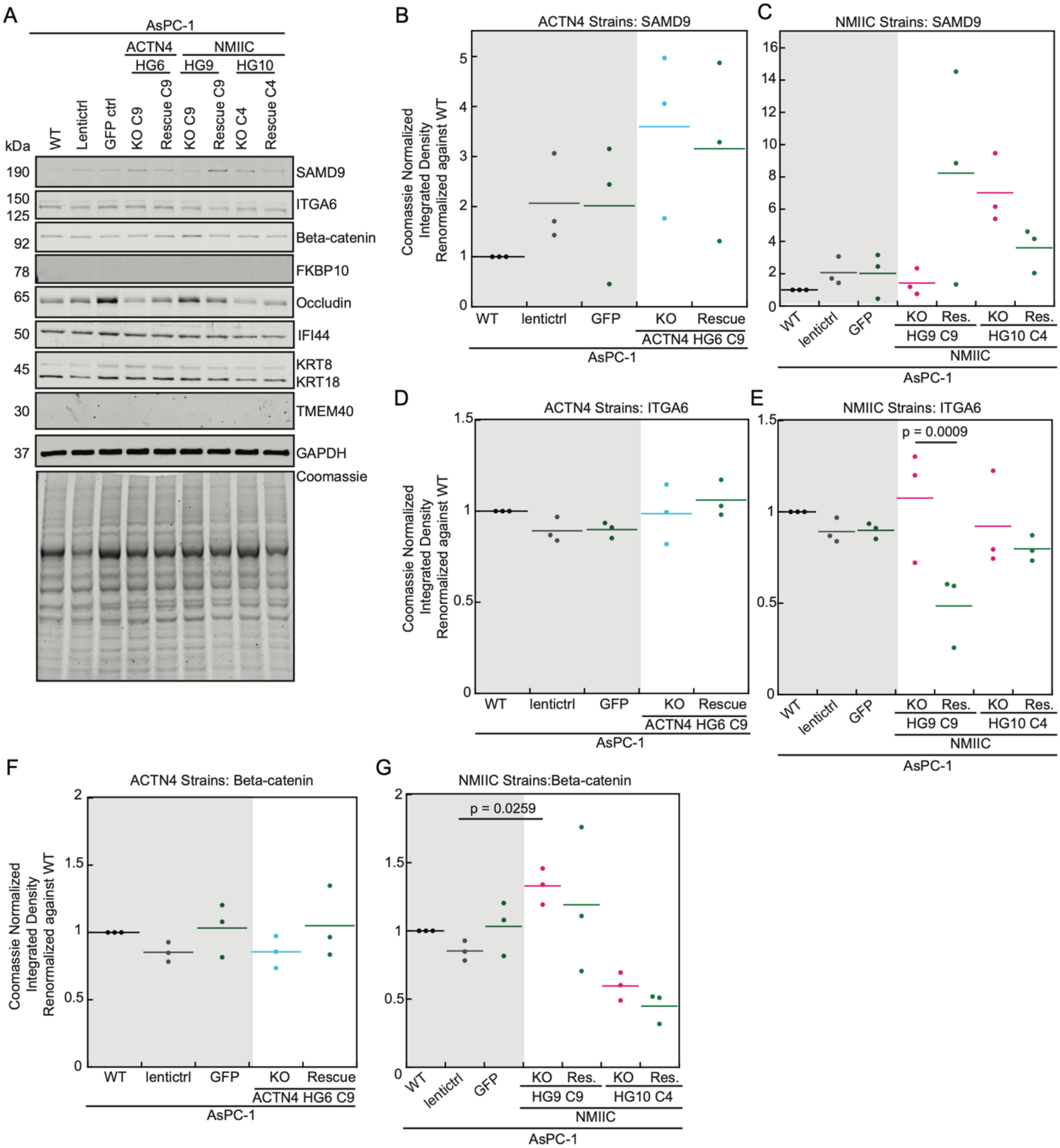
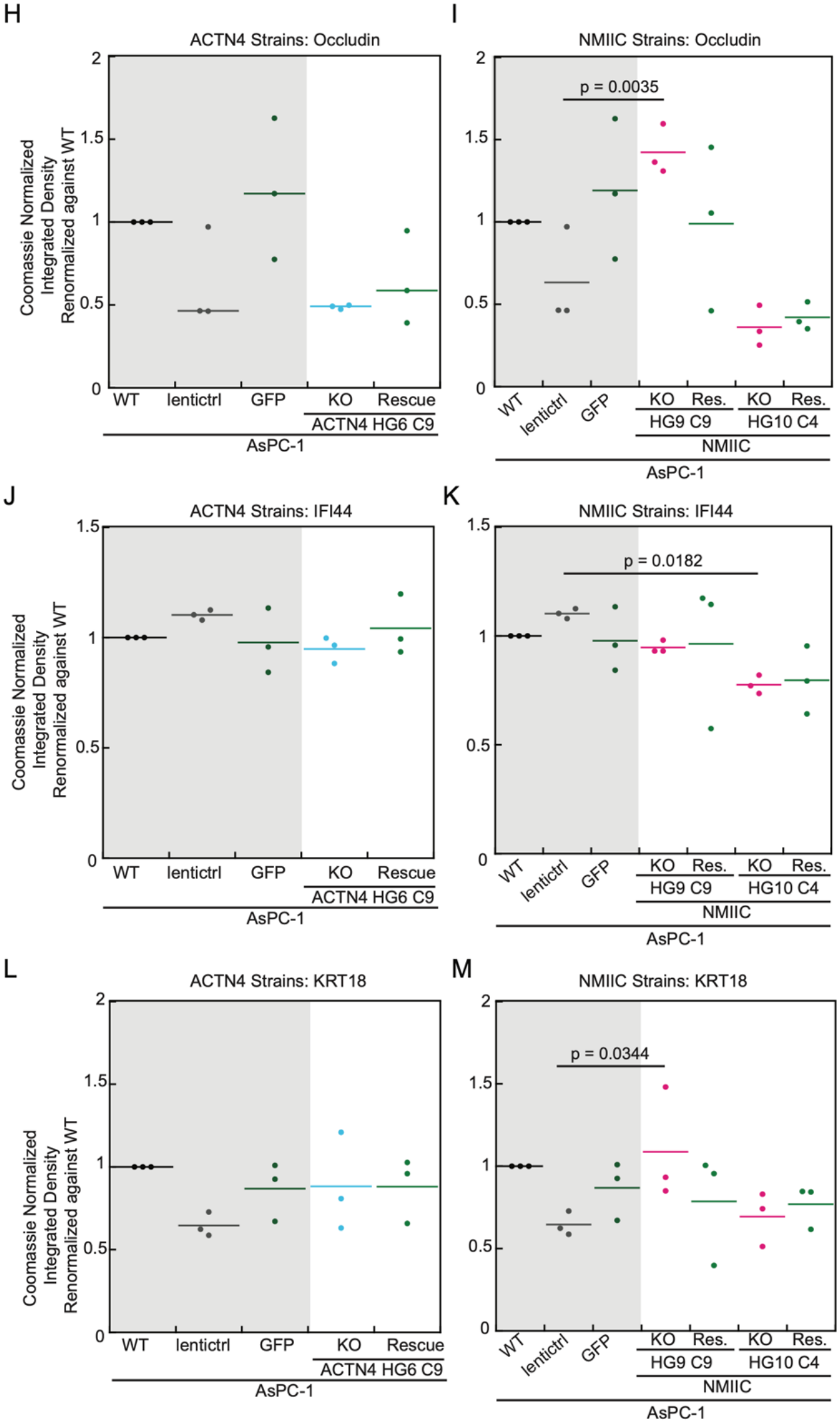
AsPC-1 western blot validation of RNA-seq hits identified in HPDE and Panc10.05 cells. **(A)** Representative western blot images of ACTN4 and NMIIC strains in AsPC-1 cells probing for SAMD9, ITGA6, beta-catenin, FKBP10, Occludin, IFI44, KRT18, TMEM40, GAPDH and Coomassie as a loading control. **(B-M)** Quantification of RNA-seq candidate proteins from HPDE and Panc10.05 cells in AsPC-1 cells. The gray area represents the same experimental controls. For western blots, n=3; statistical analysis used was ANOVA Fishers LSD.

**Supplemental Table S1.**
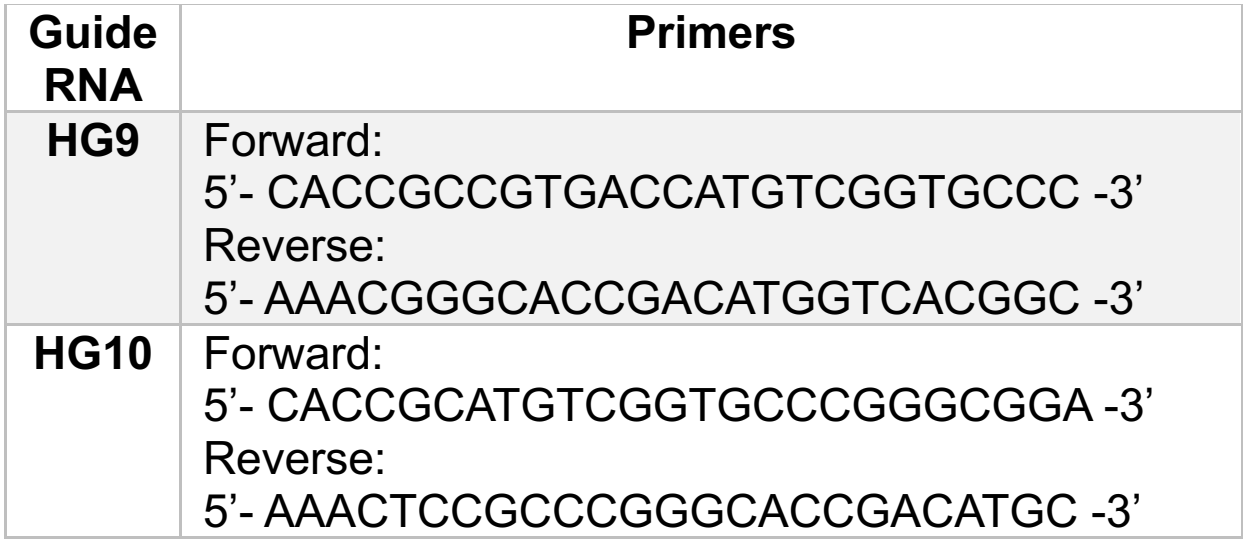
gRNA sequences designed and cloned into the lentiCRISPRv2 plasmid for NMIIC knockout.

**Supplemental Table S2.**
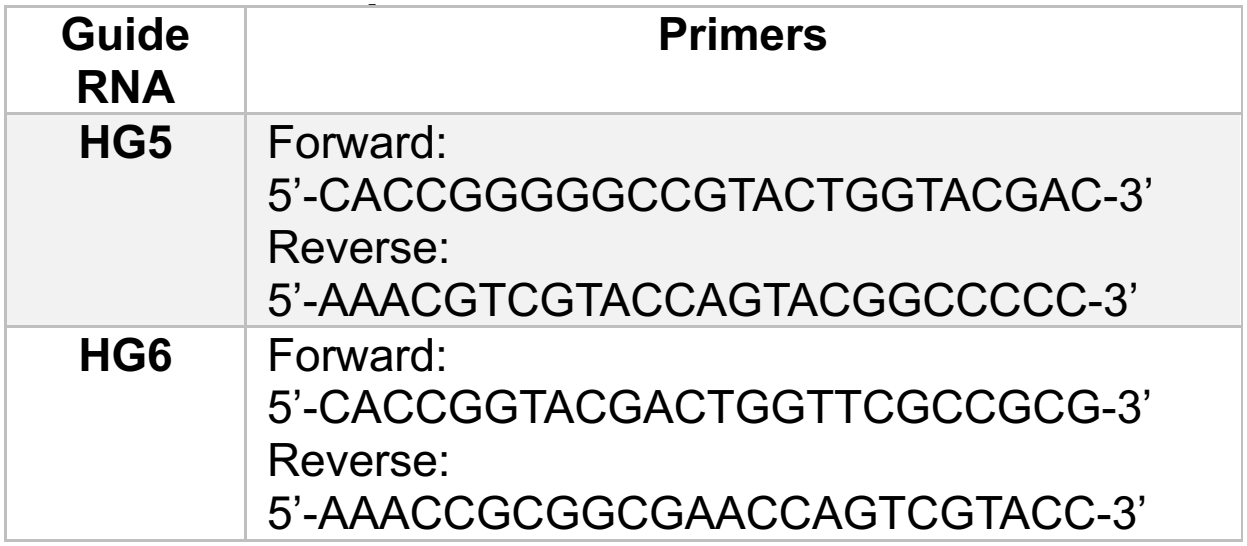
gRNA sequences designed and cloned into the lentiCRISPRv2 plasmid for ACTN4 knockout.

**Supplemental Table S3.**
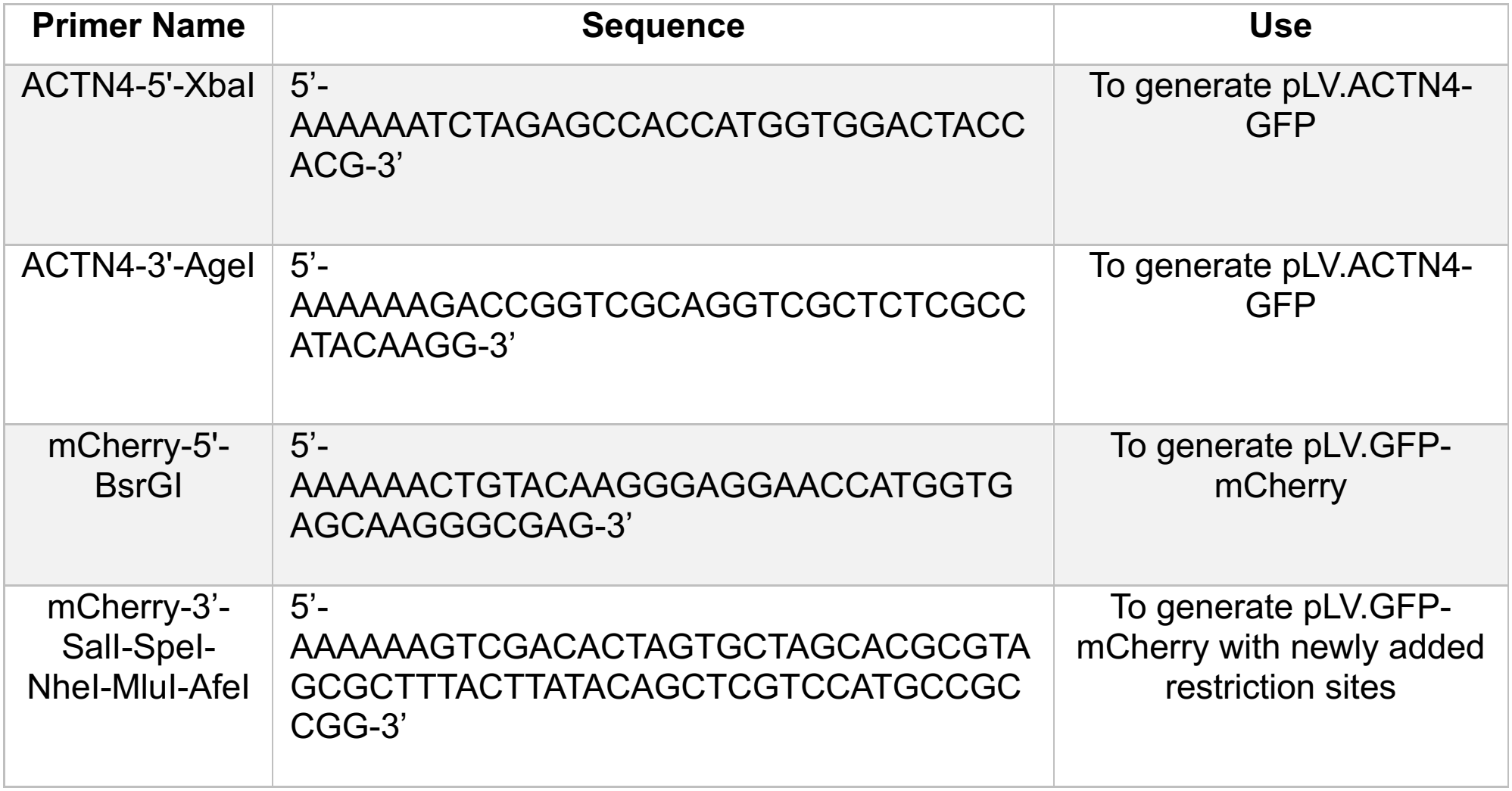
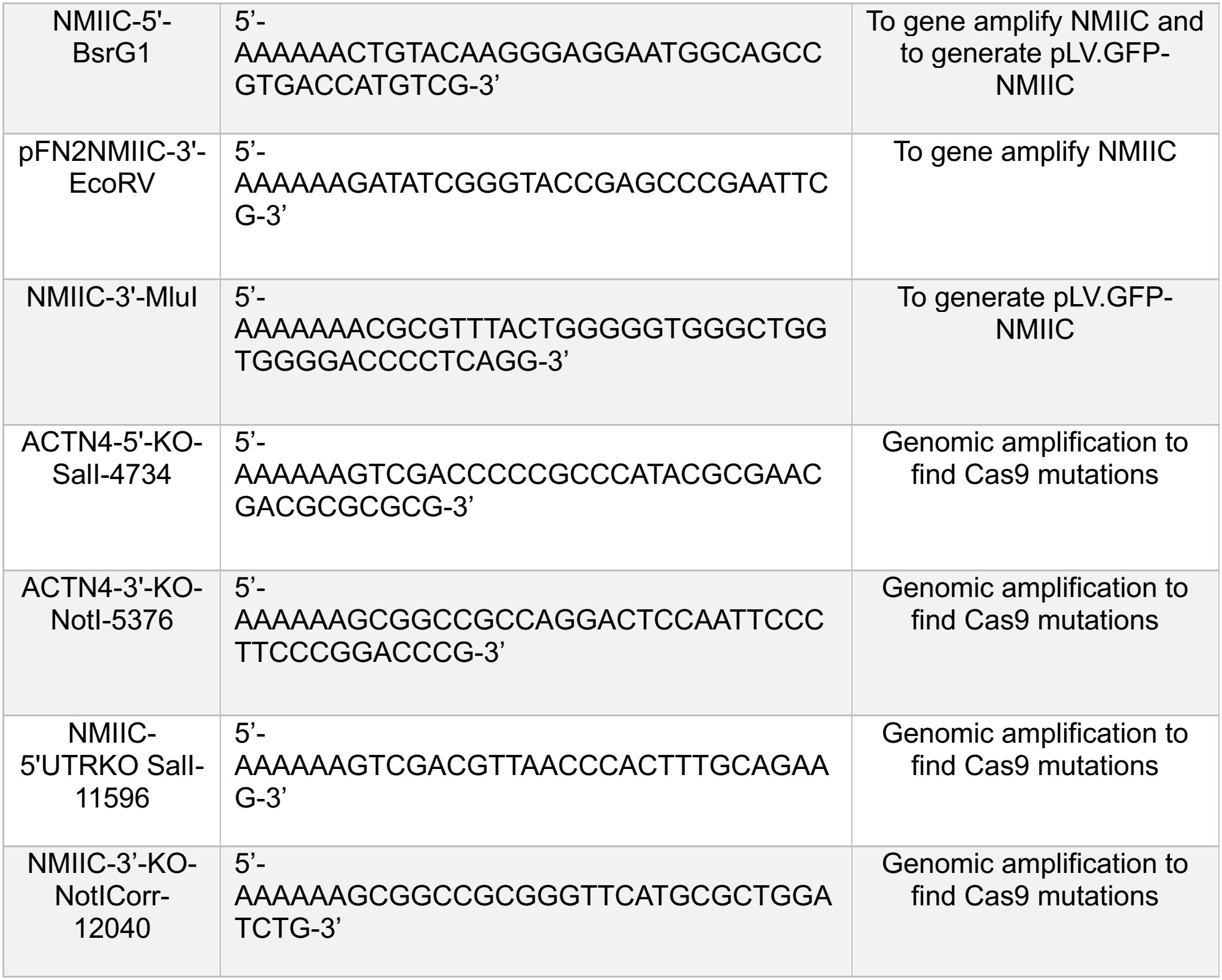
List of primers.

**Supplemental Table S4.**
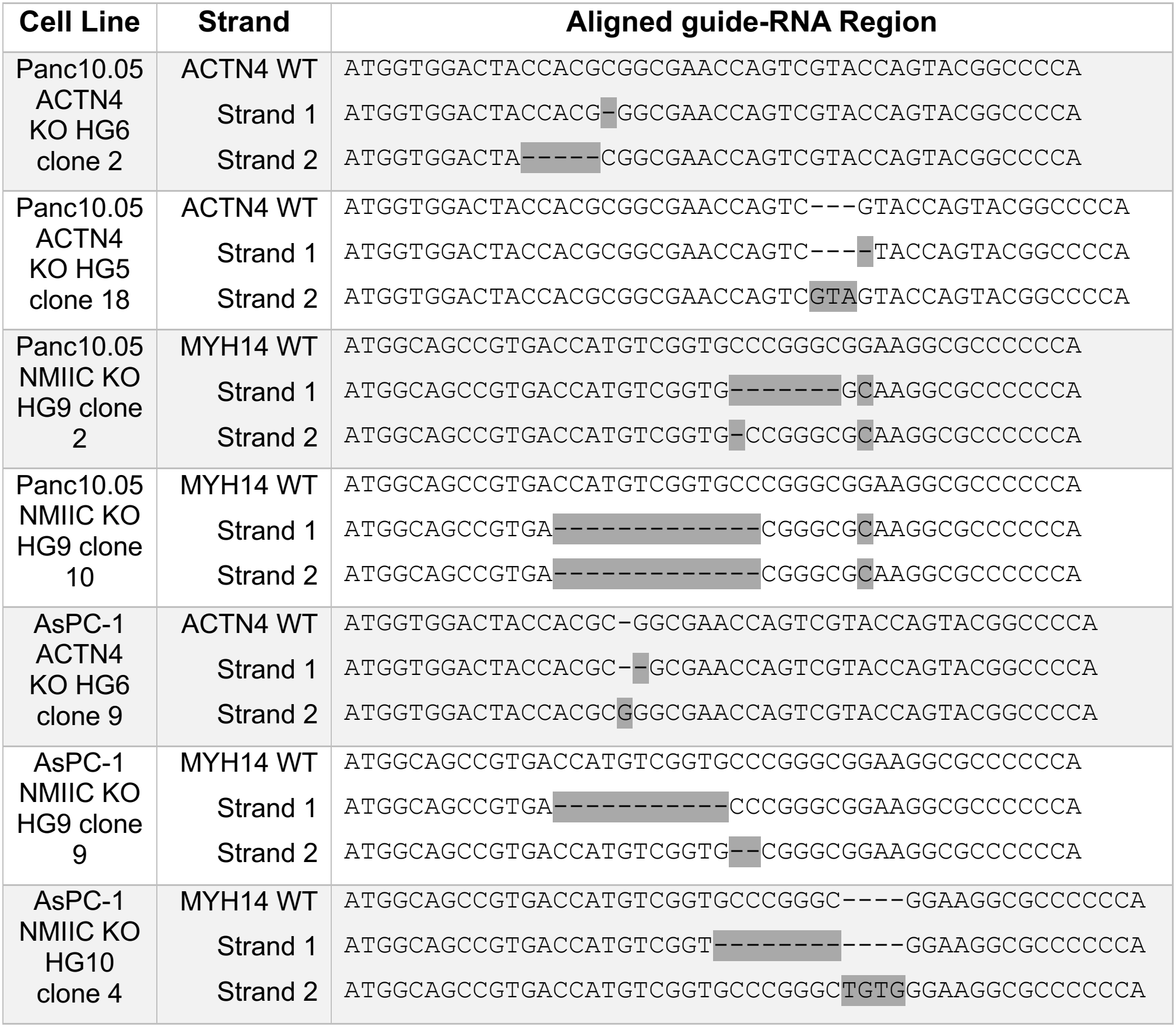
Sequencing results of the guide-RNA target region within the genomic DNA of generated cell lines to confirm mutations from the CRISPR/Cas9 system. Gray region identifies the mutation in each strand; all strands are listed 5’ to 3’.

**Supplemental Table S5.** List of antibodies.

| **Antibody** | **Company** | **Product Number** | **Dilution** |
|---|---|---|---|
| Myosin IIA | Cell signaling | 3403 | 1:1000 in 5% milk |
| Myosin IIB | Cell signaling | 8824 | 1:1000 in 5% milk |
| Myosin IIC | Cell signaling | 8189 | 1:1000 in 5% milk |
| GAPDH | Cell signaling | 5174 | 1:5000 in 5% milk |
| Alpha-actinin 4 | Cell signaling | 15145 | 1:1000 in 5% milk |
| Filamin A | Cell signaling | 44873 | 1:1000 in 5% milk |
| Filamin B | Cell signaling | 12979 | 1:1000 in 5% milk |
| Vimentin | Cell signaling | 5741 | 1:1000 in 5% milk |
| ZO-1 | Sigma Aldrich | AB2272 | 1:1000 in 5% BSA |
| E-cadherin | Cell signaling | 3195 | 1:1000 in 5% milk |
| Occludin | Cell signaling | 91131 | 1:1000 in 5% milk |
| KRT8/18 | Cell signaling | 4546 | 1:1000 in 5% BSA |
| Slug | Cell signaling | 9585 | 1:1000 in 5% BSA |
| Notch3 | Cell signaling | 5276 | 1:1000 in 5% milk |
| SAMD9 | Cell signaling | 49256 | 1:1000 in 5% milk |
| ITGA6 | Cell signaling | 3750 | 1:1000 in 5% BSA |
| IFI44 | Proteintech | 68575-1-Ig | 1:1000 in 5% milk |
| MYPT1 | Cell signaling | 8574 | 1:1000 in 5% BSA |
| Fibulin 2 | Invitrogen | PA5-21640 | 1:1000 in 5% BSA |
| Beta-catenin | Cell signaling | 8480 | 1:1000 in 5% BSA |
| FKBP10 | Cell signaling | 57551 | 1:1000 in 5% BSA |
| Cytokeratin 8 | Abcam | ab53280 | 1:1000 in 5% BSA |
| Pan-keratin | Cell signaling | 4545 | 1:1000 in 5% BSA |
| TMEM40 | Proteintech | 28066-1-AP | 1:1000 in 5% milk |
| IFIT3 | Proteintech | 67208-1-Ig | 1:1000 in 5% milk |

**Supplemental Table S6.** Mass Spectrometry.

| **Gene Symbol** | **Gene ID** | **Score Sequest HT** | **Reactome Pathways** |
|---|---|---|---|
| **KRT1** | B2RA01; hsa:3848; P04264; P85925; P86104; Q14720; Q6GSJ0; Q9H298 | 153.97 | Formation of the cornified envelope; Differentiation of Keratinocytes in Interfollicular Epidermis in Mammalian Skin; Neutrophil degranulation; FXIIa activates plasma kallikrein-kinin system; Regulation of FXIIa and plasma kallikrein activity |
| **KRT9** | hsa:3857; O00109; P35527; Q0IJ47; Q14665 | 113.83 | Formation of the cornified envelope |
| **KRT2** | hsa:3849; P35908; Q4VAQ2 | 61.62 | Formation of the cornified envelope |
| **KRT10** | A0A1B0GVI3 | 89.3 |  |
| **HRNR** | hsa:388697; Q5DT20; Q5U1F4; Q86YZ3 | 68.81 | Neutrophil degranulation |
| **KRT6C** | A1L4L5; hsa:286887; P48666; P48668; Q2TAZ9; Q7RTN9 | 34.69 | Formation of the cornified envelope |
| **KRT16** | A8K488; hsa:3868; P08779; P30654; Q16402; Q9UBG8 | 28.87 | Formation of the cornified envelope |
| **KRT5** | hsa:3852; P13647; Q6PI71; Q6UBJ0; Q8TA91 | 26.07 | Formation of the cornified envelope; Developmental Lineage of Mammary Gland Luminal Epithelial Cells; Differentiation of Keratinocytes in Interfollicular Epidermis in Mammalian Skin; Developmental Lineage of Mammary Stem Cells; Developmental Lineage of Mammary Gland Myoepithelial Cells; Type I hemidesmosome assembly |
| **KRT6B** | hsa:3854; P04259; P48669 | 37.23 | Formation of the cornified envelope |
| **KRT14** | hsa:3861; P02533; Q14715; Q53XY3; Q9BUE3; Q9UBN2; Q9UBN3; Q9UCY4 | 30.89 | Formation of the cornified envelope; Differentiation of Keratinocytes in Interfollicular Epidermis in Mammalian Skin; Developmental Lineage of Mammary Gland Myoepithelial Cells; Type I hemidesmosome assembly |
| **KRT4** | B4DRS2; F8VS64; hsa:3851; P19013; Q6GTR8; Q96LA7; Q9BTL1 | 19.63 | Formation of the cornified envelope |
| **FLG** | hsa:2312; P20930; Q01720; Q5T583; Q9UC71 | 3.79 | Formation of the cornified envelope; Differentiation of Keratinocytes in Interfollicular Epidermis in Mammalian Skin |
| **KRT13** | hsa:3860; P13646; Q53G54; Q6AZK5; Q8N240 | 9.17 | Formation of the cornified envelope |
| **ALB** | E7ESS9; hsa:213; O95574; P02768; P04277; Q13140; Q645G4; Q68DN5; Q6UXK4; Q86YG0; Q8IUK7; Q9P157; Q9P1I7; Q9UHS3; Q9UJZ0 | 16.69 | Scavenging of heme from plasma; Cytoprotection by HMOX1; Platelet degranulation ; Regulation of Insulin-like Growth Factor (IGF) transport and uptake by Insulin-like Growth Factor Binding Proteins (IGFBPs); Post-translational protein phosphorylation; Aspirin ADME; Ciprofloxacin ADME; Recycling of bile acids and salts; Prednisone ADME; Heme degradation; HDL remodeling; Heme biosynthesis |
| **KRT17** | A5Z1M9; A5Z1N0; A5Z1N1; A5Z1N2; A6NDV6; A6NKQ2; hsa:3872; Q04695; Q6IP98; Q8N1P6 | 8.2 | Formation of the cornified envelope; Developmental Lineage of Pancreatic Ductal Cells |
| **S100A9** | D3DV36; hsa:6280; P06702; Q6FGA1; Q9NYM0; Q9UCJ1 | 4.75 | Neutrophil degranulation; Scavenging by Class B Receptors; ER-Phagosome pathway; MyD88:MAL(TIRAP) cascade initiated on plasma membrane; MyD88 deficiency (TLR2/4); IRAK4 deficiency (TLR2/4); Regulation of TLR by endogenous ligand; Metal sequestration by antimicrobial proteins; RHO GTPases Activate NADPH Oxidases |
| **DSP** | B2RTT2; D7RX09; hsa:1832; O75993; P15924; Q14189; Q9UHN4 | 2.29 | Formation of the cornified envelope; Neutrophil degranulation; RND3 GTPase cycle; RND1 GTPase cycle; Apoptotic cleavage of cell adhesion proteins |
| **S100A7** | hsa:6278; P31151; Q5SY67; Q6FGE3; Q9H1E2 | 3.47 | Neutrophil degranulation; Metal sequestration by antimicrobial proteins |
| **DSG1** | B7Z845; hsa:1828; Q02413 | 1.9 | Formation of the cornified envelope; Neutrophil degranulation; RND3 GTPase cycle; Apoptotic cleavage of cell adhesion proteins; RND2 GTPase cycle |
| **TXN** | B1ALW1; hsa:7295; O60744; P10599; Q53X69; Q96KI3; Q9UDG5 | 2.27 | Oxidative Stress Induced Senescence; TP53 Regulates Metabolic Genes; Detoxification of Reactive Oxygen Species; Interconversion of nucleotide di- and triphosphates; NFE2L2 regulating anti-oxidant/detoxification enzymes; The NLRP3 inflammasome; Purinergic signaling in leishmaniasis infection; Regulation of FOXO transcriptional activity by acetylation; Protein repair |
| **DCD** | A5JHP2; A5JHP3; hsa:117159; P58461; P81605; Q53YJ2 | 3.97 | Antimicrobial peptides |
| **CIRSR** | A6NFI6; A8K8M4; hsa:9541; O95367; Q12804; Q4G1B9; Q6PJI4; Q86X95; Q8IWI2 | 4.46 |  |
| **JUP** | hsa:3728; P14923; Q15093; Q15151; Q7L3S5; Q86W21; Q9BWC4; Q9HCX9 | 0 | Formation of the cornified envelope; Degradation of CDH1; Activation of STAT3 by cadherin engagement; SRC activates STAT3 in a quantitative manner, through Cadherin-11 (CDH11), RAC1 and gp130 (IL6ST); RHOC GTPase cycle; RHOA GTPase cycle; CDC42 GTPase cycle; RHOQ GTPase cycle; RHOB GTPase cycle; RHOJ GTPase cycle; Regulation of CDH1 posttranslational processing and trafficking to plasma membrane; Neutrophil degranulation; VEGFR2 mediated vascular permeability; Adherens junctions interactions; Regulation of CDH11 function; Regulation of CDH19 Expression and Function; Regulation of CDH1 Function; CDH11 homotypic and heterotypic interactions; RHOH GTPase cycle |
| **HBB** | A4GX73; B2ZUE0; hsa:3043; P02023; P68871; Q13852; Q14481; Q14510; Q45KT0; Q549N7; Q6FI08; Q6R7N2; Q8IZI1; Q9BX96; Q9UCD6; Q9UCP8; Q9UCP9 | 0 | Scavenging of heme from plasma; Cytoprotection by HMOX1; Neutrophil degranulation; Late endosomal microautophagy; Chaperone Mediated Autophagy; Heme signaling; Factors involved in megakaryocyte development and platelet production; Heme assimilation; Erythrocytes take up carbon dioxide and release oxygen; Erythrocytes take up oxygen and release carbon dioxide |
| **APOD** | C9JF17 | 2.39 |  |

**Supplemental Table S7. HPDE Overexpression Hits from RNASeq analysis.**

**Supplemental Table S8. Panc KO hits when compared to rescues and no clonal variation KO’s from RNASeq analysis.**

**Supplemental Table S9. Panc Overexpression Hits from RNASeq analysis.**

**Supplemental Table S10.**
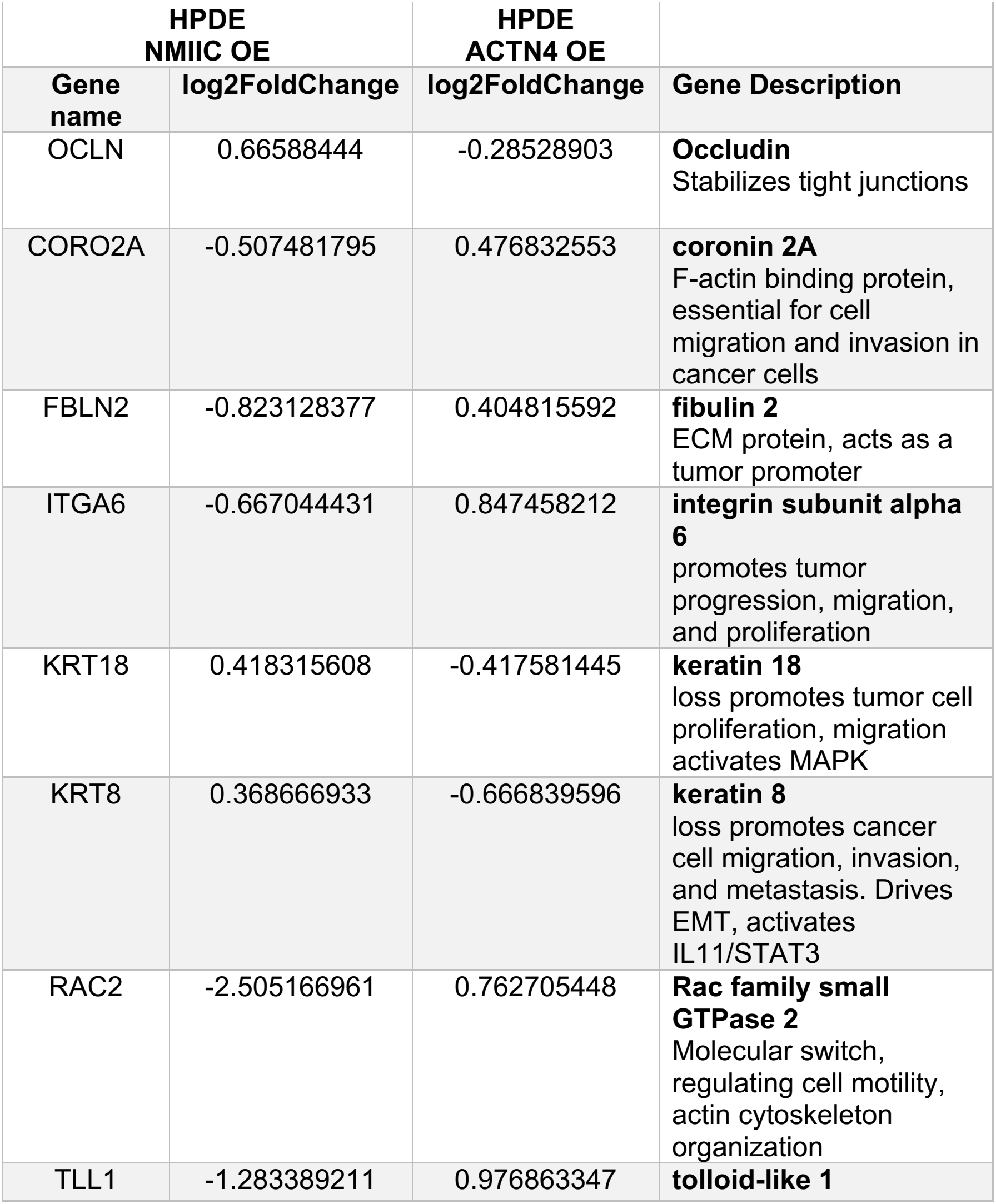
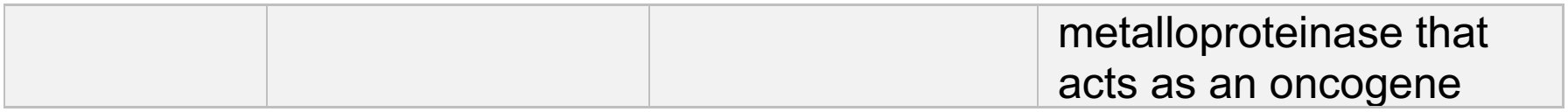
In HPDE cells, genes from RNASeq analysis that show opposite expression pattern when comparing NMIIC OE to ACTN4 OE.

| **HPDE<br>NMIIC OE** |  | **HPDE<br>ACTN4 OE** |  |
| **Gene name** | **log2FoldChange** | **log2FoldChange** | **Gene Description** |
|---|---|---|---|
| OCLN | 0.66588444 | -0.28528903 | **Occludin**<br>Stabilizes tight junctions |
| CORO2A | -0.507481795 | 0.476832553 | **coronin 2A**<br>F-actin binding protein, essential for cell migration and invasion in cancer cells |
| FBLN2 | -0.823128377 | 0.404815592 | **fibulin 2**<br>ECM protein, acts as a tumor promoter |
| ITGA6 | -0.667044431 | 0.847458212 | **integrin subunit alpha 6**<br>promotes tumor progression, migration, and proliferation |
| KRT18 | 0.418315608 | -0.417581445 | **keratin 18**<br>loss promotes tumor cell proliferation, migration activates MAPK |
| KRT8 | 0.368666933 | -0.666839596 | **keratin 8**<br>loss promotes cancer cell migration, invasion, and metastasis. Drives EMT, activates IL11/STAT3 |
| RAC2 | -2.505166961 | 0.762705448 | **Rac family small GTPase 2**<br>Molecular switch, regulating cell motility, actin cytoskeleton organization |
| TLL1 | -1.283389211 | 0.976863347 | **tolloid-like 1**<br>metalloproteinase that acts as an oncogene |

**Supplemental Table S11.** In Panc10.05 cells, genes that show opposite expression patterns when comparing NMIIC OE to ACTN4 OE from RNASeq analysis.

| **Panc10.05<br>NMIIC OE** |  | **Panc10.05<br>ACTN4 OE** |  |
| **Gene name** | **log2FoldChange** | **log2FoldChange** | **Gene description** |
|---|---|---|---|
| **SAMD9** | 0.38451825 | -0.5479981 | sterile alpha motif domain containing 9: in some cancers acts as a tumor promotor, while others as a potential inhibitor |
| **CDC42EP1** | -0.3851833 | 0.31801763 | CDC42 effector protein 1: mediates actin cytoskeleton reorganization at the plasma membrane, binds Rho GTPase |
| **FKBP10** | -0.598251 | 0.57372669 | FK506 binding protein 10: acts as an oncogene, promoting tumor progression, proliferation, migration, invasion |
| **TMEM40** | -0.7114203 | 0.47591071 | transmembrane protein 40: modulates p53, involved in proliferation, migration, and invasion while inhibiting apoptosis |

**Supplemental Table S12.** In Panc10.05 cells, genes that show opposite expression patterns from the RNASeq analysis when comparing NMIIC KO to ACTN4 KO.

| **Panc10.05<br>NMIIC KO** |  | **Panc10.05<br>ACTN4 KO** |  |
| **Gene name** | **log2FoldChange** | **log2FoldChange** | **Gene Description** |
|---|---|---|---|
| **IFI44** | -1.1341275 | 1.437538763 | interferon induced protein 44: anti-tumor by restricting cancer cell proliferation |
| **IFIT3** | -0.9021604 | 0.902030706 | interferon induced protein with tetratricopeptide repeats 3: oncogene, promotes EMT |
| **HERC5** | -0.8713153 | 0.554254087 | HECT and RLD domain containing E3 ubiquitin protein ligase 5: tumor suppressor |

## References

1. Cancer Facts & Figures 2021 | American Cancer Society. (2021).

2. @NCICancerStats, Cancer of the Pancreas - Cancer Stat Facts. (2021).

3. P. Kothari, C. Johnson, C. Sandone, P. A. Iglesias, D. N. Robinson, How the mechanobiome drives cell behavior, viewed through the lens of control theory. J. Cell Sci. 132, (2021).

4. E. S. Schiffhauer et al., Mechanoaccumulative Elements of the Mammalian Actin Cytoskeleton. Curr. Biol. 26, 1473–1479 (2016).

5. T. Svitkina, The Actin Cytoskeleton and Actin-Based Motility. Cold Spring Harb. Perspect. Biol. 10, (2018).

6. M. Kovács, F. Wang, A. Hu, Y. Zhang, J. Sellers, Functional divergence of human cytoplasmic myosin II: kinetic characterization of the non-muscle IIA isoform. J. Biol. Chem. 278, (2003).

7. F. Wang et al., Kinetic mechanism of non-muscle myosin IIB: functional adaptations for tension generation and maintenance. J. Biol. Chem. 278, (2003).

8. K. Kim, M. Kovács, S. Kawamoto, J. Sellers, R. Adelstein, Disease-associated mutations and alternative splicing alter the enzymatic and motile activity of nonmuscle myosins II-B and II-C. J. Biol. Chem 280, (2005).

9. M. Shutova, T. Svitkina, Common and Specific Functions of Nonmuscle Myosin II Paralogs in Cells. Biochemistry (Mosc) 83, (2018).

10. D. Halder, D. Mallick, A. Chatterjee, S. Jana, Nonmuscle Myosin II in cancer cell migration and mechanotransduction. Int. J. Biochem Cell Biol. 139, (2021).

11. E. Parajón, A. Surcel, D. N. Robinson, The mechanobiome: a goldmine for cancer therapeutics. Am. J. Physiol. Cell Physiol., (2021).

12. A. Surcel et al., Targeting Mechanoresponsive Proteins in Pancreatic Cancer: 4-Hydroxyacetophenone Blocks Dissemination and Invasion by Activating MYH14. Cancer Res. 79, 4665–4678 (2019).

13. K. Newell-Litwa, R. Horwitz, M. Lamers, Non-muscle myosin II in disease: mechanisms and therapeutic opportunities. Dis. Model Mech. 8, (2015).

14. M. Vicente-Manzanares, X. Ma, R. Adelstein, A. Horwitz, Non-muscle myosin II takes centre stage in cell adhesion and migration. Nat. Rev. Mol. Cell Biol. 10, (2009).

15. J. Franke, R. Montague, D. Kiehart, Nonmuscle myosin II is required for cell proliferation, cell sheet adhesion and wing hair morphology during wing morphogenesis. Dev. Biol. 345, (2010).

16. D. Halder et al., Nonmuscle myosin IIA and IIB differentially modulate migration and alter gene expression in primary mouse tumorigenic cells. Mol. Biol. Cell 30, 1463–1476 (2019).

17. J. Ouderkirk, M. Krendel, Non-muscle myosins in tumor progression, cancer cell invasion, and metastasis. Cytoskeleton (Hoboken) 71, (2014).

18. J. Shin et al., Contractile forces sustain and polarize hematopoiesis from stem and progenitor cells. Cell Stem Cell 14, (2014).

19. J. Kim et al., Mechanical tension drives cell membrane fusion. Dev. Cell 32, (2015).

20. J. Allard, A. Mogilner, Traveling waves in actin dynamics and cell motility. Curr. Opin. Cell Biol. 25, (2013).

21. A. Surcel et al., Pharmacological activation of myosin II paralogs to correct cell mechanics defects. Proc. Natl. Acad. Sci. USA 112, (2015).

22. A. Gregori et al., Altered Mechanobiology of PDAC Cells with Acquired Chemoresistance to Gemcitabine and Paclitaxel. Cancers (Basel) 16, (2024).

23. S. Angstadt, Q. Zhu, E. M. Jaffee, D. N. Robinson, R. A. Anders, Pancreatic Ductal Adenocarcinoma Cortical Mechanics and Clinical Implications. Front Oncol 12, 809179 (2022).

24. M. Hadden et al., Mechanically stressed cancer microenvironment: Role in pancreatic cancer progression. Biochim Biophys Acta Rev Cancer 1874, 188418 (2020).

25. A. V. Nguyen et al., Stiffness of pancreatic cancer cells is associated with increased invasive potential. Integr Biol (Camb) 8, 1232–1245 (2016).

26. A. Stylianou, C. Voutouri, F. Mpekris, T. Stylianopoulos, Pancreatic Cancer Presents Distinct Nanomechanical Properties During Progression. Ann Biomed Eng 51, 1602–1615 (2023).

27. Y. Ohno, G. Hu, D. Robak, W. S. Zheng, S. Ebrahim, Tear secretion via a paracellular pathway in lacrimal gland is regulated by myosin-mediated modulation of tight junction permeability. bioRxiv, 2024.2011.2006.622354 (2024).

28. W. Du et al., Myosin II mediates Shh signals to shape dental epithelia via control of cell adhesion and movement. PLoS Genet 20, e1011326 (2024).

29. M. A. Quintanilla, J. A. Hammer, J. R. Beach, Non-muscle myosin 2 at a glance. J Cell Sci 136, (2023).

30. E. S. Schiffhauer et al., Myosin IIB assembly state determines its mechanosensitive dynamics. Journal of Cell Biology 218, 895–908 (2019).

31. H. Ahmadzadeh et al., Modeling the two-way feedback between contractility and matrix realignment reveals a nonlinear mode of cancer cell invasion. Proc Natl Acad Sci U S A 114, E1617–E1626 (2017).

32. W. Y. Wang, C. D. Davidson, D. Lin, B. M. Baker, Actomyosin contractility-dependent matrix stretch and recoil induces rapid cell migration. Nat Commun 10, 1186 (2019).

33. S. Y. Wong et al., Constitutive activation of myosin-dependent contractility sensitizes glioma tumor-initiating cells to mechanical inputs and reduces tissue invasion. Cancer Res 75, 1113–1122 (2015).

34. L. Beunk et al., Actomyosin contractility requirements and reciprocal cell-tissue mechanics for cancer cell invasion through collagen-based channels. Eur Phys J E Soft Matter 45, 48 (2022).

35. Y. Tagay et al., Dynein-Powered Cell Locomotion Guides Metastasis of Breast Cancer. Adv Sci (Weinh) 10, e2302229 (2023).

36. D. Krueger et al., Epithelial tension controls intestinal cell extrusion. Science 389, eadr8753 (2025).

37. M. Guo et al., Vimentin intermediate filaments as structural and mechanical coordinators of mesenchymal cells. Nat Cell Biol 27, 1210–1218 (2025).

38. X. Liu, K. M. Chu, alpha-Actinin-4 promotes metastasis in gastric cancer. Lab Invest 97, 1084–1094 (2017).

39. D. G. Thomas, D. N. Robinson, The fifth sense: Mechanosensory regulation of alpha-actinin-4 and its relevance for cancer metastasis. Semin Cell Dev Biol 71, 68–74 (2017).

40. X. X. Chai et al., Recent progress of mechanosensitive mechanism on breast cancer. Prog Biophys Mol Biol 185, 1–16 (2023).

41. V. Raunekar et al., Glucose deprivation induces AMPK-dependent alpha-actinin-4 expression to sustain energy efficient non-proteolytic migration. J Cell Sci 139, (2026).

42. D. Tentler, E. Lomert, K. Novitskaya, N. A. Barlev, Role of ACTN4 in Tumorigenesis, Metastasis, and EMT. Cells 8, (2019).

43. G. Silvani et al., Capillary constrictions prime cancer cell tumorigenicity through PIEZO1. Nat Commun 16, 8160 (2025).

44. J. H. Lee et al., Microfluidic co-culture of pancreatic tumor spheroids with stellate cells as a novel 3D model for investigation of stroma-mediated cell motility and drug resistance. J Exp Clin Cancer Res 37, 4 (2018).

45. M. Kalender, M. V. Bulbul, B. Kolbasi, I. Keskin, In 2D and 3D Cell Culture Models, Effects of Endothelial Cells on E-cadherin / beta-catenin Expression Levels and Spheroid Sizes in Ishikawa Cells. Asian Pac J Cancer Prev 23, 39–51 (2022).

46. D. S. Bryan et al., 4-Hydroxyacetophenone modulates the actomyosin cytoskeleton to reduce metastasis. Proc. Natl. Acad. Sci. USA, (2020).

47. M. Ouyang et al., Traction force transmission via bioactive matrix hydrogel promotes epithelial collective migration mediated by integrin. Sci Rep 16, (2026).

48. C. Miyamoto et al., Fasudil suppresses fibrosarcoma growth by stimulating secretion of the chemokine CXCL14/BRAK. J Pharmacol Sci 120, 241–249 (2012).

49. F. S. Guerra, R. G. Oliveira, C. A. M. Fraga, C. D. S. Mermelstein, P. D. Fernandes, ROCK inhibition with Fasudil induces beta-catenin nuclear translocation and inhibits cell migration of MDA-MB 231 human breast cancer cells. Sci Rep 7, 13723 (2017).

50. Y. Xia et al., Rho Kinase Inhibitor Fasudil Suppresses the Vasculogenic Mimicry of B16 Mouse Melanoma Cells Both In Vitro and In Vivo. Mol Cancer Ther 14, 1582–1590 (2015).

51. M. H. Lee, J. K. Kundu, J. I. Chae, J. H. Shim, Targeting ROCK/LIMK/cofilin signaling pathway in cancer. Arch Pharm Res 42, 481–491 (2019).

52. C. Vennin et al., Transient tissue priming via ROCK inhibition uncouples pancreatic cancer progression, sensitivity to chemotherapy, and metastasis. Sci Transl Med 9, (2017).

53. I. Aifuwa, et al., Senescent stroma induces nuclear deformations in cancer cells via the inhibition of RhoA/ROCK/myosin II-based cytoskeletal tension. PNAS Nexus 2, pgac270 (2023).

54. P. S. Campbell et al., AhR ligand aminoflavone suppresses alpha6-integrin-Src-Akt signaling to attenuate tamoxifen resistance in breast cancer cells. J Cell Physiol 234, 108–121 (2018).

55. J. S. Sebolt-Leopold et al., Blockade of the MAP kinase pathway suppresses growth of colon tumors in vivo. Nat Med 5, 810–816 (1999).

56. C. Wu et al., Phase I Trial of Trametinib with Neoadjuvant Chemoradiation in Patients with Locally Advanced Rectal Cancer. Clin Cancer Res 26, 3117–3125 (2020).

57. J. P. Concordet, M. Haeussler, CRISPOR: intuitive guide selection for CRISPR/Cas9 genome editing experiments and screens. Nucleic Acids Res 46, W242–W245 (2018).

58. Y. S. Kee, D. N. Robinson, Micropipette aspiration for studying cellular mechanosensory responses and mechanics. Methods Mol Biol 983, 367–382 (2013).

59. R. M. Hochmuth, Micropipette aspiration of living cells. J Biomech 33, 15–22 (2000).

60. E. C. Costa, D. de Melo-Diogo, A. F. Moreira, M. P. Carvalho, I. J. Correia, Spheroids Formation on Non-Adhesive Surfaces by Liquid Overlay Technique: Considerations and Practical Approaches. Biotechnol J 13, (2018).

61. V. Padmanaban et al., Organotypic culture assays for murine and human primary and metastatic-site tumors. Nat Protoc 15, 2413–2442 (2020).

